# Spatial proteomics identifies distinct muscle stem cell niches and altered cellular spatial associations in dermatomyositis and inclusion body myositis

**DOI:** 10.64898/2026.12.26.776792

**Authors:** Bilgesu Safak Tümerdem, Yi-Nan Li, Tim Filla, Anna Brunn, Alexandru Micu, Christina Bergmann, Tobias Ruck, Begum Horuluoglu, Ingrid E. Lundberg, Alexandru-Emil Matei, Rolf Schröder, Jörg Distler, Andrea-Hermina Györfi

**Author notes:** These authors contributed equally (Jörg Distler, Andrea-Hermina Györfi). **Corresponding authors:** Jörg H.W. Distler, MD, Department of Rheumatology and Hiller Research Center, University Hospital Düsseldorf, Heinrich-Heine University, 40225 Düsseldorf, Germany; Andrea-Hermina Györfi, MD, Department of Rheumatology and Hiller Research Center, University Hospital Düsseldorf, Heinrich-Heine University, 40225 Düsseldorf, Germany.

## Abstract

**Objectives:** Skeletal muscle regeneration is impaired in idiopathic inflammatory myopathies, yet the underlying mechanisms remain poorly understood. Given the central role of muscle stem cells (MuSCs) in regeneration, we aimed to characterize their heterogeneity and spatial relationships in dermatomyositis (DM) and inclusion body myositis (IBM).

**Methods:** We performed imaging mass cytometry on muscle biopsies from nine patients with DM, five with IBM and six controls. Marker-based phenotyping, neighborhood and permutation-based spatial analyses were integrated with histopathological assessment.

**Results:** We identified 12,735 MuSCs comprising five phenotypically distinct subpopulations. CD82^hi^;PAX7^low^ and CD56^hi^;CD90^hi^;PAX7^low^ MuSCs were upregulated, whereas GLI1^low^;PAX7^hi^ MuSCs were numerically decreased in DM and IBM compared with controls. CD82^low^;PAX7^low^ and GLI1^hi^;PAX7^hi^ MuSCs were numerically increased in IBM. Each MuSC subpopulation occupied a distinct niche. The niches of CD82^hi^;PAX7^low^, CD82^low^;PAX7^low^, GLI1^hi^;PAX7^hi^, and GLI1^low^;PAX7^hi^ MuSCs were enriched in distinct fibro-adipogenic progenitor (FAP) and myofiber subsets, while the CD56^hi^;CD90^hi^;PAX7^low^ MuSC niche was further enriched in distinct macrophage and T cell subsets. In IBM, MuSC and FAP populations exhibited spatial avoidance, but not in controls. Higher GLI1^hi^;PAX7^hi^ MuSC abundance was associated with fatty degeneration, whereas lower CD82^low^;PAX7^low^ MuSC abundance was associated with perimysial fibrosis. CD56^hi^;CD90^hi^;PAX7^low^ MuSCs were located close to collagen deposits and their abundance correlated positively with collagen I signal.

**Conclusions:** Spatial proteomics resolves MuSC phenotypic heterogeneity and distinct local microenvironments in DM and IBM. These associations link myogenic cell states to fatty degeneration and fibrotic tissue remodeling and identify cellular relationships for functional investigation of impaired muscle regeneration.

**What is already known on this topic:**

- Muscle regeneration depends on heterogeneous muscle stem cell (MuSC) populations and local stromal, vascular and immune cues; their spatial organization in idiopathic inflammatory myopathies is incompletely defined.

**What this study adds:**

- Imaging mass cytometry (IMC) resolved five MuSC phenotypes, with enrichment of CD82^hi^;PAX7^low^ and CD56^hi^;CD90^hi^;PAX7^low^ MuSCs and a numerical reduction of GLI1^low^;PAX7^hi^ MuSCs in DM and IBM.
- Each MuSC subpopulation occupied a distinct niche. The inflammatory regenerative niche of CD56^hi^;CD90^hi^;PAX7^low^ MuSCs was enriched in DM.
- MuSC-fibro-adipogenic progenitor (FAP) spatial attraction was less frequent in DM than in controls, whereas spatial avoidance predominated in IBM, alongside more extensive MuSC-myofiber attraction.
- Exploratory analyses associated distinct MuSC phenotypes with fatty degeneration, perimysial fibrosis, regenerating myofibers and local collagen deposition.

**How this study might affect research, practice or policy:**

- Our findings provide a basis for therapeutic targeting of disease-specific abnormalities in the MuSC microenvironment, to potentially improve muscle regeneration in IIMs.

## Introduction

Idiopathic inflammatory myopathies (IIMs) comprise a heterogeneous group of immune-mediated disorders characterized by varying degrees of skeletal muscle inflammation and weakness, as well as extramuscular involvement. Clinical, serological and histopathological features distinguish dermatomyositis (DM), inclusion body myositis (IBM), antisynthetase syndrome (ASyS), immune-mediated necrotizing myopathy (IMNM) and overlap myositis (OM). Polymyositis (PM) is increasingly considered a diagnosis of exclusion. [1–3] DM typically causes symmetrical proximal muscle weakness, whereas IBM progresses slowly and often asymmetrically, affecting proximal and distal muscles. [4,5]

Muscle histopathology highlights the different tissue contexts of these diseases. DM features perifascicular injury and microangiopathy, often with perivascular or perimysial inflammation. IBM combines endomysial inflammation and invasion of non-necrotic myofibers with degenerative changes, including rimmed vacuoles and mitochondrial abnormalities. [4–6] Single-cell and spatial transcriptomic studies have begun to resolve the accompanying parenchymal, stromal and immune changes, including selective myofiber vulnerability in IBM. [7,8] How individual myogenic cell states are organized within these tissue environments remains incompletely defined.

Muscle stem cells (MuSCs) support skeletal muscle repair through activation, proliferation, differentiation and fusion, while self-renewal maintains the progenitor pool. Their behavior depends on local cellular and extracellular matrix cues. [9,10] In inflammatory myopathies, persistent inflammation, recurrent muscle injury, altered vascular support and fibrofatty remodeling may disrupt this regenerative environment. [11] Resolving MuSC heterogeneity alongside neighboring cells may therefore clarify tissue changes that accompany impaired repair.

Immunomodulatory therapy remains central to the treatment of most IIMs. Recent advances include CD19-directed chimeric antigen receptor (CAR) T-cell therapy and early studies of bispecific T-cell engagers in selected refractory myositis cases. [12–16] However, incomplete recovery of muscle strength remains a separate clinical challenge, particularly in IBM, which generally responds poorly to conventional immunosuppression. [2,5] Understanding the tissue environment of regeneration could complement efforts to control inflammation.

In the present study, we used imaging mass cytometry (IMC) to characterize MuSC subpopulations and their stromal, vascular, immune and myofiber-associated neighborhoods in control muscle and in muscle from patients with DM or IBM, two IIM subsets with distinct spatial patterns of muscle injury and inflammation. We further examined how MuSC subpopulations and the spatial organization of their niches relate to histopathological features of muscle regeneration and fibrofatty remodeling.

## Methods

### Study subjects

Diagnostic skeletal muscle biopsies from 14 patients with IIM (nine DM and five IBM) and six non-IIM controls were included. DM patients fulfilled the 2017 EULAR/ACR classification criteria [17] for IIM and were classified within the DM subgroup, whereas patients with IBM fulfilled the revised 2024 ENMC diagnostic criteria [18] for IBM. Clinical and histopathological characteristics are reported in supplementary tables S1–S4. Written informed consent was obtained, and the study was approved by the ethics committees of the Medical Faculties of University Hospital Erlangen (98_18 B, 30_19B) and University Hospital Düsseldorf (2022-2189).

### IMC staining

All non-conjugated antibodies were first evaluated by immunofluorescence staining in cryosections of human skeletal muscle, using three different dilutions. Only antibodies that demonstrated staining patterns consistent with previous publications were subsequently metal-labeled and further validated in IMC. Metal-labeling was performed with lanthanide (Ln) or indium (In) metals using the Maxpar® X8 Labeling Kit (Standard BioTools, #201300, Boston, MA, USA). Labeled antibodies were stored in Antibody Stabilizer solution (Boca Scientific, #131050, Dedham, MA, USA) supplemented with 0.05% sodium azide at a concentration of 0.5 mg/ml. All metal-labeled antibodies were further titrated in IMC in cryosections of human skeletal muscle to select the corresponding optimal dilutions. Antibodies available as pre-validated metal-conjugates were directly titrated by IMC.

Ten-micrometer-thick sections of Tissue-Tek O.C.T-embedded and snap frozen skeletal muscle biopsies were used for IMC staining. Cryosections were gradually warmed up and washed with DPBS for 5 minutes to remove the Tissue-Tek. Next, the cryosections were fixed with 1% purified PFA (Thermo Scientific, #28908, Waltham, MA, USA) for 5 minutes at 4°C and permeabilized with methanol for 5 minutes at 4°C. The cryosections were then blocked with SuperBlock™ Blocking Buffer (Thermo Scientific, #37580) for 1 hour at room temperature. The antibody cocktail was prepared in a total volume of 100 µl/section of 0.5% BSA in DPBS. The IMC antibody panel is detailed in supplementary table S5. The muscle cryosections were incubated with the antibody cocktail overnight at 4°C. After washing with PBST (DPBS + 0.2% Tween 20), nuclear staining was performed by incubation with iridium (at a concentration of 312.5 nM, Standard BioTools, #201192A) for 15 minutes at room temperature. Lastly, the slides were air-dried and stored at room temperature for subsequent IMC acquisition.

### IMC acquisition

Regions of interest (ROIs) of 2.5 mm^2^ per sample were selected for ablation. Data acquisition was performed on the Hyperion Imaging System (Standard BioTools) from the BIH Flow & Mass Cytometry Core Facility in Berlin. Laser ablation was carried out on the pre-defined ROIs at a frequency of 200 Hz, resulting in a pixel size of 1 µm^2^, using the CyTOF software (Version 7.0.8493, Standard BioTools). All IMC data were stored as .mcd and .txt files.

### IMC data analysis

#### Cell segmentation

After quality control of each .mcd file and exclusion of samples with insufficient staining quality, cell segmentation was performed by merging two different masks for each sample, obtained through two different models. We generated a mask for the segmentation of myofibers and one for the segmentation of individual nuclei, including myofiber nuclei. The Cellpose algorithm Human-in-the-Loop was used to train the models on a subset of samples from each disease and control group [19,20]. For the generation of the myofiber mask, the model was trained on images of the laminin α1 marker. For the generation of the individual nuclei mask, the model was trained on images of Histone and Ir for nuclear segmentation and CD45, CD31, CD34, and CD82 for cytoplasmic segmentation. The masks were then merged for each sample using a custom ImageJ macro code. Myofiber objects were assigned the first object numbers in each merged mask, followed by the single-nucleated cell objects; therefore, each object was either a myofiber or a single-nucleated cell. In total, 105,414 objects were segmented: 85,188 single-nucleated cell objects and 20,226 myofiber objects.

#### Generation and normalization of single-cell data

We next used the steinbock pipeline (Version 0.16.0, https://bodenmillergroup.github.io/steinbock/v0.16.0/) to generate single-cell data, which included mean signal intensity within each cell, spatial coordinates for cellular localization, and cellular neighbors. Poorly segmented non-cellular objects were removed from the dataset using the thresholds of area < 20 or > 200 pixels. The upper limit was applied exclusively to single-nucleated cell objects and not to myofiber objects. The imcRtools R package was used to load the data and construct a SpatialExperiment (spe) R object. Normalization using the 1st and 99th percentile was applied to the whole dataset. For this normalization, raw mean marker intensities were independently scaled for each marker across the complete dataset using the 1st and 99th percentiles as the lower and upper anchors, respectively. Values below the 1st percentile were set to 0, values above the 99th percentile were set to 1, and intermediate values were linearly rescaled between 0 and 1. This transformation, applied per marker across the whole cohort, was stored as the qn assay. Further analyses were performed in R.

#### Single-cell phenotyping

First, manual gating on the markers Histone 3 and CD45 was performed to identify immune and non-immune cell populations. PhenoGraph was used to cluster immune and non-immune populations with k = 150 and k = 200, respectively. The z-score normalized expression of the following markers was employed for clustering: HLA-DR, CD3, CD4, CD8, CD14, CD20, CD28, CD56, CD68, CD86, CD163, for the immune cell subpopulations and PDGFRα, COL1, fibroblast activation protein (FAP), CD90, CD34, CD31, vWF, PDPN, SM22, CD133, αSMA, PAX7, CD56, CD82, MYOD, MYF5, GLI1, Ki67, for the non-immune cell subpopulations. Next, using the imcRtools R package, uniform manifold approximation and projection (UMAP) and t-Distributed Stochastic Neighbor Embedding (tSNE) plots were generated. Clusters were annotated according to the expression levels of cell-type-specific markers. Myofiber objects were assigned to four subsets by gating on normalized (qn) HLA-DR and CD56 intensities, followed by visual review of the gated objects.

#### Spatial analysis

A spatial graph was constructed using imcRtools::buildSpatialGraph with seven nearest neighbors and a maximum distance of 100 µm. Neighborhood compositions were calculated using imcRtools::aggregateNeighbors, and cells were assigned to eight cellular neighborhoods (CNs) by k-means clustering. k-means was run with k = 10, and two pairs with similar cluster compositions were merged, resulting in eight CNs. Myonuclear objects were excluded from spatial analyses to avoid multiple counting of myofibers, which were represented by myofiber objects.

Pairwise spatial associations were analyzed separately for each sample using imcRtools. For each cell-type pair, the mean number of neighboring cells was compared with an empirical null distribution generated by 1,000 permutations of cell-type labels. Each interaction pair was evaluated in both directions, excluding samples in which either of the two cell types was absent. Associations with p < 0.05 were classified as attraction or avoidance when neighboring-cell counts were higher or lower than expected, respectively. Each sample was scored +1 (attraction), -1 (avoidance) or 0 (not significant); p values were not corrected for multiple testing. Circos diagrams, generated with circlize [21], show the mean of the sample scores per disease group (range -1 to 1; each sample weighted equally), with MuSCs or myofibers as the source population; neighborhood composition was visualized with ggplot2. These spatial scores describe enrichment or depletion of neighbors and do not measure cell-cell interaction or molecular signaling.

For each MuSC, the Euclidean distance to the nearest endothelial cell (EC) and fibro-adipogenic progenitor (FAP) within the same sample was calculated. Patient-level near fractions were defined as the proportion of MuSCs located within 100 µm of the respective cell type, pooling all ROIs from the same patient. To account for cell-type abundance, null distributions were generated using 999 permutations of EC and FAP labels among eligible non-MuSC cells within each ROI, preserving cell-type counts and excluding immune cells, myofibers, and myonuclear objects. Patients lacking MuSCs of a given subset were excluded from the corresponding analysis, and statistical comparisons were performed only when at least two patients per group were available. The plotted near fractions represent observed spatial proximity.

#### Trajectory analysis

Separate trajectory analyses were performed for MuSCs and FAPs using standardized expression values from the qn assay within each cell compartment. Diffusion map embeddings were generated using destiny [22], and pseudotime trajectories were inferred using Slingshot [23] based on the first five diffusion components, without predefining starting or terminal populations. The inferred trajectories were subsequently oriented such that GLI1^low^;PAX7^hi^ MuSCs and CD34^hi^ FAPs corresponded to the low-pseudotime ends of their respective trajectories. Trajectory inference was based on PAX7, MYOD, MYF5, Ki67, CD56, CD82, CD90, and GLI1 expression for MuSCs, and on PDGFRα, CD34, CD90, and COL1 expression for FAPs.

#### Spatial collagen analysis

For each ROI, the COL1 channel was extracted from the images exported by Steinbock [24]. Signal intensities were arcsinh-transformed and smoothed using a Gaussian filter (σ = 1 pixel). Otsu thresholds were calculated for individual images, and their median was applied as a global threshold for collagen segmentation. The resulting binary collagen masks were refined by morphological opening using a disc-shaped structuring element (radius = 1 pixel). Collagen coverage was calculated as the proportion of tissue area occupied by collagen in each ROI and subsequently averaged per patient.

To characterize the spatial relationship between cells and collagen, two parameters were calculated for each cell: (i) the Euclidean distance from the cell centroid to the nearest collagen-positive pixel and (ii) local collagen thickness within a 20 µm radius of the cell centroid. Local collagen thickness was approximated using a Euclidean distance transform, assigning each collagen-positive pixel twice its distance to the nearest collagen boundary. These values were averaged across all collagen-positive pixels within 20 µm of the cell centroid, with a value of zero assigned when no collagen was present within this radius. Local collagen thickness was summarized as the median per patient and cell type, including only patients with at least five cells of the respective type. Distances to collagen were summarized as the mean across all cells of each cell type. Image processing and analysis were performed in R using EBImage [25].

#### TACCO transfer of MuSC and FAP subsets

IMC-defined MuSC and FAP subsets were mapped onto the corresponding cell compartments of the previously published single-nucleus RNA sequencing (snRNA-seq) dataset by Nelke et al., comprising six IBM patients and four non-diseased controls [26], using TACCO (version 0.1.dev1) [27]. The transfer was based on markers shared across the two modalities: PAX7, CD82, MYOD1, MYF5, CD56 (NCAM1), and CD90 (THY1) for MuSCs, and CD34, PDGFRα (PDGFRA), COL1A1, and CD90 (THY1) for FAPs. CD56 was additionally used as a negative marker for FAP quality control.

Label transfer was performed using TACCO’s optimal transport-based annotation method, incorporating patient-averaged IMC subset frequencies. This approach assigned each nucleus a probability of belonging to each IMC-defined subset. For each subset, donor-level pseudobulk expression profiles were generated by weighting nuclear transcript counts by the corresponding assignment probabilities. Only profiles with at least five weighted nuclei were retained, and differential expression analysis required at least two eligible donors per group for MuSCs and three for FAPs.

Differential gene expression between IBM and controls was assessed using edgeR and limma-voom, with lowly expressed genes filtered out and library sizes normalized using the trimmed mean of M-values (TMM) method. Positive log fold changes indicated higher expression in IBM. Gene set enrichment analysis was performed using fgsea against the MSigDB Hallmark and Gene Ontology Biological Process collections, with genes ranked by their moderated t-statistics. Enrichment p-values were adjusted using the Benjamini-Hochberg method, separately for Hallmark and GO Biological Process gene sets. For MuSCs, correction was performed jointly across all subsets, whereas for FAPs, correction was performed separately for each subset-specific IBM versus control comparison.

#### Patient and public involvement

Patients or the public were not involved in study design, conduct or reporting or dissemination of the data.

### Statistical analysis

Group comparisons used patient-level summaries and Kruskal-Wallis tests with Dunn pairwise comparisons. Frequencies of MuSCs, FAPs, vascular cells, proliferating stromal cells and immune cell populations were calculated among all single-nucleated cell objects, whereas myofiber subset frequencies were calculated among all myofiber objects. CN frequencies were calculated among all objects in the spatial graph excluding the myonuclear objects. All objects were used in the collagen correlation analysis. CN frequency comparisons used Holm-adjusted Dunn tests; proximity comparisons used uncorrected Dunn p values. Binary histopathological associations were assessed with Wilcoxon rank-sum tests. Associations between cell frequencies and asinh-transformed mean collagen I signal were assessed using Spearman correlations with 95% percentile bootstrap confidence intervals. All tests were two-sided; bootstrap confidence intervals used 2,000 resamples of patients, and heatmap associations were assessed by univariable linear regression. Patients missing clinical or histopathological values were excluded from the respective analysis. Analyses were performed in R 4.4.2. Analyses were exploratory; p < 0.05 was the nominal threshold unless an adjusted threshold was specified.

## Results

### IMC resolves distinct MuSC phenotypes in DM, IBM and control muscle

IMC identified 43,781 non-myofiber cells (DM, 24,056; IBM, 11,391; controls, 8,334), including 12,735 MuSCs (DM, 6,676; IBM, 4,165; controls, 1,894). MuSC annotation combined PAX7, MYOD, MYF5, CD56 and CD82 expression profiles with exclusion of stromal, vascular, immune and myofiber marker profiles (figure 1).

**Figure 1.**
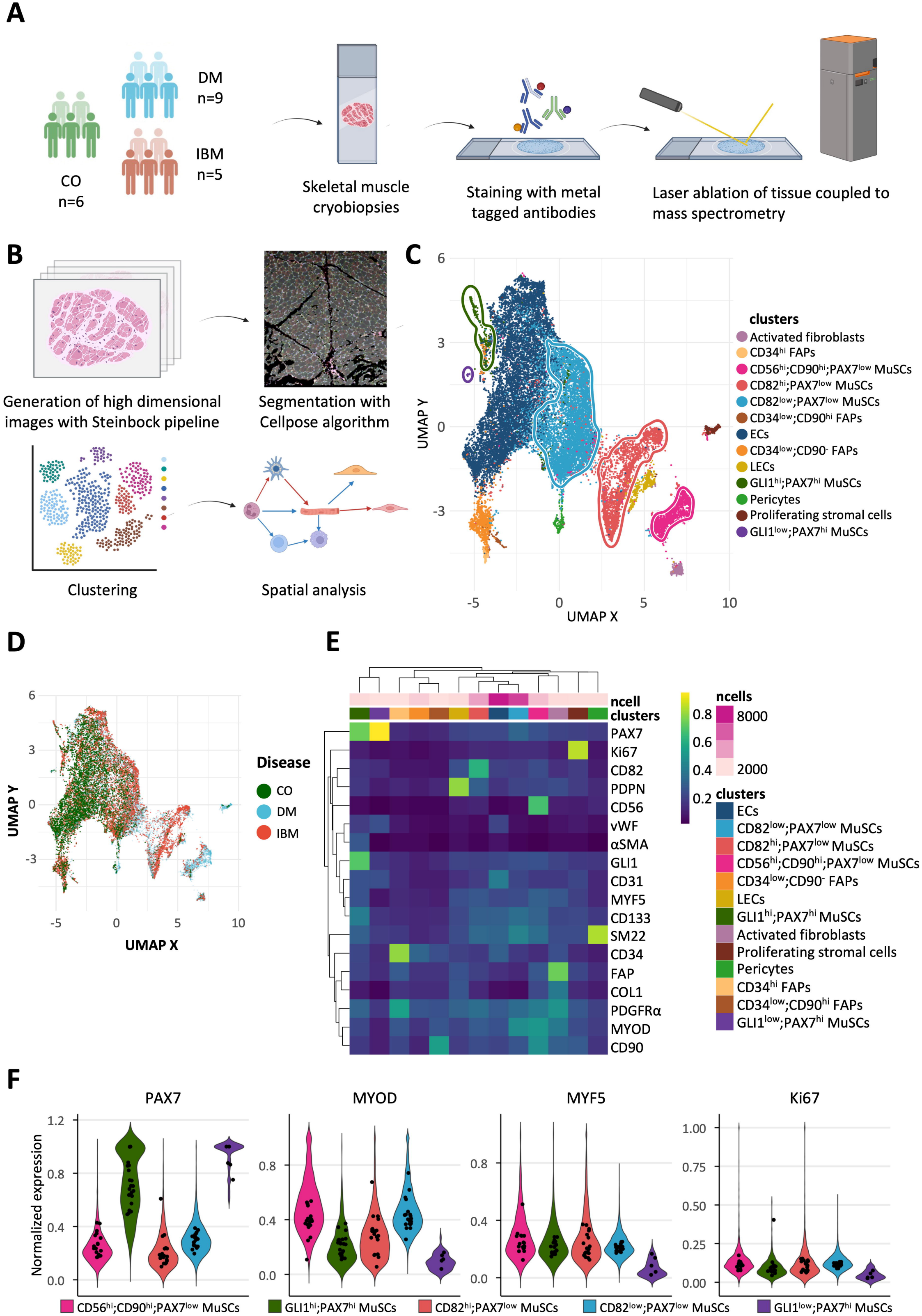
IMC workflow and IMC-resolved tissue-resident cellular landscape in muscle biopsies of patients with DM, IBM and controls. **A-B:** Schematic representation of the study cohort and analysis workflow. **C:** Uniform manifold approximation and projection (UMAP) of tissue-resident cell clusters. Colored outlines mark the main region of each MuSC subpopulation. D: UMAP with the distribution of the tissue-resident cell clusters across disease groups. **E:** Heatmap of mean normalized marker expression across single nucleated tissue-resident cell populations. **F:** Violin plots showing object-level expression of PAX7, MYOD, MYF5 and Ki67 across the five MuSC subpopulations; black points are patient-by-cluster medians. CO: non-IIM control; DM: dermatomyositis; IBM: inclusion body myositis; MuSC: muscle stem cell; FAP: fibro-adipogenic progenitor; EC: endothelial cell; LEC: lymphatic endothelial cell; IMC: imaging mass cytometry.

Five MuSC subpopulations were distinguished: GLI1^low^;PAX7^hi^, GLI1^hi^;PAX7^hi^, CD82^low^;PAX7^low^, CD82^hi^;PAX7^low^ and CD56^hi^;CD90^hi^;PAX7^low^. The two PAX7-high populations differed in GLI1 expression; the PAX7-low populations differed in CD82, CD56 and CD90 expression. Diffusion-map analysis with a Slingshot curve placed these populations along an inferred myogenic continuum (figure 2). Transfer of IMC labels to snRNA-seq data identified negative enrichment scores for several metabolic gene sets across all MuSC subsets in IBM relative to controls; a separate GLI1^low^;PAX7^hi^ MuSC comparison also showed negative enrichment of myogenesis and muscle contraction-related gene sets (supplementary figure S1).

**Figure 2.**
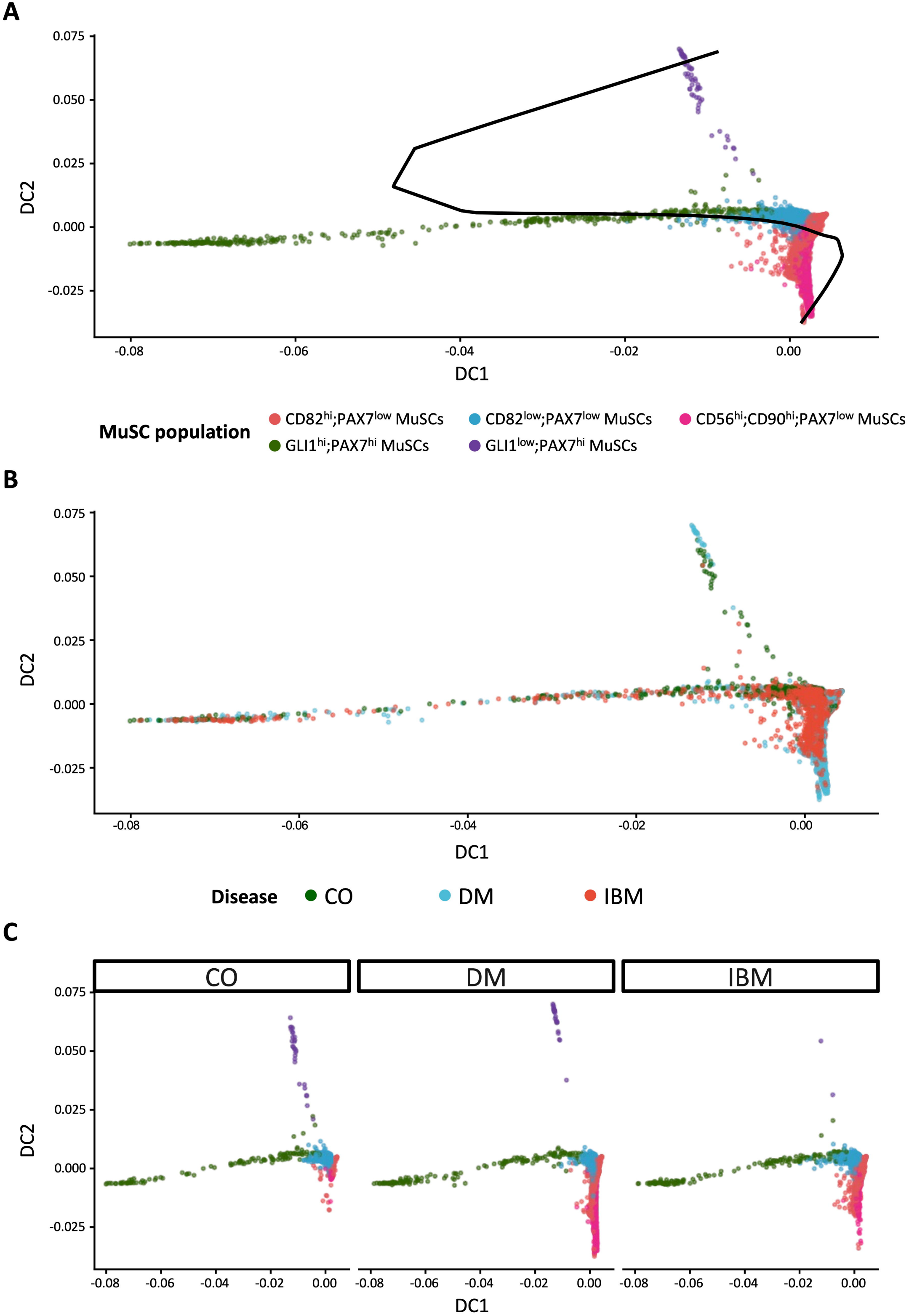
Diffusion map pseudotime ordering of the MuSCs. **A:** MuSCs in the diffusion map embedding colored by population. The Slingshot curve is represented in black. **B:** The same embedding colored by disease group. **C:** Population-colored embeddings shown separately for each group. CO: non-IIM control; DM: dermatomyositis; IBM: inclusion body myositis; MuSCs: muscle stem cells; DC: diffusion component. The fitted curve is an inferred cross-sectional trajectory and does not establish lineage direction.

FAPs were identified by PDGFRα and CD34 expression with absence of CD56, and subdivided into CD34^hi^, CD34^low^;CD90^-^ and CD34^low^;CD90^hi^ populations. COL1- and PDGFRα-high cells were annotated as activated fibroblasts. Diffusion-map analysis connected these stromal phenotypes along an inferred trajectory (supplementary figure S2). Following label transfer to RNA data, displayed interferon-response gene sets had positive enrichment scores in IBM versus controls within CD34^hi^ and CD34^low^;CD90^-^ FAP states, whereas myogenesis had a negative score in the CD34^low^;CD90^hi^ state (supplementary figure S3).

Four myofiber subsets were distinguished by HLA-DR and CD56 expression and labeled HLA-DR^-^;CD56^-^, HLA-DR^-^;CD56^+^, HLA-DR^+^;CD56^-^ and HLA-DR^+^;CD56^+^ (supplementary figure S4). Immune phenotyping resolved antigen-presenting cells (APCs), CD163-positive macrophage subsets, HLA-DR^-^;CD20^+^ B cells and CD4^+^ or CD8^+^ T-cell subsets (supplementary figure S5).

### MuSC and tissue-resident population frequencies differ across disease groups

CD82^hi^;PAX7^low^ MuSC frequencies were higher in DM and IBM than in controls (p = 0.005; figure 3). CD56^hi^;CD90^hi^;PAX7^low^ MuSCs also showed higher frequencies in the IIM groups. In contrast, GLI1^low^;PAX7^hi^ MuSC frequencies were numerically lower in DM and IBM, while GLI1^hi^;PAX7^hi^ and CD82^low^;PAX7^low^ MuSC frequencies were numerically higher in IBM. Collectively, these shifts suggest injury-induced activation of regenerative programs alongside potentially impaired replenishment of the quiescent MuSC pool. CD34^low^;CD90^-^ FAPs were enriched and CD34^low^;CD90^hi^ FAPs were numerically increased in IBM compared with DM (supplementary figures S6 and S7). The frequencies of individual myofiber subsets also varied, with increased frequencies of HLA-DR^+^;CD56^+^ myofibers in IBM compared with controls, suggesting an increased prevalence of regenerating myofibers exhibiting an immunologically activated phenotype (supplementary figures S6 and S8). Vascular, proliferating stromal, myeloid and lymphoid population frequencies and representative tissue maps are shown in supplementary figures S9-S11.

**Figure 3.**
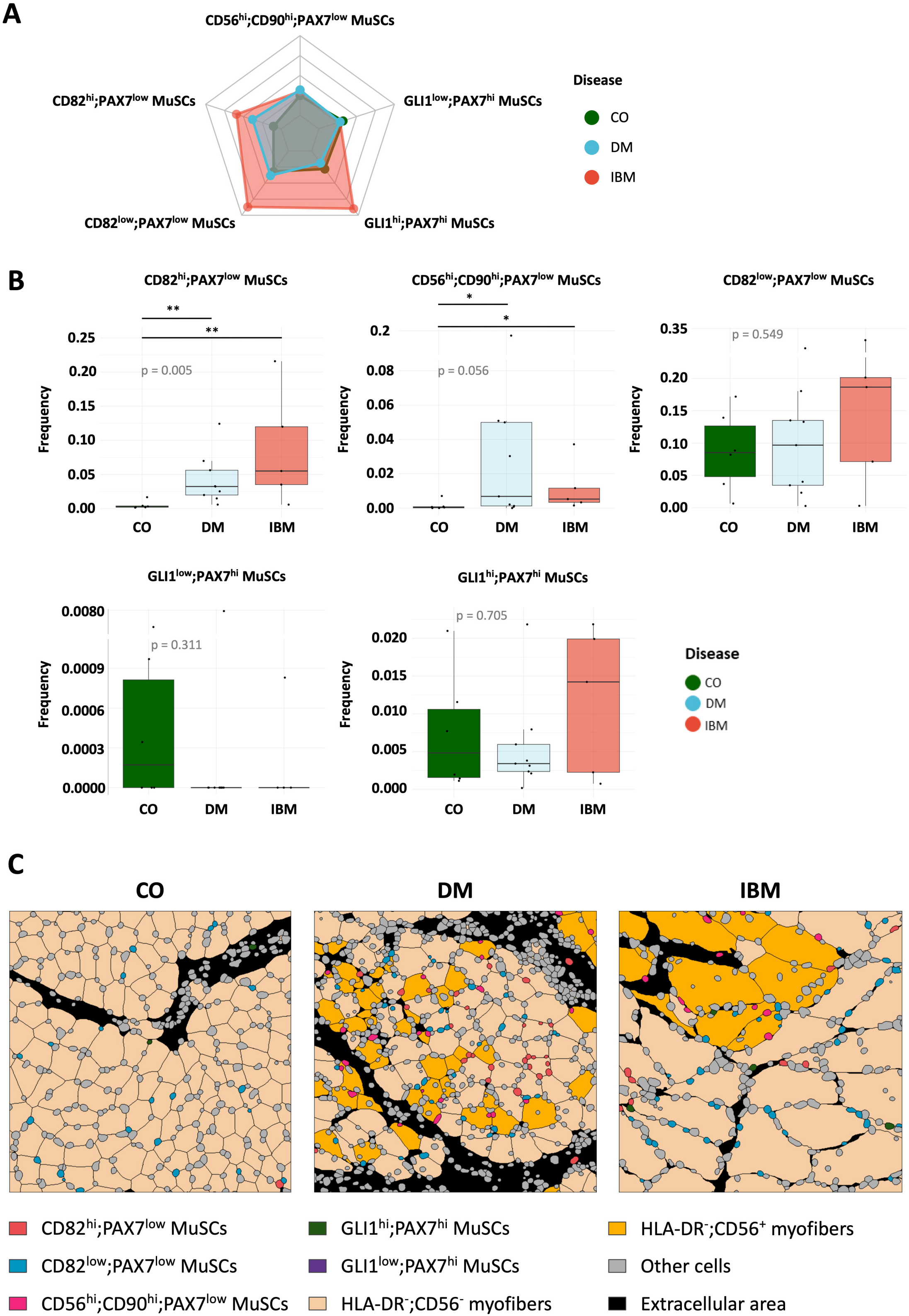
Distribution of MuSC subsets in muscle biopsies of patients with DM or IBM and controls. **A:** Radar chart illustrating the distribution of the frequencies of MuSC subpopulations across disease groups. Patient-level frequencies were calculated within the tissue-resident compartment, including myofiber myonuclei in the denominator, standardized within each MuSC population across patients, and summarized by the disease-group median. **B:** Boxplots illustrating the raw frequencies of individual MuSC populations at the patient level. Boxes show the interquartile range with the median. Group differences were assessed by Kruskal–Wallis testing followed by Dunn pairwise comparisons; significant pairwise comparisons are indicated by brackets and symbols: *: p < 0.05; **: p < 0.01. **C:** Representative Cytomapper images illustrating the spatial distribution of the distinct MuSC subpopulations and myofiber subsets. Extracellular space is represented in black. CO: non-IIM control; DM: dermatomyositis; IBM: inclusion body myositis; MuSC: muscle stem cell.

### MuSC subpopulations occupy distinct tissue niches

Clustering of CN compositions identified eight CNs, five of which were associated with distinct MuSC phenotypes (figure 4; supplementary figure S12). The CD82^hi^;PAX7^low^ MuSC CN contained CD34^low^;CD90^-^ FAPs and lymphatic endothelial cells (LECs), whereas the CD82^low^;PAX7^low^ MuSC CN was characterized by HLA-DR^-^;CD56^-^ myofibers. The GLI1^hi^;PAX7^hi^ MuSC CN was enriched in activated fibroblasts and HLA-DR^-^;CD56^+^ myofibers. The quiescent GLI1^low^;PAX7^hi^ MuSC niche comprised CD34^low^;CD90^-^ FAPs, HLA-DR^-^;CD56^-^ myofibers, and ECs. In contrast, the CD56^hi^;CD90^hi^;PAX7^low^ MuSC CN was enriched in CD34^low^;CD90^hi^ FAPs, activated fibroblasts, HLA-DR^-^;CD56^+^ and HLA-DR^+^;CD56^+^ myofibers, pericytes, and distinct macrophage and T cell subsets, consistent with an inflammatory regenerative niche.

**Figure 4.**
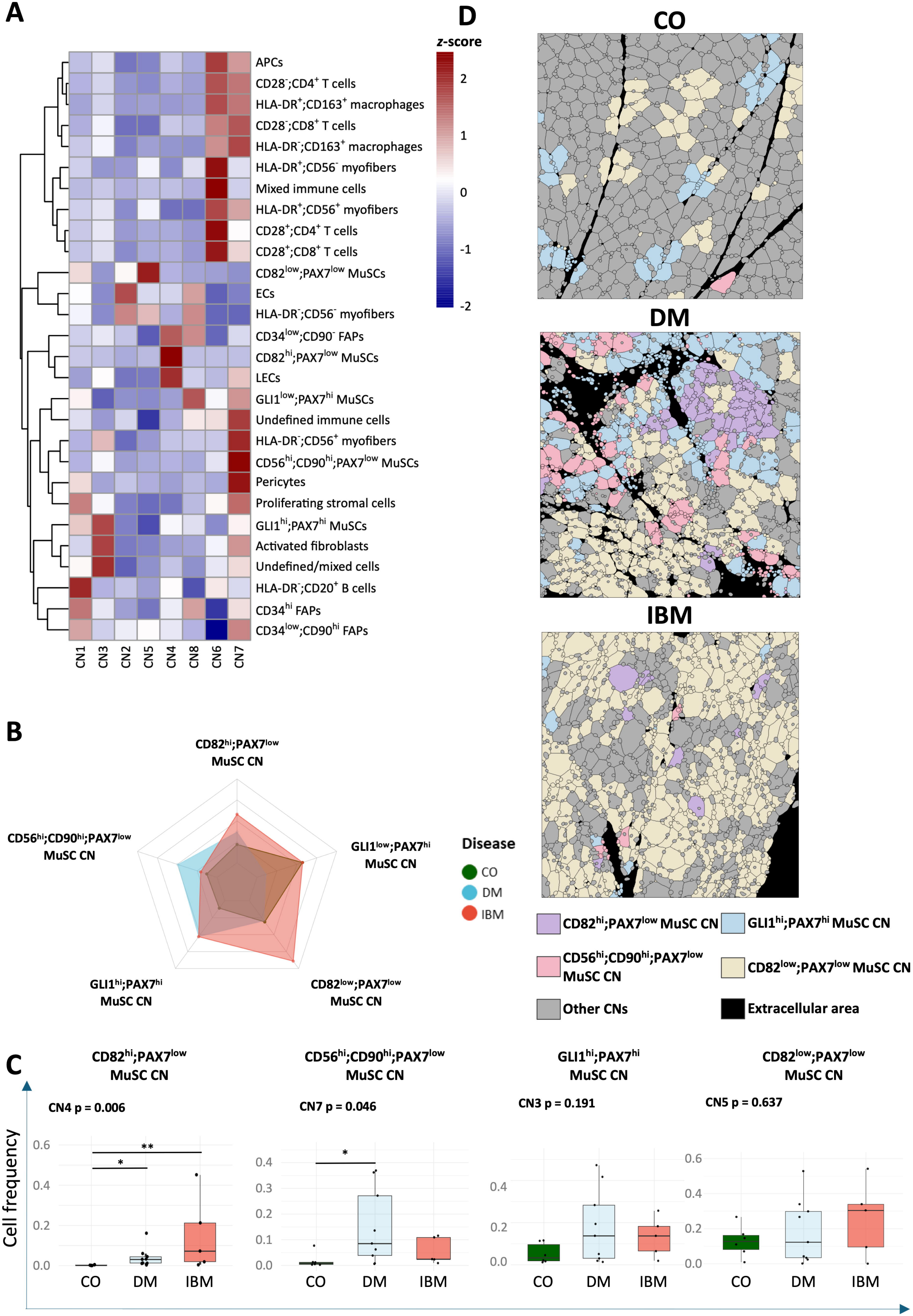
MuSC-associated tissue niches in muscle biopsies of patients with DM or IBM and controls. **A:** Heatmap showing the cellular composition of the distinct cellular neighborhoods. CNs were defined using a seven-nearest-neighbor graph with a 100 µm maximum distance and k-means clustering. The color displays the z-scored percentage of each cell type in each of the eight CNs. **B:** Radar chart of MuSC-associated CN frequencies across groups. **C:** Boxplots showing the patient-level frequencies of MuSC-associated CNs across disease groups. Kruskal–Wallis p values are shown; significant Dunn comparisons were Holm-adjusted; significant pairwise comparisons are indicated by brackets and symbols: *: p < 0.05; **: p < 0.01. **D:** Representative tissue maps of the distinct MuSC-associated CNs in DM, IBM, and control muscles. Extracellular space is represented in black. CO: non-IIM control; DM: dermatomyositis; IBM: inclusion body myositis; MuSC: muscle stem cell; FAP: fibro-adipogenic progenitor; EC: endothelial cell; LEC: lymphatic endothelial cell; APCs: antigen-presenting cells; CN: cellular neighborhood.

The remaining CNs were associated with ECs, HLA-DR^-^;CD20^+^ B cells, and an immune-enriched, immunologically activated HLA-DR^+^;CD56^-^ myofiber compartment. The EC-associated CN was reduced in DM and IBM relative to controls, consistent with previously reported alterations in the muscle microvasculature [28,29], while the immune-enriched immunologically activated HLA-DR^+^;CD56^-^ myofiber CN was more frequent in both disease groups (supplementary figure S13). The CD82^hi^;PAX7^low^ MuSC CN was enriched in DM and IBM relative to controls, and the inflammatory regenerative niche of CD56^hi^;CD90^hi^;PAX7^low^ MuSC was enriched in DM. The activated, GLI1^hi^;PAX7^hi^ MuSC CN was numerically increased in both IIM groups, whereas the CD82^low^;PAX7^low^ MuSC CN was numerically increased in IBM compared with non-IIM controls (figure 4C).

### MuSC spatial associations with stromal, myofiber and immune populations differ across groups

Permutation-based spatial analyses identified attraction or avoidance between cell populations relative to patterns expected after randomizing cell labels. Spatial attraction between MuSC and FAP subsets was observed for several subset pairs in controls and fewer pairs in DM, whereas spatial avoidance of MuSCs with FAPs predominated in IBM (figure 5A). This disruption of MuSC-FAP spatial relationships may compromise the regenerative support provided by FAPs, potentially contributing to impaired muscle regeneration, particularly in IBM. In contrast, MuSC-myofiber associations showed more extensive attraction involving multiple MuSC subsets in IBM than in controls or DM (figure 5B). CD56^hi^;CD90^hi^;PAX7^low^ MuSC attraction to activated fibroblasts was present across all groups, suggesting a role for activated fibroblasts in muscle regeneration (supplementary figure S14).

**Figure 5.**
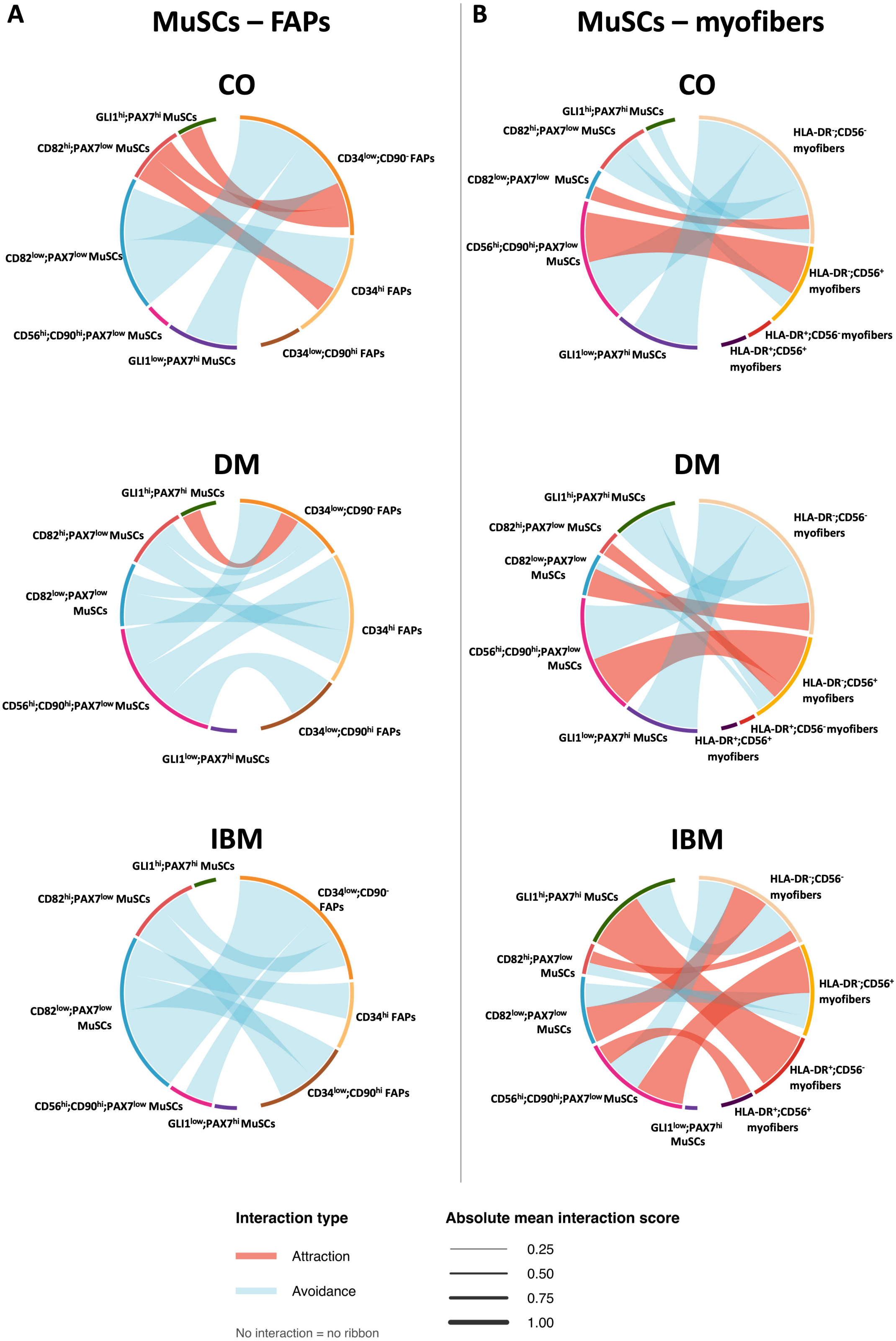
IMC-resolved spatial interactions of MuSC subsets with FAP and myofiber subsets in muscle biopsies of patients with DM or IBM and controls. **A:** Circos plots summarize spatial associations of MuSCs and FAPs. B: Circos plots summarize spatial associations of MuSC and myofiber subsets. In each panel, plots are shown for CO, DM and IBM from top to bottom. CO: non-IIM control; DM: dermatomyositis; IBM: inclusion body myositis; MuSCs: muscle stem cells; FAPs: fibro-adipogenic progenitors; HLA-DR: human leukocyte antigen-DR. Red ribbons indicate attraction and blue ribbons avoidance; ribbon width represents the absolute mean interaction score. Absence of a ribbon denotes no displayed interaction. Scores derive from within-sample cell-label permutation tests (1,000 permutations; nominal p < 0.05) and are summarized by disease group.

Nearest-neighbor analysis provided a complementary measure of proximity (supplementary figure S14B). The fractions of CD82^hi^;PAX7^low^ (p = 0.032) and GLI1^hi^;PAX7^hi^ MuSCs (p = 0.046) within 100 µm of a FAP were lower in DM than in controls; the latter was also lower in DM compared with IBM (p = 0.044). These differences followed the lower FAP density in DM and were not significant after adjustment for cell type abundance.

Myeloid association patterns also varied between disease groups: controls showed APC attraction involving GLI1^hi^;PAX7^hi^ and CD82^hi^;PAX7^low^ MuSCs, whereas IBM showed prominent attraction between GLI1^hi^;PAX7^hi^ MuSCs and HLA-DR^+^;CD163^+^ macrophages (supplementary figure S15A). Spatial interactions of MuSCs with lymphoid cells also differed between controls and IIM groups (supplementary figure S15B). In control muscles, CD82^hi^;PAX7^low^, CD82^low^;PAX7^low^ and CD56^hi^;CD90^hi^;PAX7^low^ MuSCs showed prominent attraction to CD28^+^;CD8^+^ T cells, HLA-DR^-^;CD20^+^ B cells, and CD28^-^;CD8^+^ T cells, respectively. In DM, MuSC subsets instead showed spatial attraction to CD4^+^ T cell subsets, whereas in IBM, GLI1^hi^;PAX7^hi^ MuSCs showed interactions with both CD28-negative and -positive CD8^+^ T cells.

Myofiber-immune diagrams further showed myeloid attraction in DM and IBM and broader lymphoid attraction in IBM (supplementary figure S16A,B). Together, these analyses identify MuSC-subset-specific spatial organization across stromal, myofiber and immune compartments.

### MuSC abundance and local collagen features are associated with histopathological remodeling

Across patients with DM and IBM, GLI1^hi^;PAX7^hi^ MuSC abundance was higher in biopsies with fatty degeneration (Wilcoxon p = 0.028; figure 6). CD82^low^;PAX7^low^ MuSC abundance was lower in biopsies with perimysial fibrosis (p = 0.038) or regenerating myofibers (p = 0.005). The corresponding CN was also less abundant in biopsies with regenerating myofibers (p = 0.011) or perimysial fibrosis (p = 0.022; supplementary figure S17) in the combined IIM groups.

**Figure 6.**
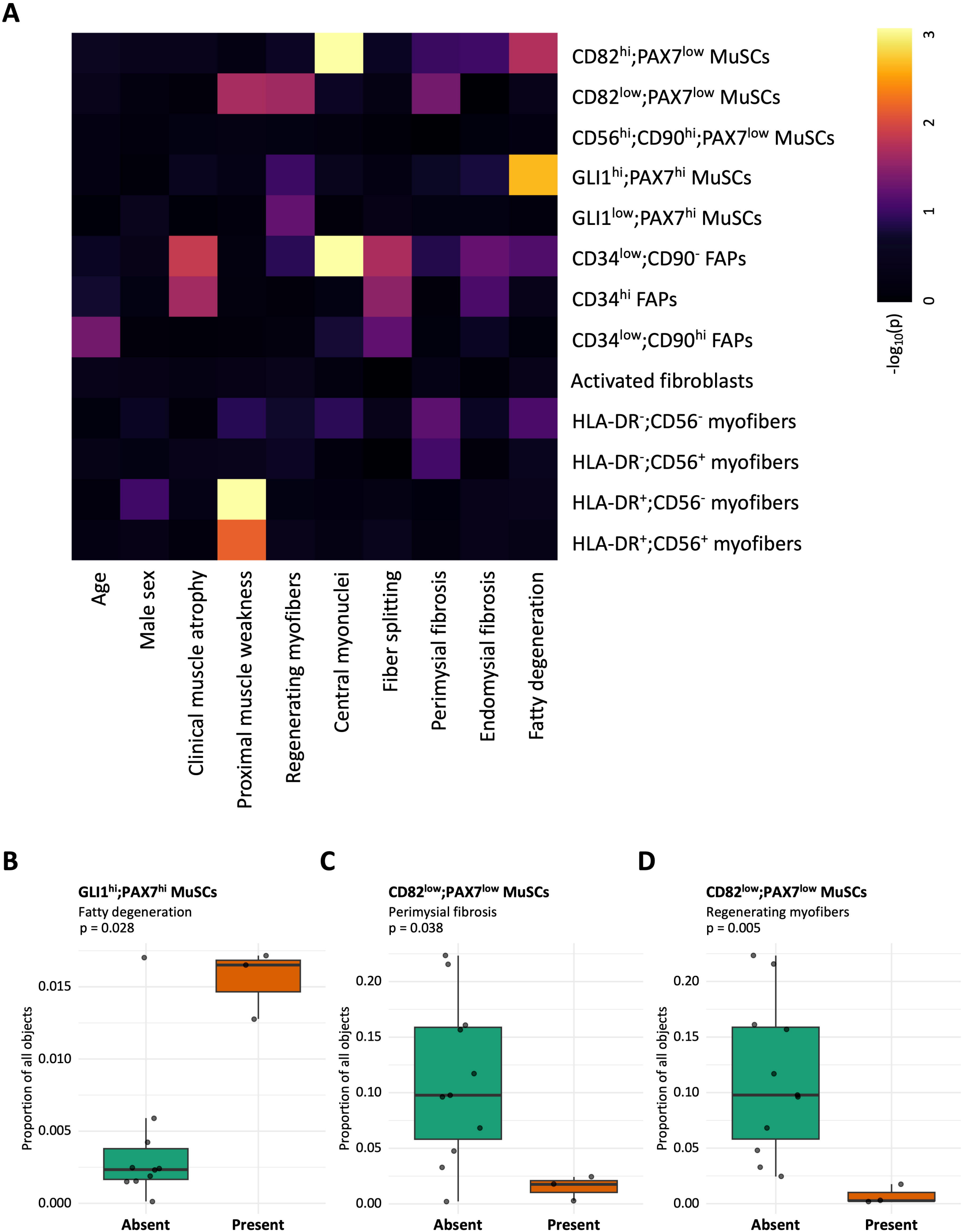
Associations of cell populations with standard histopathological features. **A:** Overview heatmap of associations between cell populations and clinical, demographic or histopathological features in DM and IBM patients (n = 14). **B–D:** Selected associations of GLI1^hi^;PAX7^hi^ MuSCs with fatty degeneration (**B**), and CD82^low^;PAX7^low^ MuSCs with perimysial fibrosis (**C**) and regenerating myofibers (**D**). Heatmap p values derive from univariable linear regression of population frequency on each feature; binary variables in B–D were tested with Wilcoxon rank-sum tests. Boxes show median and interquartile range. MuSCs: muscle stem cells; FAPs: fibro-adipogenic progenitors; HLA-DR: human leukocyte antigen-DR. Heatmap color represents −log10(p), not the direction or magnitude of association. Displayed p values are exploratory.

Consistent with previous literature [30,31], the collagen I-positive tissue area was higher in DM than in controls and numerically higher in IBM (supplementary figure S18). CD56^hi^;CD90^hi^;PAX7^low^ MuSCs were among the populations closest to collagen deposits and their frequency correlated positively with the mean collagen type I signal (supplementary figures S18C and S19A). Local collagen thickness within a 20 µm radius around CD82^low^;PAX7^low^ and GLI1^hi^;PAX7^hi^ MuSCs was higher in DM than in non-IIM control muscles (supplementary figure S19B).

## Discussion

This study maps five MuSC phenotypes and their local cellular environments in DM, IBM and control muscle. Our study associates MuSC heterogeneity with spatial organization and histopathological remodeling in the same biopsies to demonstrate that individual MuSC phenotypes occupy distinct neighborhoods, show different associations with neighboring populations, and relate differently to regeneration and fibrofatty change. Human single-cell studies have established functional MuSC heterogeneity, and recent myositis atlases have resolved disease-associated myogenic, vascular and immune programs. [8,32,33] Spatial transcriptomics has also linked inflammatory niches to selective myofiber vulnerability in IBM. [7] Our protein-based analysis extends this work by resolving the tissue context of individual MuSC phenotypes within stromal, vascular, immune and myofiber environments.

The five MuSC phenotypes comprised PAX7-high and PAX7-low populations with distinct patterns of GLI1, CD82, CD56, and CD90 expression, consistent with a spectrum of myogenic cell states. Recent work in mouse and human muscle shows that CD90 distinguishes quiescent MuSC subsets with different activation kinetics; CD90-positive MuSCs are primed for faster activation while extracellular matrix signals help to maintain quiescence. [34] This finding supports the potential biological relevance of CD90-associated heterogeneity, without equating our CD56^hi^;CD90^hi^;PAX7^low^ population with those experimentally defined subsets. Our IMC-based pseudotime analysis characterizes CD56^hi^;CD90^hi^;PAX7^low^ as a more differentiated MuSC subset.

The enrichment of CD82^hi^;PAX7^low^ MuSCs and their CN in DM and IBM indicates a shared alteration of the myogenic compartment, whereas the CD56^hi^;CD90^hi^;PAX7^low^ MuSC CN was particularly enriched in DM. Together with the numerical reduction in GLI1^low^;PAX7^hi^ cells, these findings are compatible with redistribution of myogenic states during ongoing injury and a potentially impaired replenishment of the quiescent MuSC pool. MuSC accumulation alone, however, cannot distinguish effective regeneration from persistence of incompletely differentiating cells. Recent single-cell work in DM and IMNM linked aberrant myogenic differentiation to interferon-associated programs, with particularly prominent type I interferon activity in DM. [8] Our label-transfer analyses add complementary evidence of lower enrichment of selected metabolic programs in IBM and of muscle-related programs in the GLI1^low^;PAX7^hi^ subset. These observations provide evidence that an expanded myogenic compartment can coexist with a reduced replenishment of the quiescent MuSC pool and an impaired regenerative competence of quiescent MuSCs; further functional studies are needed to further validate these hypotheses.

A further contribution of our study is the identification and characterization of distinct cellular niches associated with individual MuSC phenotypes. The CD56^hi^;CD90^hi^;PAX7^low^ MuSC niche comprised CD34^low^;CD90^hi^ FAPs, activated fibroblasts, HLA-DR^-^;CD56^+^ and HLA-DR^+^;CD56^+^ myofibers, CD163-expressing macrophages, and CD4^+^ or CD8^+^ CD28-negative T cells, positioning this MuSC population at the intersection of regenerative, inflammatory, and fibrotic remodeling. The spatial association of these MuSCs with activated fibroblasts and CD56-expressing myofibers, their proximity to collagen deposits, and their positive association with the extent of collagen deposition further support this interpretation. Such spatial organization may reflect the recruitment or retention of myogenic cells within chronically injured regions or the influence of local cellular and extracellular matrix-derived signals on their differentiation. Future spatial transcriptomic studies may help elucidate the molecular mechanisms through which these stromal, myofiber, and immune cell populations collectively modulate MuSC fate and regenerative capacity.

Our findings suggest that alterations in MuSCs are accompanied by a spatial reorganization of the stromal compartment. In control muscle, several MuSC and FAP subsets were located in close proximity, whereas in IBM, these populations were predominantly spatially separated. Since FAPs support MuSC differentiation following muscle injury [35,36], their spatial separation in IBM may limit the exposure of MuSCs to regenerative signals derived from FAPs, potentially contributing to impaired muscle regeneration. Senescent FAP phenotypes and altered collagen expression have previously been described in IBM. [31] More recent IIM studies identified inflammatory FAP niches containing MuSCs and macrophages, with experimental evidence that combined EGF and TGF-β exposure can prime human FAPs towards persistent inflammatory and fibrotic programs. [26] Experimental muscle-injury studies also show that FAPs transiently support myogenic differentiation, while dysregulated FAP survival favors fibrosis during chronic injury. [35,36] Our results therefore support the hypothesis that altered access to supportive stromal cues may contribute to changes in MuSC states.

In IBM, MuSCs and myofibers demonstrated extensive spatial attraction alongside more focused attractions between MuSC populations and macrophages. In contrast, MuSCs demonstrated spatial avoidance of FAPs. This combination suggests specific reorganization of the regenerative environment. In light of the inflammatory and stressed myofiber compartments described by spatial transcriptomics in IBM, [7] increased myofiber association of MuSCs might reflect local accumulation of myogenic cells around damaged fibers without successful repair. The different MuSC-lymphoid patterns in DM and IBM further suggest that these cells encounter distinct immune environments, although our IMC panel cannot assign reparative or deleterious functions to neighboring immune cells. The reduced EC-associated CN in both diseases also highlights altered vascular organization within the pathologically remodeled cellular niches.

The histopathological associations further distinguish MuSC states according to their remodeling context. Higher GLI1^hi^;PAX7^hi^ abundance in biopsies with fatty degeneration may reflect a myogenic response to chronic damage without effective tissue regeneration. Conversely, lower CD82^low^;PAX7^low^ MuSC and CN abundance in biopsies with regenerating myofibers or perimysial fibrosis may reflect changes in MuSC differentiation states during muscle regeneration and fibrotic remodeling. The increased local collagen thickness around CD82^low^;PAX7^low^ and GLI1^hi^;PAX7^hi^ MuSC phenotypes in DM further highlights alterations in their extracellular matrix microenvironment and provides further evidence that cues from the extracellular matrix can regulate MuSC fate. Together, the findings suggest that regenerative and fibrofatty changes coexist with distinct myogenic states, while their temporal sequence and causal relationships require further studies.

These observations generate hypotheses for subsequent validation in functional and longitudinal studies. Co-culture or ex vivo models are required to test by which molecular mechanisms FAPs, immune cells or matrix environments alter the differentiation and fusion of the MuSC phenotypes identified in this study. Longitudinal sampling could establish whether control of inflammation is accompanied by recovery of these states and their spatial relationships. CAR T-cell therapies and bispecific T-cell engagers have produced encouraging early results in selected refractory autoimmune myositis settings, [12–16] but their effects on altered MuSC states and niches have not been analyzed so far. These findings motivate assessment of tissue repair alongside immune responses.

To our knowledge, this is the first study to map MuSC subpopulations in IIM muscle by IMC. We prioritized biopsies obtained before the initiation of immunosuppressive treatment to minimize potential confounding, although this limited sample availability and treatment effects cannot be entirely excluded. Moreover, autoantibody profiles were unavailable for most patients with DM, precluding analyses by serological subgroup. Further studies in larger, multicenter cohorts with comprehensive serological characterization are therefore warranted to confirm and further explore the MuSC subpopulations described here. The targeted antibody panel enabled protein-level phenotyping in intact tissue, albeit within the limits of the number of markers that can be assessed simultaneously. Integration of untargeted approaches may further refine the characterization of distinct MuSC states beyond the TACCO-based transfer of IMC-defined phenotypes to snRNA-seq data performed in our study. Finally, while our cross-sectional design enabled the identification of distinct MuSC states and their cellular niches in IBM and DM, longitudinal biopsy studies will be required to assess their dynamics during disease progression and in response to treatment.

In conclusion, our study identifies distinct MuSC phenotypes and their unique cellular niches in DM and IBM, linking alterations in the myogenic compartment to inflammation, fatty degeneration and fibrotic remodeling. The distinct spatial relationships with FAP, immune, and myofiber populations suggest that different mechanisms may underlie impaired muscle regeneration in DM and IBM. Our findings provide a basis for therapeutic targeting of disease-specific abnormalities in the MuSC microenvironment, to potentially improve muscle regeneration in IIMs.

## Acknowledgments

We thank the BIH Flow & Mass Cytometry Core Facility and Desiree Kunkel for excellent technical support.

## Author contributions

Conceptualization: AHG, JHWD

Methodology: AHG, BST, YNL, TF, AB, AM, CB, RS, JHWD

Investigation: all authors

Visualization: AHG, BST, AEM, YNL, TF

Funding acquisition: AHG, AEM, JHWD

Project administration: AHG, JHWD

Supervision: AHG, JHWD

Writing - original draft: AHG, JHWD

Writing - review and editing: all authors

All authors revised the article and read and approved the final version before submission.

## Data availability

IMC raw data are available from the corresponding authors upon reasonable request.

## Declaration of generative AI and AI-assisted technologies in manuscript preparation

ChatGPT (OpenAI) and Claude (Anthropic) were used to assist with document formatting and improve readability. Responsibility for the final content remains with the authors.

## Supplemental Material

**Supplementary figure S1. TACCO transfer of IMC MuSC clusters to single-nucleus RNA-sequencing MuSCs. A:** Marker-based transfer quality control. GLI1 is shown for reference only and was not used for label transfer. Color indicates mean donor log2(CPM + 1) expression and dot size the mean donor detection fraction for the displayed RNA markers. **B:** GSEA showing selected metabolic terms comparing IBM versus CO within each transferred MuSC subtype. x-axis = normalized enrichment score (NES); triangle orientation shows which group is higher (up = comparison group, down = reference group), size = |NES|, fill = signed NES. Metabolism-related gene sets passing FDR < 0.05 (Benjamini–Hochberg across all transferred MuSC subsets) are shown, ordered by FDR. **C:** Displayed muscle-related gene sets for the comparison labeled “GLI1^low^;PAX7^hi^ MuSCs: IBM vs CO”. Same encoding as B. CO: non-IIM control; IBM: inclusion body myositis; MuSCs: muscle stem cells; GSEA: gene set enrichment analysis; FDR: false discovery rate.

**Supplementary figure S2. Diffusion map pseudotime ordering of the FAP subsets. A:** FAP subsets in the diffusion map embedding colored by population. The Slingshot curve is illustrated in black. **B:** The same embedding colored by disease group. **C:** Subset-colored embeddings shown separately for each group. CO: non-IIM control; DM: dermatomyositis; IBM: inclusion body myositis; FAPs: fibro-adipogenic progenitors; DC: diffusion component. The fitted curve is an inferred cross-sectional trajectory and does not establish lineage direction.

**Supplementary figure S3. TACCO transfer of IMC FAP clusters to single-nucleus RNA-sequencing FAPs. A:** Marker-based transfer quality control. Color indicates mean donor log2(CPM + 1) expression and dot size the mean donor raw count for the displayed RNA markers. **B:** GSEA comparing IBM versus CO within each transferred FAP subtype. x-axis = normalized enrichment score (NES); triangle orientation shows which group is higher (up = comparison group, down = reference group), size = |NES|, fill = signed NES. The top-ranked gene sets per state are shown (ordered by FDR then |NES|). **C:** GSEA comparing FAP states within CO and within IBM. Same encoding as B. CO: non-IIM control; IBM: inclusion body myositis; FAPs: fibro-adipogenic progenitors; GSEA: gene set enrichment analysis; FDR: false discovery rate.

**Supplementary figure S4. Myofiber subsets defined by HLA-DR and CD56 expression. A:** UMAP of all 20,201 myofiber objects based on MYH2, MYH7, CD56 and HLA-DR (normalized intensities), colored by subset (HLA-DR^-^;CD56^-^: 18,444; HLA-DR^-^;CD56^+^: 1,712; HLA-DR^+^;CD56^-^: 29; HLA-DR^+^;CD56^+^: 16). **B:** Mean expression of MYH7, CD56, MYH2 and HLA-DR per subset, with the number of myofibers per subset. **C:** HLA-DR and CD56 expression per subset; black dots, per-patient means. No HLA-DR^+^ myofibers were detected in non-IIM controls. CO: non-IIM control; DM: dermatomyositis; IBM: inclusion body myositis; HLA-DR: human leukocyte antigen-DR; UMAP: uniform manifold approximation and projection.

**Supplementary figure S5. Phenotypic structure of annotated immune cell populations. A:** Uniform manifold approximation and projection (UMAP) of defined immune populations. **B:** UMAP with the distribution of the immune cell clusters across disease groups. **C:** Heatmap of mean normalized marker expression across immune populations. **D:** Z-score radar chart summarizing the distribution of selected lymphoid and myeloid populations across CO, DM, and IBM. CO: non-IIM control; DM: dermatomyositis; IBM: inclusion body myositis; APCs: antigen-presenting cells; HLA-DR: human leukocyte antigen-DR.

**Supplementary figure S6. Distribution of FAP and myofiber subsets.** Z-score radar chart showing the distribution of the FAP and myofiber subsets across DM, IBM, and control muscles. CO: non-IIM control; DM: dermatomyositis; IBM: inclusion body myositis; FAP: fibro-adipogenic progenitor; HLA-DR: human leukocyte antigen-DR.

**Supplementary figure S7. Frequencies and representative cytomapper images of activated fibroblasts and FAP subsets in muscle biopsies of patients with DM or IBM and controls. A-D:** Boxplots illustrating the raw frequencies of activated fibroblasts and individual FAP subpopulations at the patient level. Boxes show the interquartile range with the median. Group differences were assessed by Kruskal–Wallis testing followed by Dunn pairwise comparisons; significant pairwise comparisons are indicated by brackets and symbols: *: p < 0.05; **: p < 0.01. **E:** Representative Cytomapper images illustrating the spatial distribution of the activated fibroblasts and distinct FAP subsets. Extracellular space is represented in black. CO: non-IIM control; DM: dermatomyositis; IBM: inclusion body myositis; FAPs: fibro-adipogenic progenitors.

**Supplementary figure S8. Frequencies and representative cytomapper images of myofiber subsets in muscle biopsies of patients with DM or IBM and controls. A-D:** Boxplots illustrating the raw frequencies of myofiber subsets at the patient level. Boxes show the interquartile range with the median. Group differences were assessed by Kruskal–Wallis testing followed by Dunn pairwise comparisons; significant pairwise comparisons are indicated by brackets and symbols: *: p < 0.05; **: p < 0.01. **E:** Representative Cytomapper images illustrating the spatial distribution of the distinct myofiber subsets. Extracellular space is represented in black. CO: non-IIM control; DM: dermatomyositis; IBM: inclusion body myositis; HLA-DR: human leukocyte antigen-DR.

**Supplementary figure S9. Frequencies and representative cytomapper images of vascular and proliferating stromal cells in muscle biopsies of patients with DM or IBM and controls. A-D:** Boxplots illustrating the raw frequencies of pericytes (**A**), LECs (**B**), ECs (**C**) and proliferating stromal cells (**D**) at the patient level. Boxes show the interquartile range with the median. Group differences were assessed by Kruskal–Wallis testing followed by Dunn pairwise comparisons; significant pairwise comparisons are indicated by brackets and symbols: *: p < 0.05; **: p < 0.01. **E:** Representative Cytomapper images illustrating the spatial distribution of the LECs, ECs, pericytes and proliferating stromal cells. Extracellular space is represented in black. CO: non-IIM control; DM: dermatomyositis; IBM: inclusion body myositis; ECs: endothelial cells; LECs: lymphatic endothelial cells.

**Supplementary figure S10. Frequencies and representative cytomapper images of myeloid cells in muscle biopsies of patients with DM or IBM and controls. A-C:** Boxplots illustrating the raw frequencies of myeloid cells at the patient level. Boxes show the interquartile range with the median. Group differences were assessed by Kruskal–Wallis testing followed by Dunn pairwise comparisons; significant pairwise comparisons are indicated by brackets and symbols: *: p < 0.05; **: p < 0.01; ***: p < 0.001. **D:** Representative Cytomapper images illustrating the spatial distribution of the myeloid cell subsets. Extracellular space is represented in black. CO: non-IIM control; DM: dermatomyositis; IBM: inclusion body myositis; HLA-DR: human leukocyte antigen-DR.

**Supplementary figure S11. Frequencies and representative cytomapper images of lymphoid cells in muscle biopsies of patients with DM or IBM and controls. A-E:** Boxplots illustrating the raw frequencies of lymphoid cells at the patient level. Boxes show the interquartile range with the median. Group differences were assessed by Kruskal–Wallis testing followed by Dunn pairwise comparisons; significant pairwise comparisons are indicated by brackets and symbols: *: p < 0.05; **: p < 0.01. **F:** Representative Cytomapper images illustrating the spatial distribution of the T cell and HLA-DR^-^;CD20^+^ B cell populations. Extracellular space is represented in black. CO: non-IIM control; DM: dermatomyositis; IBM: inclusion body myositis; HLA-DR: human leukocyte antigen-DR.

**Supplementary figure S12. Cell type composition of CNs in muscle biopsies of patients with DM or IBM and controls.** Each panel corresponds to one cellular neighborhood and illustrates its cellular composition in muscle biopsies of patients with DM or IBM and controls. Each bar sums to 100%. Cellular neighborhoods were derived from the spatial k-nearest-neighbor graph (k = 7, maximum distance 100 µm) by k-means clustering of each cell’s aggregated neighborhood composition. The number of cells underlying each bar is annotated above it. MuSC: muscle stem cell; FAP: fibro-adipogenic progenitor; EC: endothelial cell; LEC: lymphatic endothelial cell; APC: antigen-presenting cell; CO: non-IIM control; DM: dermatomyositis; IBM: inclusion body myositis.

**Supplementary figure S13. Distribution of tissue niches in muscle biopsies of patients with DM or IBM and controls. A–D:** Boxplots showing the patient-level frequencies of CNs across disease groups. Kruskal–Wallis p values are shown; significant Dunn comparisons were Holm-adjusted. **E:** Representative tissue maps of the distinct CNs in DM, IBM, and control muscles. Extracellular space is represented in black. *: p < 0.05; **: p < 0.01. CO: non-IIM control; DM: dermatomyositis; IBM: inclusion body myositis; EC: endothelial cell; CN: cellular neighborhood.

**Supplementary figure S14. IMC-resolved spatial interactions of MuSC subsets with other stromal populations in muscle biopsies of patients with DM or IBM and controls. A:** Circos plots summarize spatial associations of MuSC and stromal populations across disease groups. CO: non-IIM control; DM: dermatomyositis; IBM: inclusion body myositis; MuSC: muscle stem cell; IMC: imaging mass cytometry; FAP: fibro-adipogenic progenitor. Red ribbons indicate attraction and blue ribbons avoidance; ribbon width represents the absolute mean interaction score. Absence of a ribbon denotes no displayed interaction. Scores derive from within-sample cell-label permutation tests (1,000 permutations; nominal p < 0.05) and are summarized by disease group. **B:** Patient-level percentage of MuSCs in each subset lying within 100 µm of the nearest FAP across disease groups. Uncorrected Dunn post-hoc p values (following Kruskal–Wallis tests) are shown; *: p < 0.05; **: p < 0.01, box, median and IQR; whiskers, 1.5×IQR; each point, one patient.

**Supplementary figure S15. IMC-resolved spatial interactions of MuSC subsets with myeloid, antigen-presenting and lymphoid populations in muscle biopsies of patients with DM or IBM and controls. A:** Circos plots summarize spatial associations of MuSC subpopulations with myeloid and antigen-presenting populations. **B:** Circos plots summarize spatial associations of MuSC subpopulations with lymphoid populations. In each panel, plots are shown for CO, DM and IBM from top to bottom. CO: non-IIM control; DM: dermatomyositis; IBM: inclusion body myositis; MuSCs: muscle stem cells; IMC: imaging mass cytometry; APCs: antigen-presenting cells; HLA-DR: human leukocyte antigen-DR. Red ribbons indicate attraction and blue ribbons avoidance; ribbon width represents the absolute mean interaction score. Absence of a ribbon denotes no displayed interaction. Scores derive from within-sample cell-label permutation tests (1,000 permutations; nominal p < 0.05) and are summarized by disease group.

**Supplementary figure S16. IMC-resolved spatial interactions of myofiber subsets with myeloid and lymphoid populations in muscle biopsies of patients with DM or IBM and controls. A:** Circos plots summarize spatial associations of myofiber subsets with myeloid populations. **B:** Circos plots summarize spatial associations of myofiber subsets with lymphoid populations. In each panel, plots are shown for CO, DM and IBM from top to bottom. CO: non-IIM control; DM: dermatomyositis; IBM: inclusion body myositis; HLA-DR: human leukocyte antigen-DR; IMC: imaging mass cytometry. Red ribbons indicate attraction and blue ribbons avoidance; ribbon width represents the absolute mean interaction score. Absence of a ribbon denotes no displayed interaction. Scores derive from within-sample cell-label permutation tests (1,000 permutations; nominal p < 0.05) and are summarized by disease group.

**Supplementary figure S17. Exploratory associations of cellular neighborhoods with standard histopathological features. A:** Overview heatmap of associations between cellular neighborhoods and clinical, demographic or histopathological features in DM and IBM patients (n = 14). **B–C:** CD82^low^;PAX7^low^ MuSC CN frequencies according to regenerating myofibers (**B**) and perimysial fibrosis (**C**). Heatmap p values derive from univariable linear regression of CN frequency on each feature; binary variables in B–C were tested with Wilcoxon rank-sum tests. Boxes show median and interquartile range. MuSCs: muscle stem cells; CN: cellular neighborhood; ECs: endothelial cells; ECM: extracellular matrix; HLA-DR: human leukocyte antigen-DR. Heatmap color represents −log10(p), not the direction or magnitude of association. Displayed p values are exploratory.

**Supplementary figure S18. Spatial distribution of cell subsets relative to the collagen I deposition. A:** Representative collagen masks of patients with DM or IBM and controls. **B:** Boxplots showing the percentage of tissue area covered in collagen I in the different disease groups. Groups were compared with Kruskal–Wallis with Dunn post hoc test. **C:** Mean distance of each cell type to nearest collagen deposit. *: p < 0.05; **: p < 0.01. CO: non-IIM control; DM: dermatomyositis; IBM: inclusion body myositis; HLA-DR: human leukocyte antigen-DR; MuSC: muscle stem cell; FAPs: fibro-adipogenic progenitors; LECs: lymphatic endothelial cells; ECs: endothelial cells.

**Supplementary figure S19. Association of cell type abundance with collagen I expression and local collagen thickness around MuSCs in muscle biopsies of patients with DM or IBM and controls. A:** Each point represents the Spearman correlation (ρ) between a cluster’s frequency and the asinh-transformed mean collagen over all cells. Cluster frequencies were calculated per patient over all objects, including whole myofiber objects and myonuclei; myonuclear and undefined clusters are not displayed. Thin grey lines are 95% percentile bootstrap confidence intervals. Clusters are ordered by ρ. Solid points denote raw p < 0.05; faded points denote non-significant correlations. A positive ρ indicates that higher cell frequency is associated with higher collagen I signal. **B:** Boxplots showing local collagen thickness in different disease groups. MuSC subsets with at least one Dunn p < 0.05 are shown. Groups were compared with Kruskal–Wallis with Dunn post hoc test. Each point represents one patient. Boxes show the median and interquartile range. *: p < 0.05; **: p < 0.01. CO: non-IIM control; DM: dermatomyositis; IBM: inclusion body myositis; APCs: antigen-presenting cells; ECs: endothelial cells; MuSCs: muscle stem cells; LECs: lymphatic endothelial cells; FAPs: fibro-adipogenic progenitors; HLA-DR: human leukocyte antigen-DR.

## Supplemental Material

**Table S1:** Epidemiological and clinical features of the IIM donors.

| **Pat. ID** | **IIM** | **Site of biopsy** | **Sex** | **Age (years)** | **Clinical muscle atrophy** | **Proximal muscle weakness** | **Distal muscle weakness** | **Initial CK (U/L)** | **Extra-musc. involv.** | **Treatment at the time of biopsy** |
|---|---|---|---|---|---|---|---|---|---|---|
| **1** | DM* | M. quadriceps femoris | M | 47 | absent | N/A | absent | N/A | absent | none |
| **2** | DM | M. deltoideus | F | 39 | absent | rapidly progr., generalized | absent | N/A | absent | none |
| **3** | DM | M. vastus lateralis | M | 19 | absent | progr. (and exertional myalgia) | absent | >5,000 | absent | none |
| **4** | DM | M. deltoideus | M | 83 | absent | present | absent | N/A | absent | none |
| **5** | jDM | M. vastus medialis | F | 4 | absent | N/A | absent | Markedly elevated | absent | Corticosteroids |
| **6** | DM | M. biceps brachii | F | 72 | absent | N/A | absent | N/A | facial and hand erythema | none |
| **7** | DM | M. biceps brachii | F | 52 | absent | shoulder and leg weakness | absent | 90 | skin, ILD, Raynaud phenomenon, digital necrosis, esophageal dysmotility | Methylprednisolone and AZA |
| **8** | DM | M. vastus lateralis | F | 36 | absent | N/A | absent | 1,987 | skin rash, ILD | Corticosteroids |
| **9** | DM** | M. deltoideus | F | 43 | absent | immobilizing | absent | 10,400 | generalized rash, dyspnea, Raynaud phenomenon, elevated troponin T | Prednisolone 100 mg, IVIG 2 g/kg and MTX 15 mg |
| **10** | IBM | M. vastus lateralis | F | 63 | absent | Progressive gait instability, hip flexors (L > R) and neck flexors | left finger flexors | Slightly elevated | absent | none |
| **11** | IBM | M. vastus medialis | M | 62 | absent | of the lower extremities | of the upper extremities | 330 | absent | none |
| **12** | IBM | M. quadriceps femoris | M | 70 | atrophy of all limbs | absent | Progressive weakness of upper and lower extremities | N/A | absent | none |
| **13** | IBM | M. vastus lateralis | M | 67 | present | Progressive weakness of lower and upper extremities for 10 Y. | Progressive weakness for 10 Y. | 500-900 | absent | none |
| **14** | IBM | M. deltoideus | F | 70 | N/A | for 10 Y. | absent | N/A | absent | none |

DM: dermatomyositis; jDM: juvenile dermatomyositis; IBM: inclusion body myositis; ILD: interstitial lung disease; Extra-musc. involv.: extramuscular involvement; M: male; F: female; progr.: progressive; Y.: years; assoc.: association. AZA: azathioprine; IVIG: intravenous immunoglobulins; MTX: methotrexate. \* Paraneoplastic dermatomyositis in the context of lung carcinoma; \*\* Positive antinuclear antibodies (ANA 1:2560) and autoantibodies against Mi-2α and Mi-2β. Autoantibodies were not available in the other DM or IBM patients.

**Table S2:**
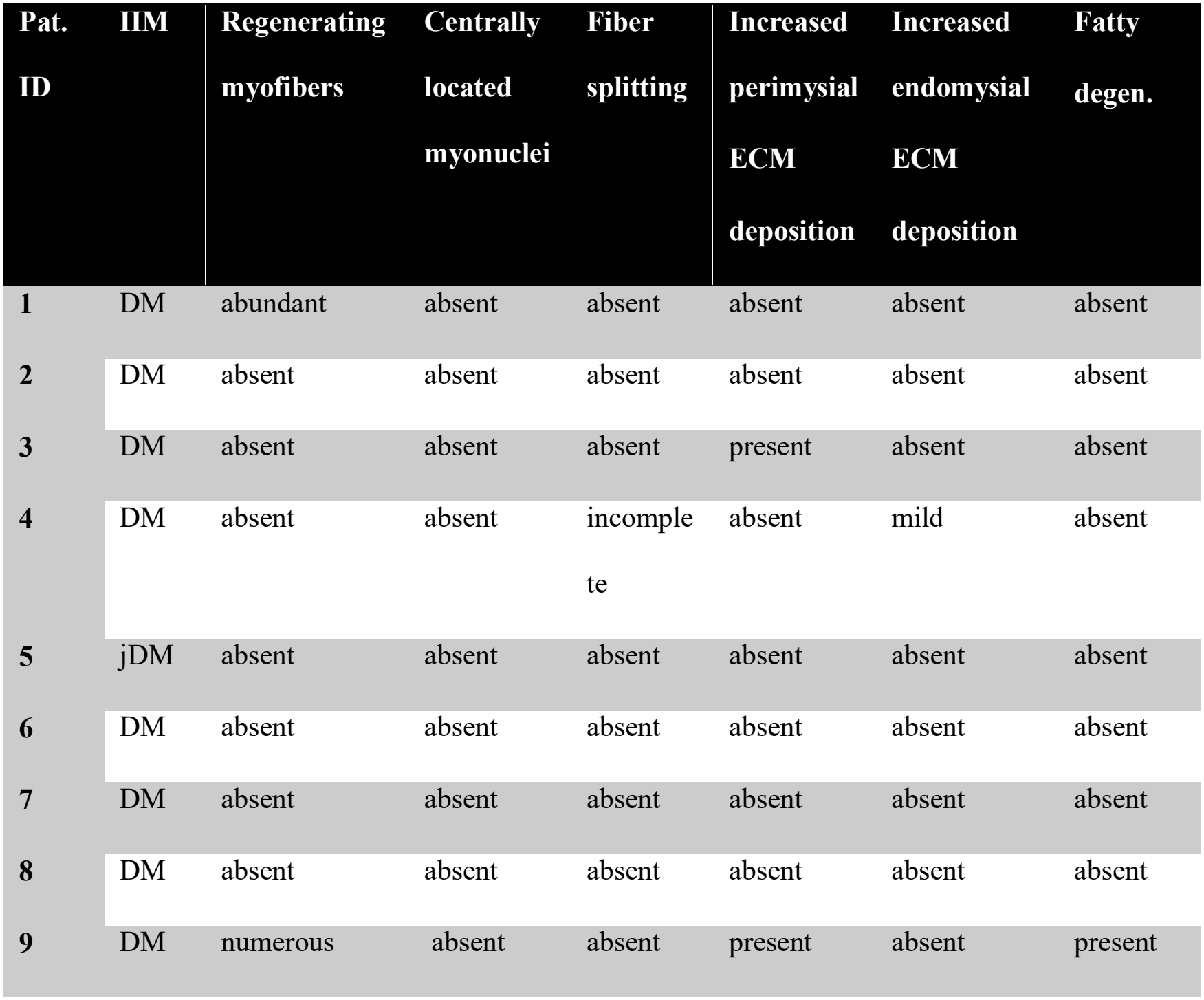
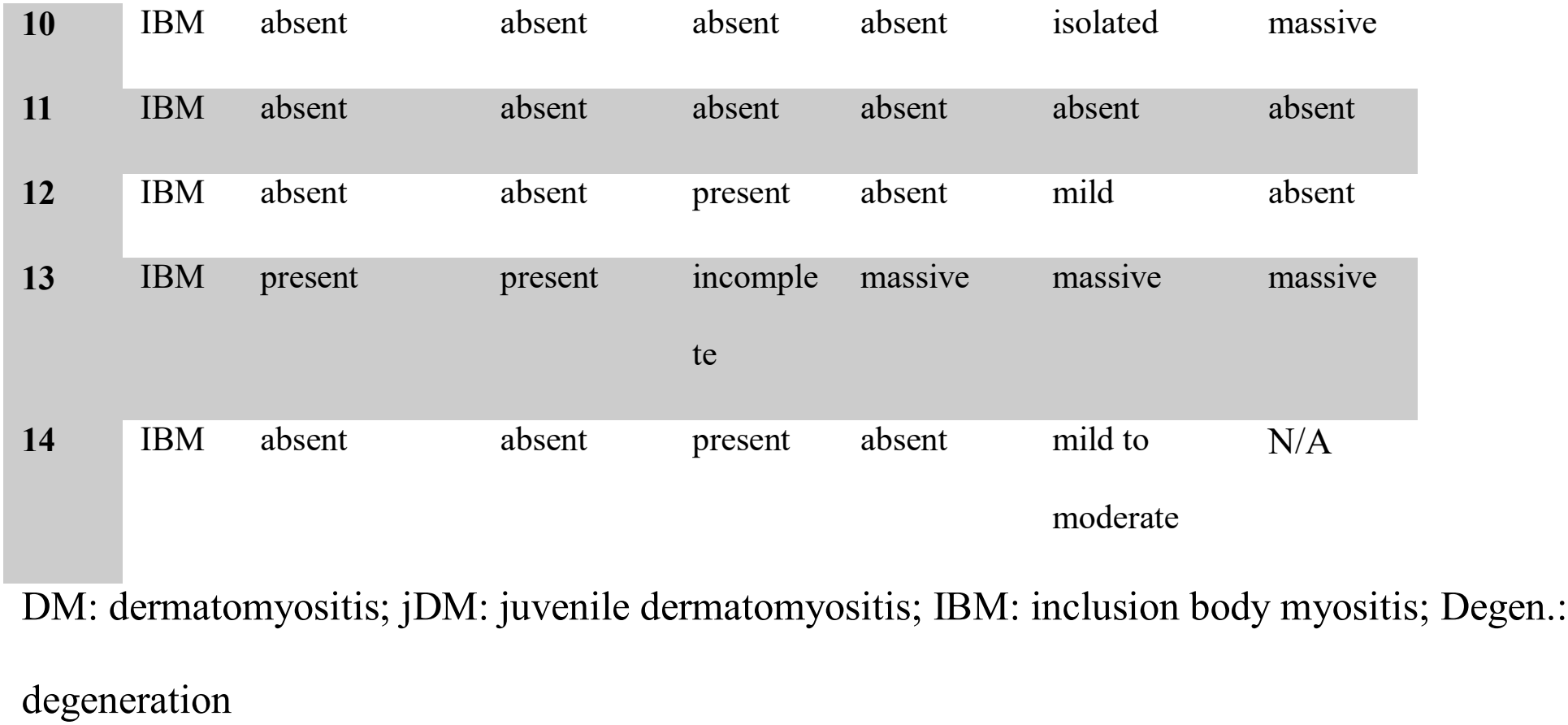
Histopathological characteristics of the IIM biopsies: muscle regeneration and fibrotic and adipose tissue remodeling.

| **Pat. ID** | **IIM** | **Regenerating myofibers** | **Centrally located myonuclei** | **Fiber splitting** | **Increased perimysial ECM deposition** | **Increased endomysial ECM deposition** | **Fatty degen.** |
|---|---|---|---|---|---|---|---|
| **1** | DM | abundant | absent | absent | absent | absent | absent |
| **2** | DM | absent | absent | absent | absent | absent | absent |
| **3** | DM | absent | absent | absent | present | absent | absent |
| **4** | DM | absent | absent | incomplete | absent | mild | absent |
| **5** | jDM | absent | absent | absent | absent | absent | absent |
| **6** | DM | absent | absent | absent | absent | absent | absent |
| **7** | DM | absent | absent | absent | absent | absent | absent |
| **8** | DM | absent | absent | absent | absent | absent | absent |
| **9** | DM | numerous | absent | absent | present | absent | present |
| **10** | IBM | absent | absent | absent | absent | isolated | massive |
| **11** | IBM | absent | absent | absent | absent | absent | absent |
| **12** | IBM | absent | absent | present | absent | mild | absent |
| **13** | IBM | present | present | incomplete | massive | massive | massive |
| **14** | IBM | absent | absent | present | absent | mild to moderate | N/A |

DM: dermatomyositis; jDM: juvenile dermatomyositis; IBM: inclusion body myositis; Degen.: degeneration

**Table S3:** Histopathological characteristics of the IIM biopsies: muscle fiber degeneration, necrosis, and atrophy.

| **Pat. ID** | **IIM** | **Degenerating or necrotic fibers** | **Myophagocytosis** | **Invasion of non-necrotic fibers** | **Rimmed vacuoles** | **Perifascicular atrophy** | **Fiber type and atrophy** |
|---|---|---|---|---|---|---|---|
| **1** | DM | Very numerous, acute necrosis | Present | Absent | Isolated vacuolar changes | Frequent | Marked type II predominance. Both types atrophic. |
| **2** | DM | Multiple suspected | N/A | Absent | Absent | Marked | Type I predominance. |
| **3** | DM | Numerous | Present | Absent | Absent | Frequent | Both types atrophic. |
| **4** | DM | Several | Present | Absent | Absent | Absent | Type I predominance, focal grouping. Both types atrophic. |
| **5** | jDM | A few suspected | N/A | Absent | Absent | Subtle | Several type II fibers partially or completely atrophic. |
| **6** | DM | N/A | N/A | Absent | Absent | Present | Type I predominance. Mainly type II atrophy. |
| **7** | DM | Isolated, suspected | N/A | Absent | Absent | Present | Both types atrophic. One atrophic fascicle almost entirely type I. |
| **8** | DM | Isolated | N/A | Absent | Absent | Present | Both types affected by perifascicular atrophy. |
| **9** | DM | Marked necrosis, few fresh lesions | Advanced in most necrotic fibers | Absent | Absent | Predominant pattern | Types I and II distinguishable on NADH-TR. |
| **10** | IBM | Very numerous | Present | Absent | Present in several fibers | Absent | Both types atrophic. |
| **11** | IBM | Isolated | N/A | Absent | Present in isolated fibers | Absent | Type II predominance. Both types atrophic. |
| **12** | IBM | Isolated | Present | N/A | Present in several fibers | Absent | ≈80% type I. Both types atrophic. |
| **13** | IBM | Isolated | Present | Absent | ≥2 fibers in final assessment. | Absent | Grouping and atrophy of both types. |
| **14** | IBM | Very numerous | Present | N/A | Rimmed and nonrimmed vacuoles in several fibers | Absent | Nearly 90% type I. Both types atrophic. |

DM: dermatomyositis; jDM: juvenile dermatomyositis; IBM: inclusion body myositis; The table describes degeneration unless necrosis is specified. N/A indicates an undocumented finding.

**Table S4:**
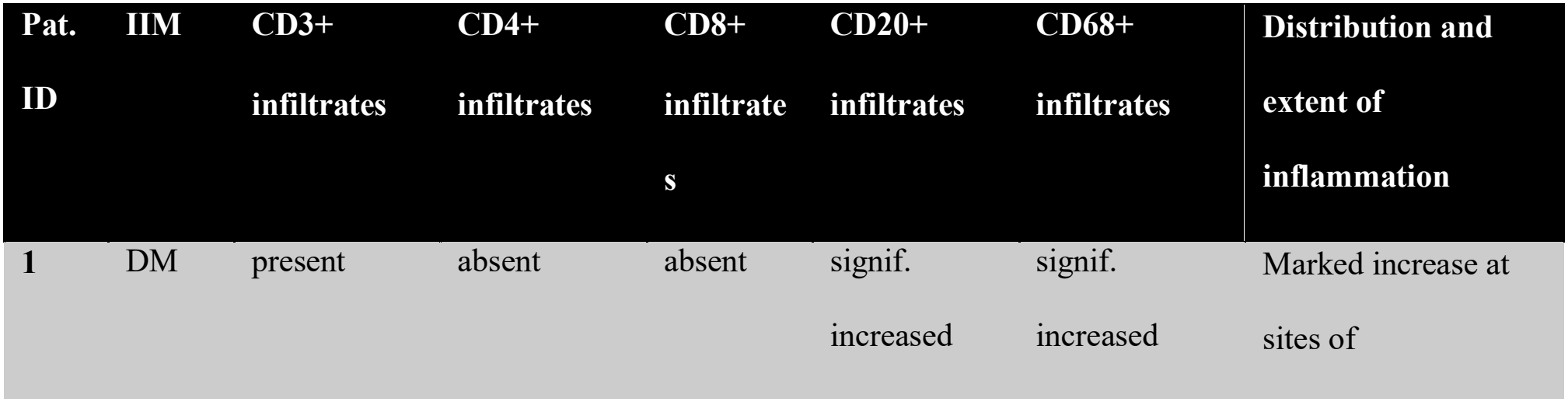
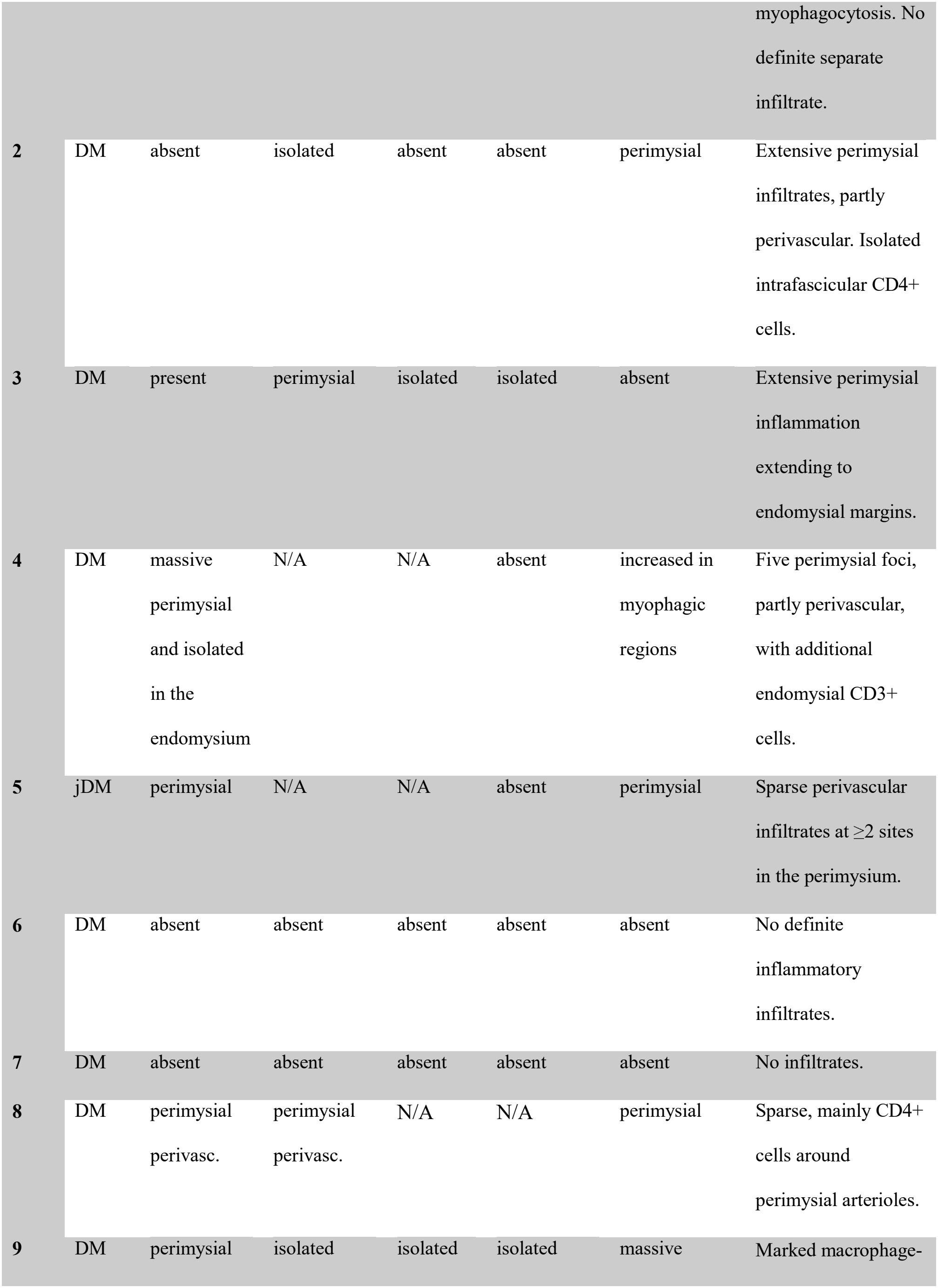
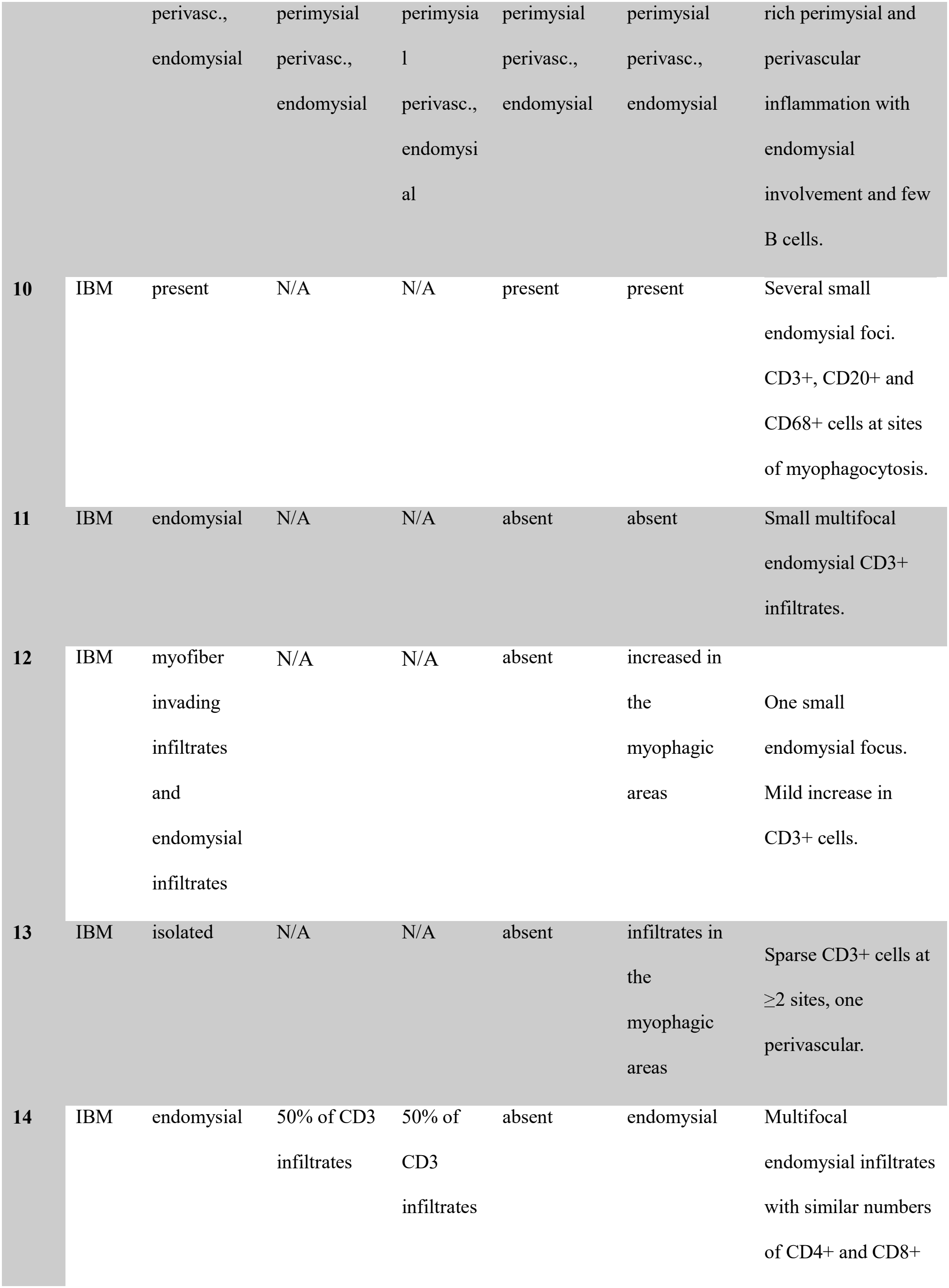
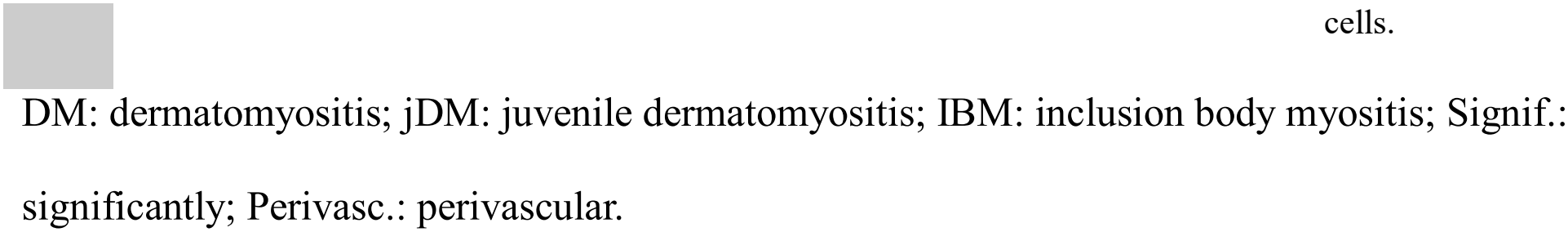
Immunohistopathological characteristics of the IIM biopsies.

| **Pat. ID** | **IIM** | **CD3+ infiltrates** | **CD4+ infiltrates** | **CD8+ infiltrates** | **CD20+ infiltrates** | **CD68+ infiltrates** | **Distribution and extent of inflammation** |
|---|---|---|---|---|---|---|---|
| **1** | DM | present | absent | absent | signif. increased | signif. increased | Marked increase at sites of myophagocytosis. No definite separate infiltrate. |
| **2** | DM | absent | isolated | absent | absent | perimysial | Extensive perimysial infiltrates, partly perivascular. Isolated intrafascicular CD4+ cells. |
| **3** | DM | present | perimysial | isolated | isolated | absent | Extensive perimysial inflammation extending to endomysial margins. |
| **4** | DM | massive perimysial and isolated in the endomysium | N/A | N/A | absent | increased in myophagic regions | Five perimysial foci, partly perivascular, with additional endomysial CD3+ cells. |
| **5** | jDM | perimysial | N/A | N/A | absent | perimysial | Sparse perivascular infiltrates at ≥2 sites in the perimysium. |
| **6** | DM | absent | absent | absent | absent | absent | No definite inflammatory infiltrates. |
| **7** | DM | absent | absent | absent | absent | absent | No infiltrates. |
| **8** | DM | perimysial perivasc. | perimysial perivasc. | N/A | N/A | perimysial | Sparse, mainly CD4+ cells around perimysial arterioles. |
| **9** | DM | perimysial perivasc., endomysial | isolated perimysial perivasc., endomysial | isolated perimysial perivasc., endomysial | isolated perimysial perivasc., endomysial | massive perimysial perivasc., endomysial | Marked macrophage-rich perimysial and perivascular inflammation with endomysial involvement and few B cells. |
| **10** | IBM | present | N/A | N/A | present | present | Several small endomysial foci. CD3+, CD20+ and CD68+ cells at sites of myophagocytosis. |
| **11** | IBM | endomysial | N/A | N/A | absent | absent | Small multifocal endomysial CD3+ infiltrates. |
| **12** | IBM | myofiber invading infiltrates and endomysial infiltrates | N/A | N/A | absent | increased in the myophagic areas | One small endomysial focus. Mild increase in CD3+ cells. |
| **13** | IBM | isolated | N/A | N/A | absent | infiltrates in the myophagic areas | Sparse CD3+ cells at ≥2 sites, one perivascular. |
| **14** | IBM | endomysial | 50% of CD3 infiltrates | 50% of CD3 infiltrates | absent | endomysial | Multifocal endomysial infiltrates with similar numbers of CD4+ and CD8+ cells. |

DM: dermatomyositis; jDM: juvenile dermatomyositis; IBM: inclusion body myositis; Signif.: significantly; Perivasc.: perivascular.

**Table S5:**
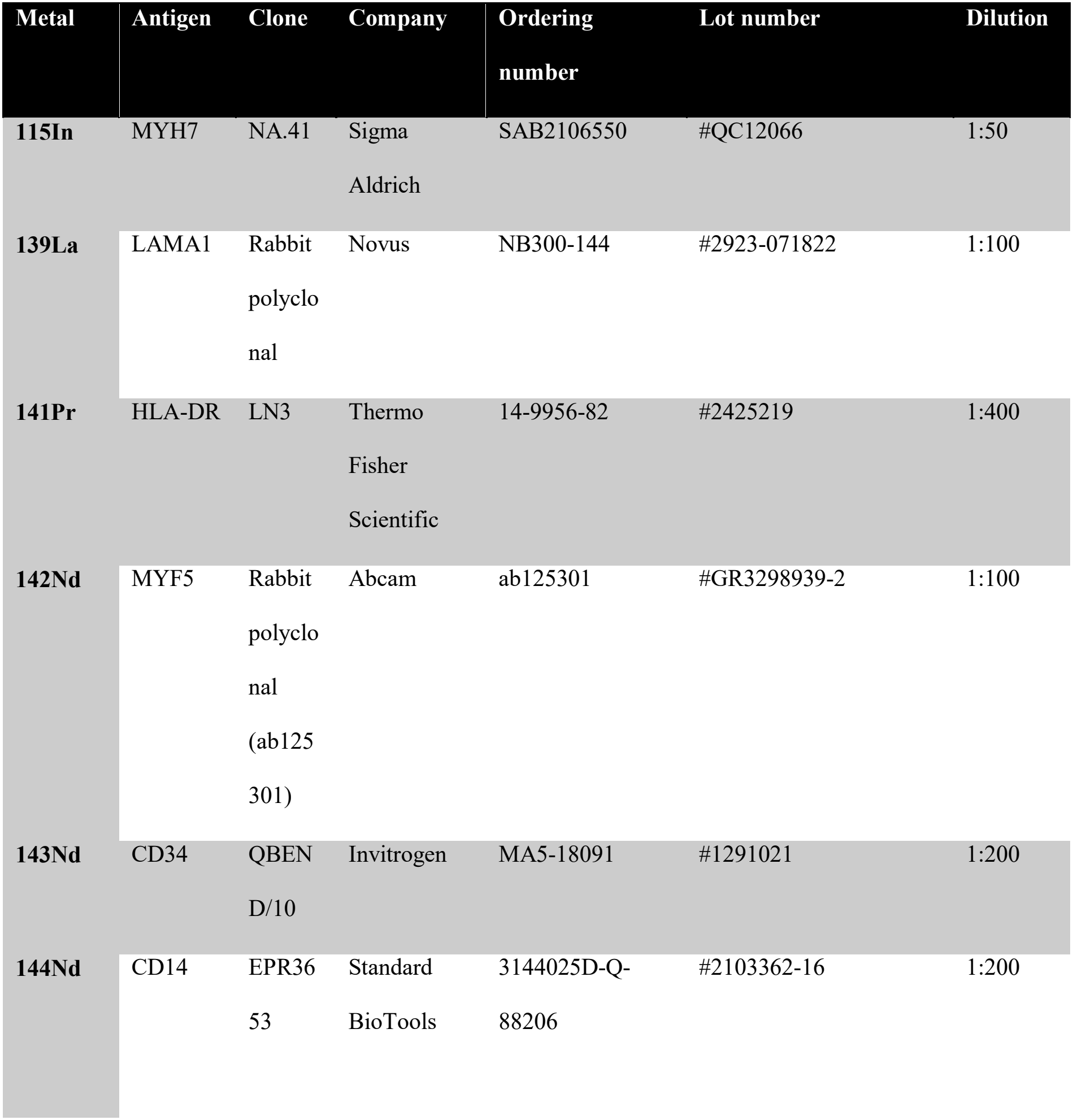
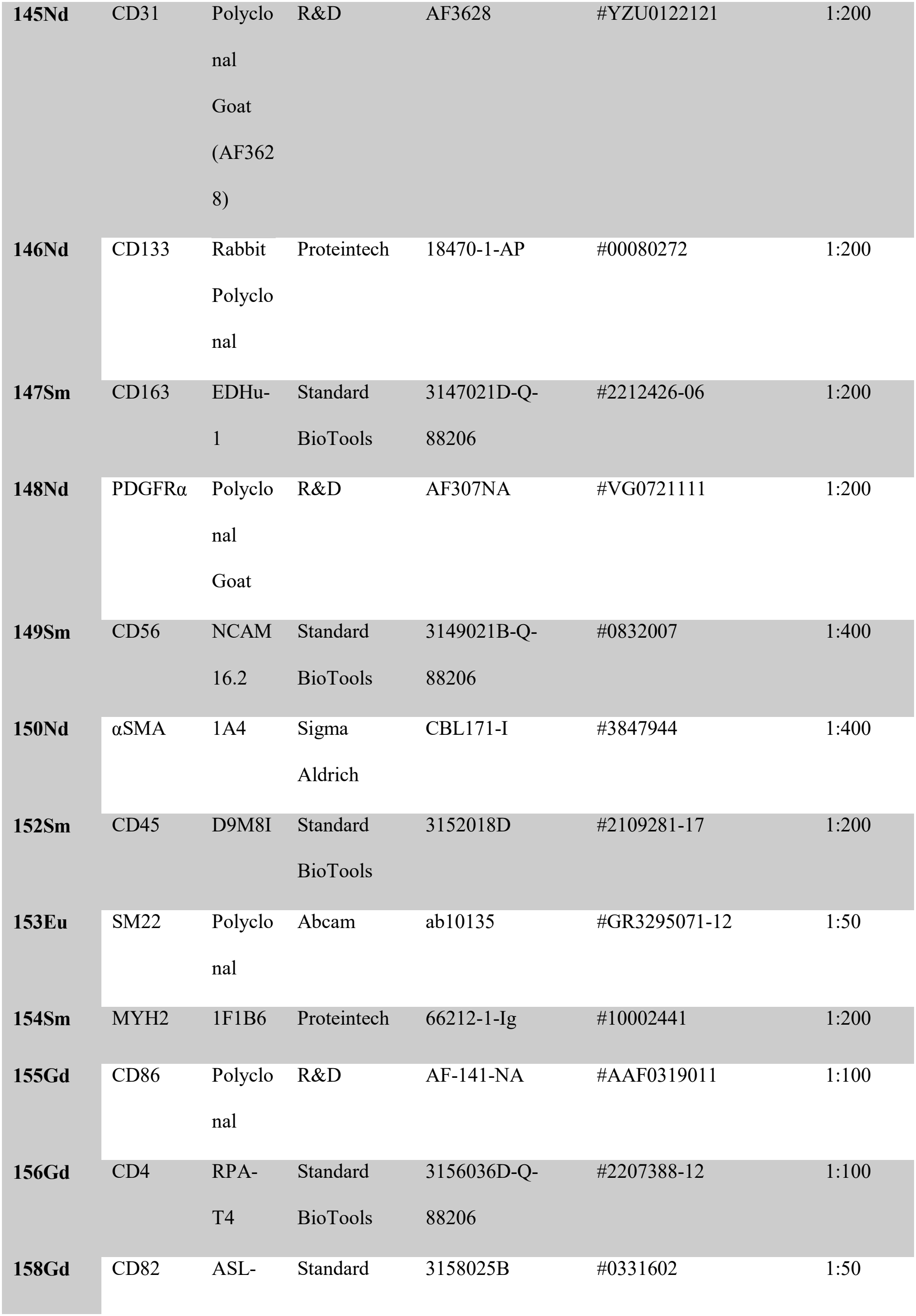
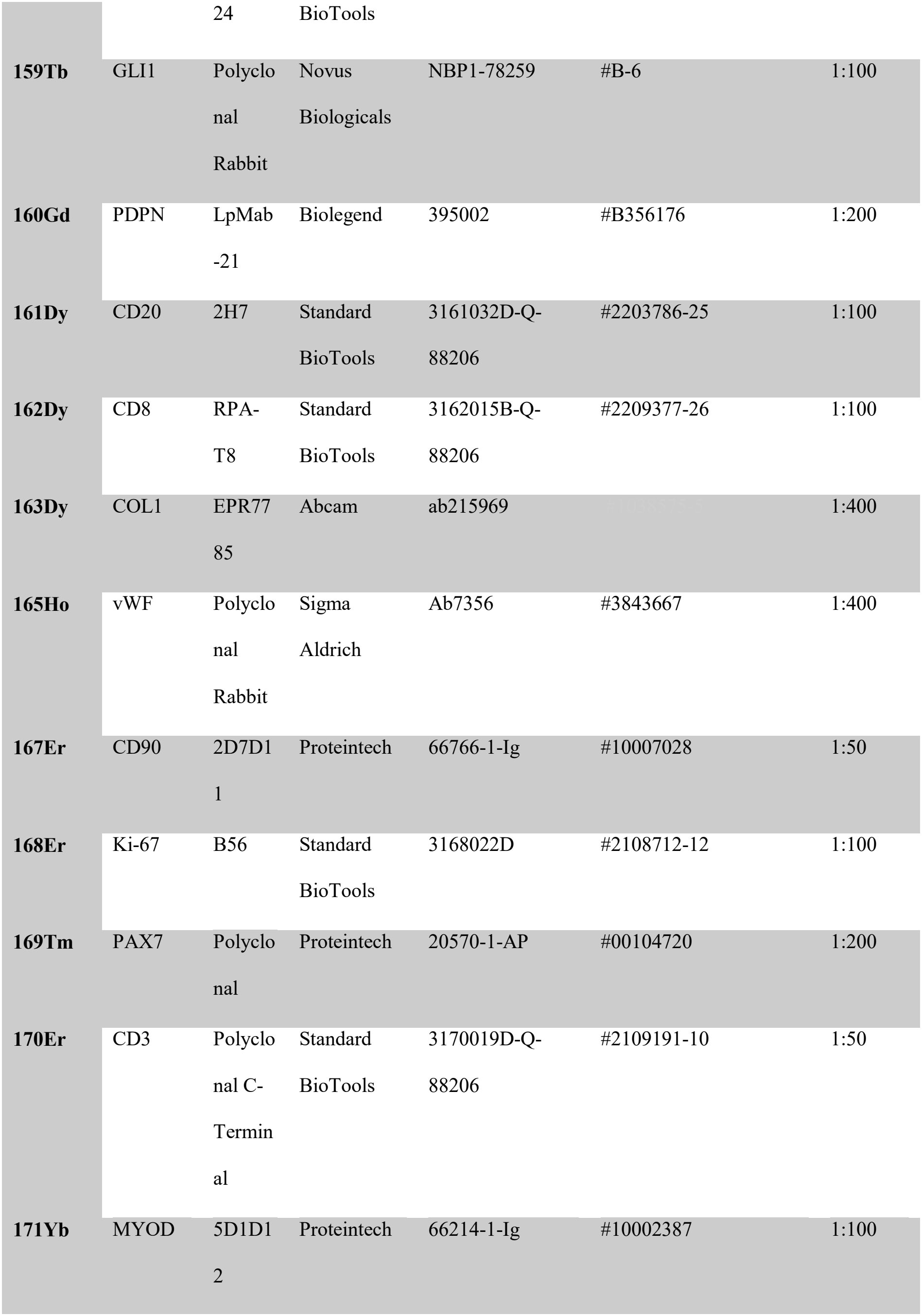
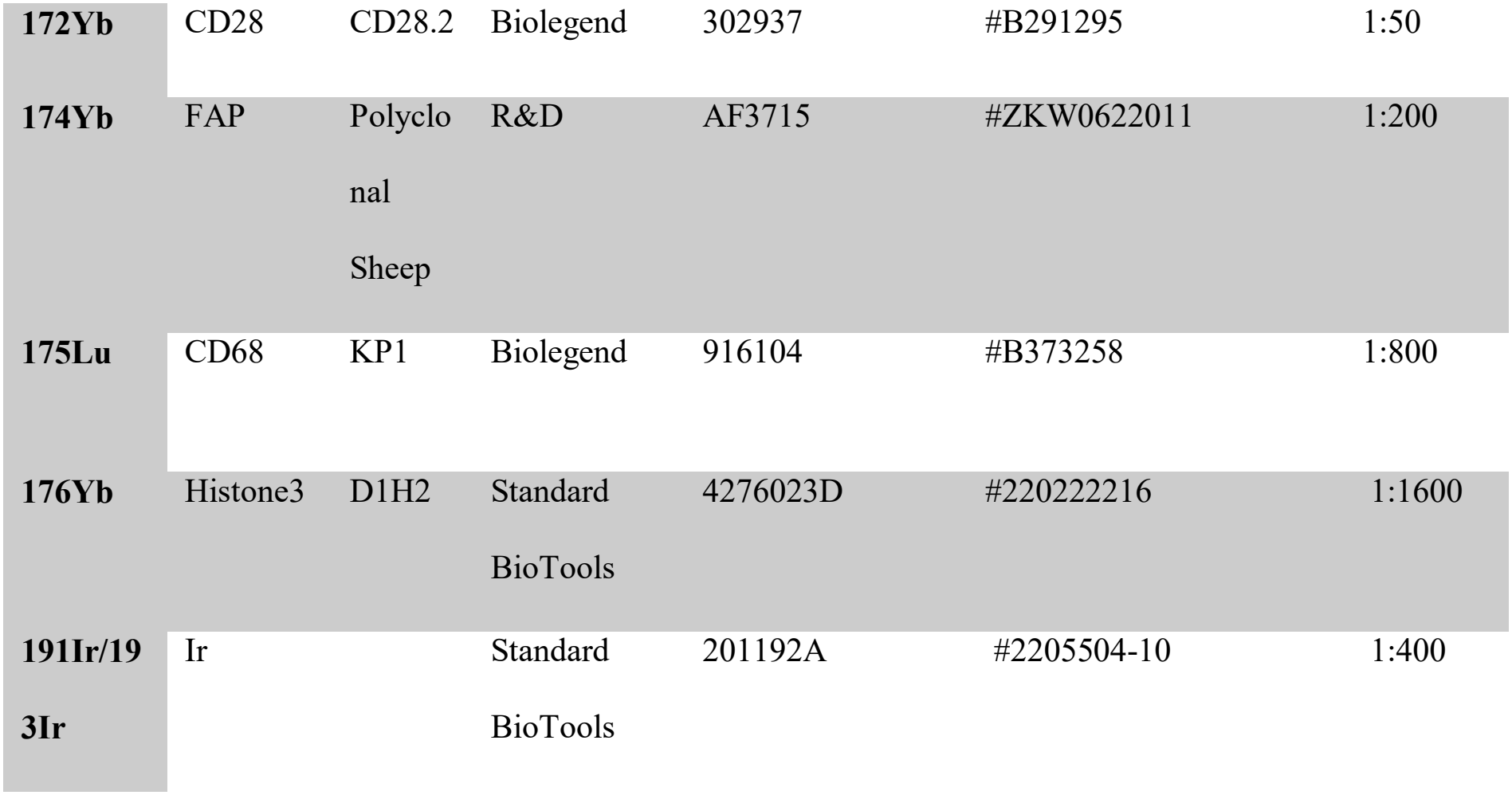
IMC antibody panel.

| **Metal** | **Antigen** | **Clone** | **Company** | **Ordering number** | **Lot number** | **Dilution** |
|---|---|---|---|---|---|---|
| **115In** | MYH7 | NA.41 | Sigma Aldrich | SAB2106550 | #QC12066 | 1:50 |
| **139La** | LAMA1 | Rabbit polyclonal | Novus | NB300-144 | #2923-071822 | 1:100 |
| **141Pr** | HLA-DR | LN3 | Thermo Fisher Scientific | 14-9956-82 | #2425219 | 1:400 |
| **142Nd** | MYF5 | Rabbit polyclonal (ab125301) | Abcam | ab125301 | #GR3298939-2 | 1:100 |
| **143Nd** | CD34 | QBEND/10 | Invitrogen | MA5-18091 | #1291021 | 1:200 |
| **144Nd** | CD14 | EPR3653 | Standard BioTools | 3144025D-Q-88206 | #2103362-16 | 1:200 |
| **145Nd** | CD31 | Polyclonal Goat (AF3628) | R&D | AF3628 | #YZU0122121 | 1:200 |
| **146Nd** | CD133 | Rabbit Polyclonal | Proteintech | 18470-1-AP | #00080272 | 1:200 |
| **147Sm** | CD163 | EDHu-1 | Standard BioTools | 3147021D-Q-88206 | #2212426-06 | 1:200 |
| **148Nd** | PDGFRα | Polyclonal Goat | R&D | AF307NA | #VG0721111 | 1:200 |
| **149Sm** | CD56 | NCAM16.2 | Standard BioTools | 3149021B-Q-88206 | #0832007 | 1:400 |
| **150Nd** | αSMA | 1A4 | Sigma Aldrich | CBL171-I | #3847944 | 1:400 |
| **152Sm** | CD45 | D9M8I | Standard BioTools | 3152018D | #2109281-17 | 1:200 |
| **153Eu** | SM22 | Polyclonal | Abcam | ab10135 | #GR3295071-12 | 1:50 |
| **154Sm** | MYH2 | 1F1B6 | Proteintech | 66212-1-Ig | #10002441 | 1:200 |
| **155Gd** | CD86 | Polyclonal | R&D | AF-141-NA | #AAF0319011 | 1:100 |
| **156Gd** | CD4 | RPA-T4 | Standard BioTools | 3156036D-Q-88206 | #2207388-12 | 1:100 |
| **158Gd** | CD82 | ASL-24 | Standard BioTools | 3158025B | #0331602 | 1:50 |
| **159Tb** | GLI1 | Polyclonal Rabbit | Novus Biologicals | NBP1-78259 | #B-6 | 1:100 |
| **160Gd** | PDPN | LpMab-21 | Biolegend | 395002 | #B356176 | 1:200 |
| **161Dy** | CD20 | 2H7 | Standard BioTools | 3161032D-Q-88206 | #2203786-25 | 1:100 |
| **162Dy** | CD8 | RPA-T8 | Standard BioTools | 3162015B-Q-88206 | #2209377-26 | 1:100 |
| **163Dy** | COL1 | EPR7785 | Abcam | ab215969 | [illegible] | 1:400 |
| **165Ho** | vWF | Polyclonal Rabbit | Sigma Aldrich | Ab7356 | #3843667 | 1:400 |
| **167Er** | CD90 | 2D7D11 | Proteintech | 66766-1-Ig | #10007028 | 1:50 |
| **168Er** | Ki-67 | B56 | Standard BioTools | 3168022D | #2108712-12 | 1:100 |
| **169Tm** | PAX7 | Polyclonal | Proteintech | 20570-1-AP | #00104720 | 1:200 |
| **170Er** | CD3 | Polyclonal C-Terminal | Standard BioTools | 3170019D-Q-88206 | #2109191-10 | 1:50 |
| **171Yb** | MYOD | 5D1D12 | Proteintech | 66214-1-Ig | #10002387 | 1:100 |
| **172Yb** | CD28 | CD28.2 | Biolegend | 302937 | #B291295 | 1:50 |
| **174Yb** | FAP | Polyclonal Sheep | R&D | AF3715 | #ZKW0622011 | 1:200 |
| **175Lu** | CD68 | KP1 | Biolegend | 916104 | #B373258 | 1:800 |
| **176Yb** | Histone3 | D1H2 | Standard BioTools | 4276023D | #220222216 | 1:1600 |
| **191Ir/193Ir** | Ir |  | Standard BioTools | 201192A | #2205504-10 | 1:400 |

