## Supplementary figures for "Spatial proteomics identifies distinct muscle stem cell niches and altered cellular spatial associations in dermatomyositis and inclusion body myositis"

**A**

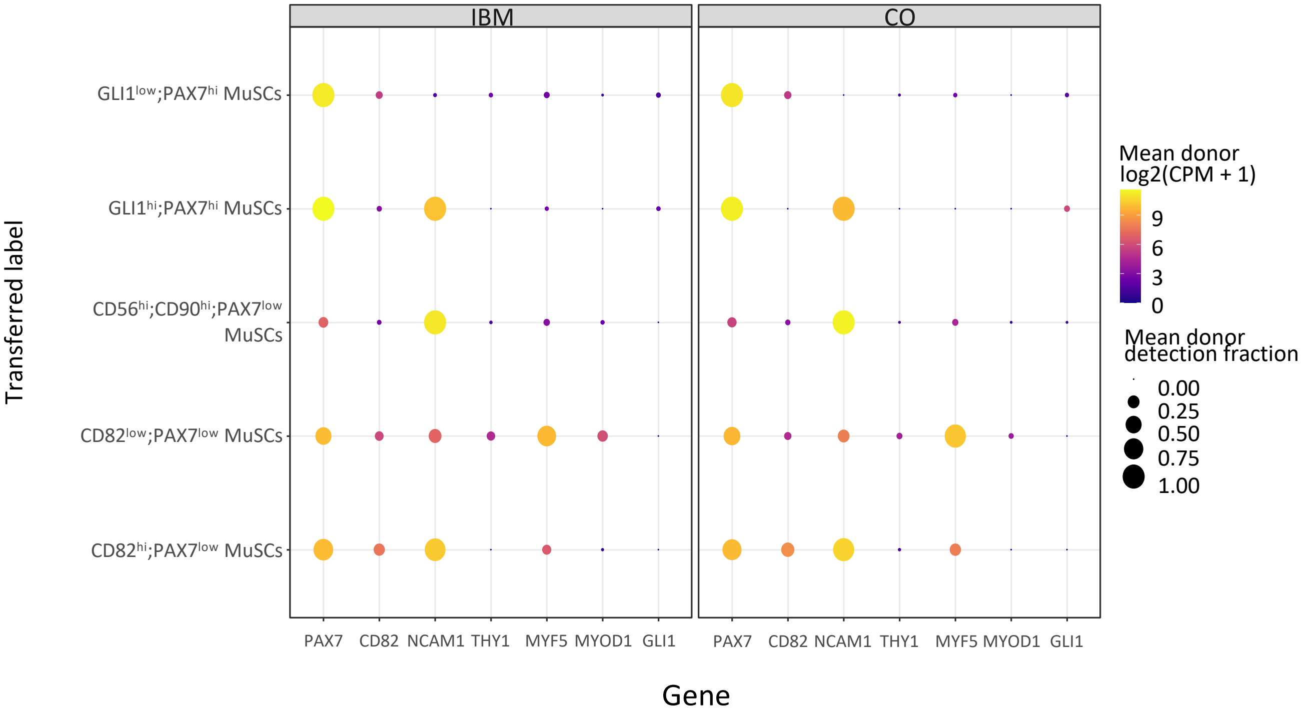


IBM
CO
Transferred label
$GLI1^{low};PAX7^{hi}$ MuSCs
$GLI1^{hi};PAX7^{hi}$ MuSCs
$CD56^{hi};CD90^{hi};PAX7^{low}$ MuSCs
$CD82^{low};PAX7^{low}$ MuSCs
$CD82^{hi};PAX7^{low}$ MuSCs
PAX7 CD82 NCAM1 THY1 MYF5 MYOD1 GLI1
PAX7 CD82 NCAM1 THY1 MYF5 MYOD1 GLI1
Gene
Mean donor log2(CPM + 1)
9
6
3
0
Mean donor detection fraction
0.00
0.25
0.50
0.75
1.00


**B**

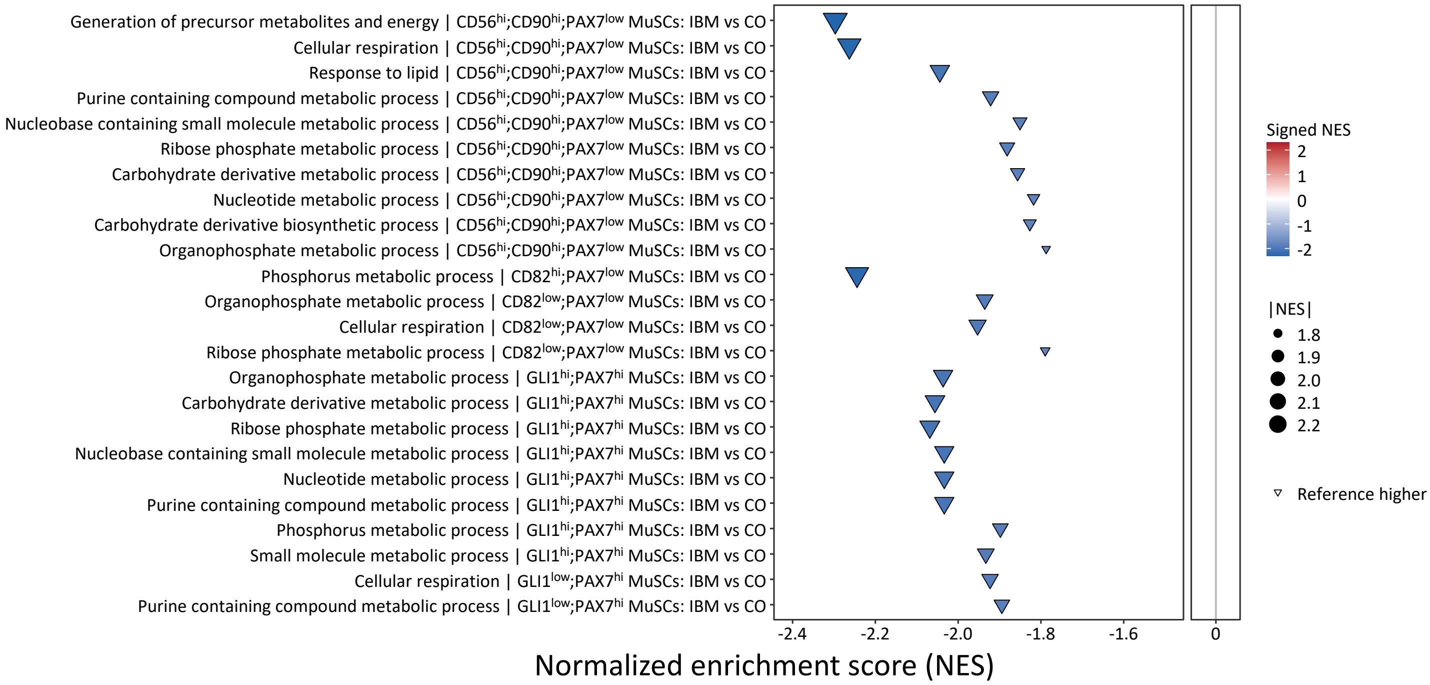


Generation of precursor metabolites and energy | $CD56^{hi};CD90^{hi};PAX7^{low}$ MuSCs: IBM vs CO
Cellular respiration | $CD56^{hi};CD90^{hi};PAX7^{low}$ MuSCs: IBM vs CO
Response to lipid | $CD56^{hi};CD90^{hi};PAX7^{low}$ MuSCs: IBM vs CO
Purine containing compound metabolic process | $CD56^{hi};CD90^{hi};PAX7^{low}$ MuSCs: IBM vs CO
Nucleobase containing small molecule metabolic process | $CD56^{hi};CD90^{hi};PAX7^{low}$ MuSCs: IBM vs CO
Ribose phosphate metabolic process | $CD56^{hi};CD90^{hi};PAX7^{low}$ MuSCs: IBM vs CO
Carbohydrate derivative metabolic process | $CD56^{hi};CD90^{hi};PAX7^{low}$ MuSCs: IBM vs CO
Nucleotide metabolic process | $CD56^{hi};CD90^{hi};PAX7^{low}$ MuSCs: IBM vs CO
Carbohydrate derivative biosynthetic process | $CD56^{hi};CD90^{hi};PAX7^{low}$ MuSCs: IBM vs CO
Organophosphate metabolic process | $CD56^{hi};CD90^{hi};PAX7^{low}$ MuSCs: IBM vs CO
Phosphorus metabolic process | $CD82^{hi};PAX7^{low}$ MuSCs: IBM vs CO
Organophosphate metabolic process | $CD82^{low};PAX7^{low}$ MuSCs: IBM vs CO
Cellular respiration | $CD82^{low};PAX7^{low}$ MuSCs: IBM vs CO
Ribose phosphate metabolic process | $CD82^{low};PAX7^{low}$ MuSCs: IBM vs CO
Organophosphate metabolic process | $GLI1^{hi};PAX7^{hi}$ MuSCs: IBM vs CO
Carbohydrate derivative metabolic process | $GLI1^{hi};PAX7^{hi}$ MuSCs: IBM vs CO
Ribose phosphate metabolic process | $GLI1^{hi};PAX7^{hi}$ MuSCs: IBM vs CO
Nucleobase containing small molecule metabolic process | $GLI1^{hi};PAX7^{hi}$ MuSCs: IBM vs CO
Nucleotide metabolic process | $GLI1^{hi};PAX7^{hi}$ MuSCs: IBM vs CO
Purine containing compound metabolic process | $GLI1^{hi};PAX7^{hi}$ MuSCs: IBM vs CO
Phosphorus metabolic process | $GLI1^{hi};PAX7^{hi}$ MuSCs: IBM vs CO
Small molecule metabolic process | $GLI1^{hi};PAX7^{hi}$ MuSCs: IBM vs CO
Cellular respiration | $GLI1^{low};PAX7^{hi}$ MuSCs: IBM vs CO
Purine containing compound metabolic process | $GLI1^{low};PAX7^{hi}$ MuSCs: IBM vs CO
-2.4 -2.2 -2.0 -1.8 -1.6 0
Normalized enrichment score (NES)
Signed NES
2
1
0
-1
-2
|NES|
1.8
1.9
2.0
2.1
2.2
Reference higher


**C**

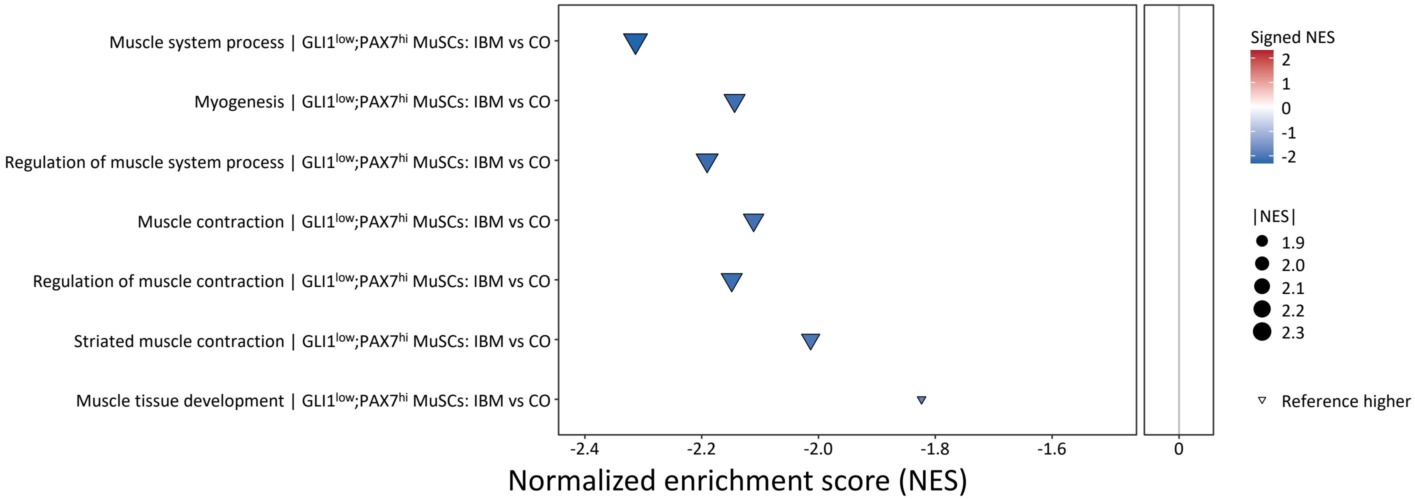


Muscle system process | $GLI1^{low};PAX7^{hi}$ MuSCs: IBM vs CO
Myogenesis | $GLI1^{low};PAX7^{hi}$ MuSCs: IBM vs CO
Regulation of muscle system process | $GLI1^{low};PAX7^{hi}$ MuSCs: IBM vs CO
Muscle contraction | $GLI1^{low};PAX7^{hi}$ MuSCs: IBM vs CO
Regulation of muscle contraction | $GLI1^{low};PAX7^{hi}$ MuSCs: IBM vs CO
Striated muscle contraction | $GLI1^{low};PAX7^{hi}$ MuSCs: IBM vs CO
Muscle tissue development | $GLI1^{low};PAX7^{hi}$ MuSCs: IBM vs CO
-2.4 -2.2 -2.0 -1.8 -1.6 0
Normalized enrichment score (NES)
Signed NES
2
1
0
-1
-2
|NES|
1.9
2.0
2.1
2.2
2.3
Reference higher

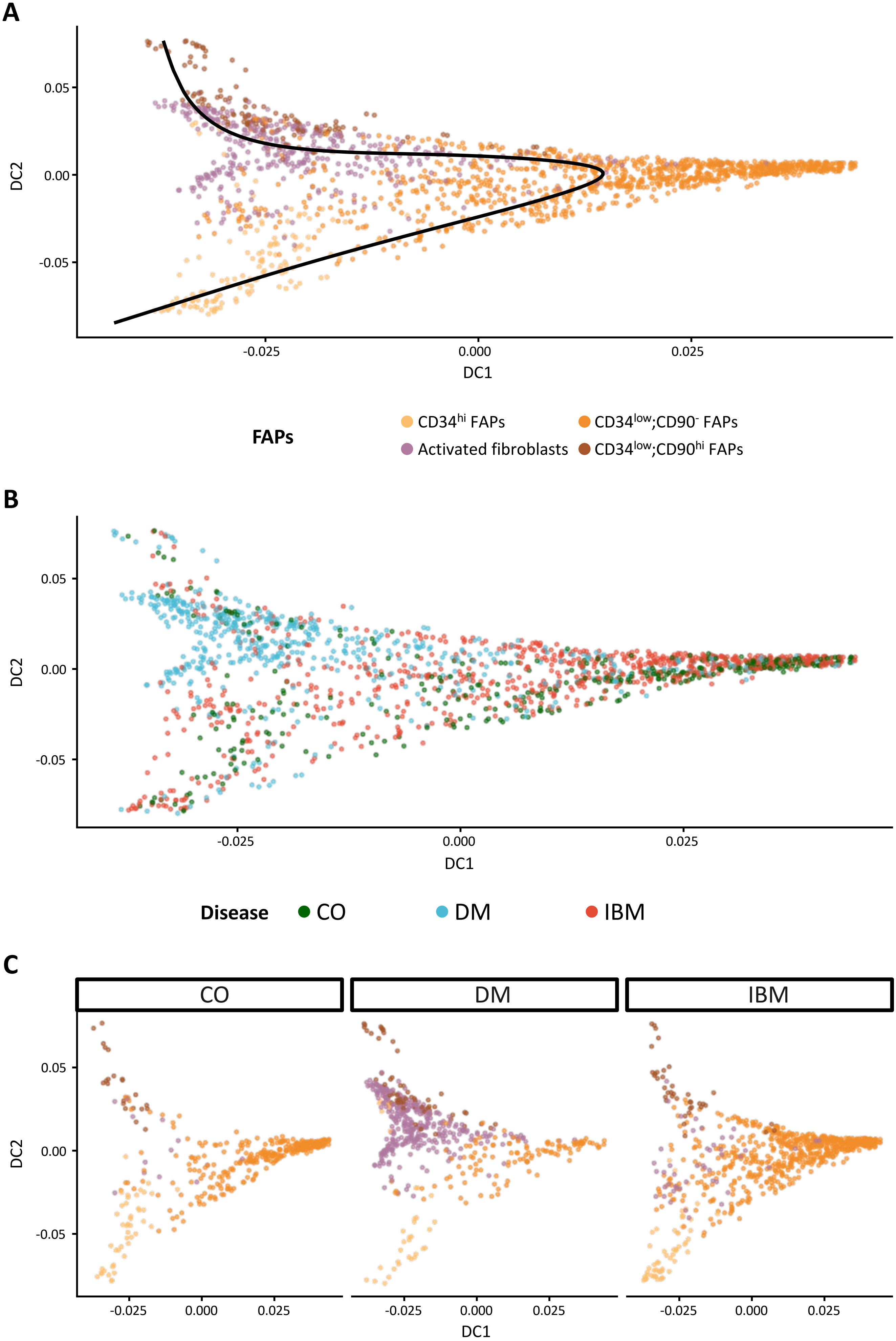

A
DC2
0.05
0.00
-0.05
-0.025
0.000
0.025
DC1
FAPs
$CD34^{hi}$ FAPs
Activated fibroblasts
$CD34^{low}$;$CD90^{-}$ FAPs
$CD34^{low}$;$CD90^{hi}$ FAPs
B
DC2
0.05
0.00
-0.05
-0.025
0.000
0.025
DC1
Disease
CO
DM
IBM
C
CO
DM
IBM
DC2
0.05
0.00
-0.05
-0.025
0.000
0.025
-0.025
0.000
0.025
-0.025
0.000
0.025
DC1

**A**

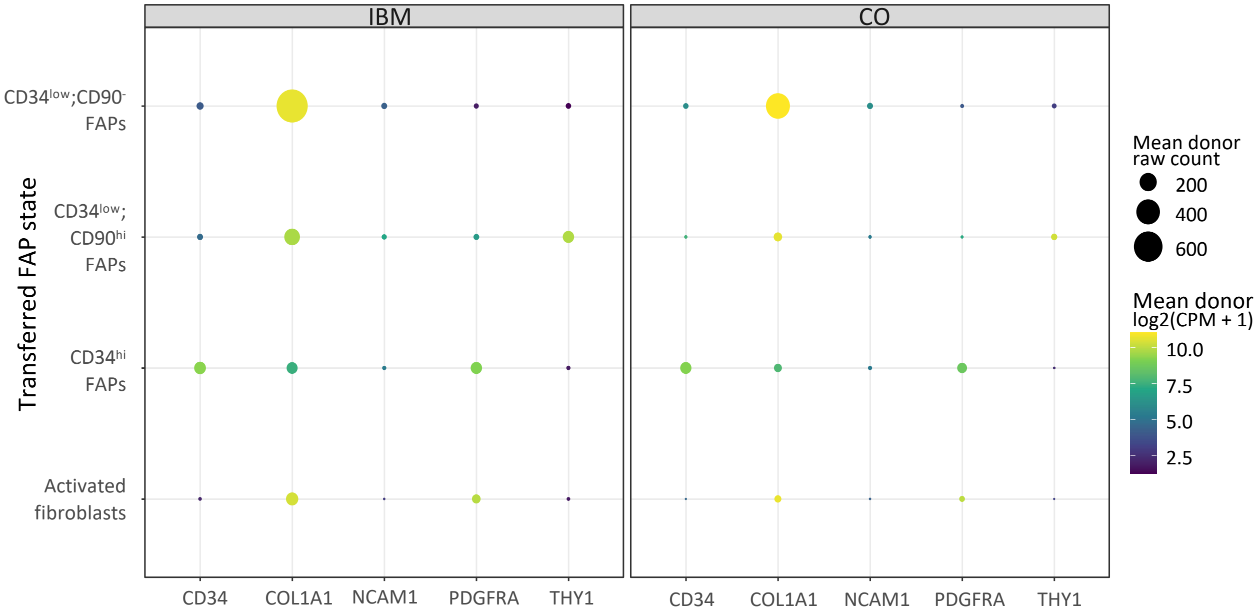

IBM
CO
Transferred FAP state
$CD34^{low};CD90^{-}$ FAPs
$CD34^{low};CD90^{hi}$ FAPs
$CD34^{hi}$ FAPs
Activated fibroblasts
CD34
COL1A1
NCAM1
PDGFRA
THY1
CD34
COL1A1
NCAM1
PDGFRA
THY1
Mean donor raw count
200
400
600
Mean donor log2(CPM + 1)
10.0
7.5
5.0
2.5


**B**

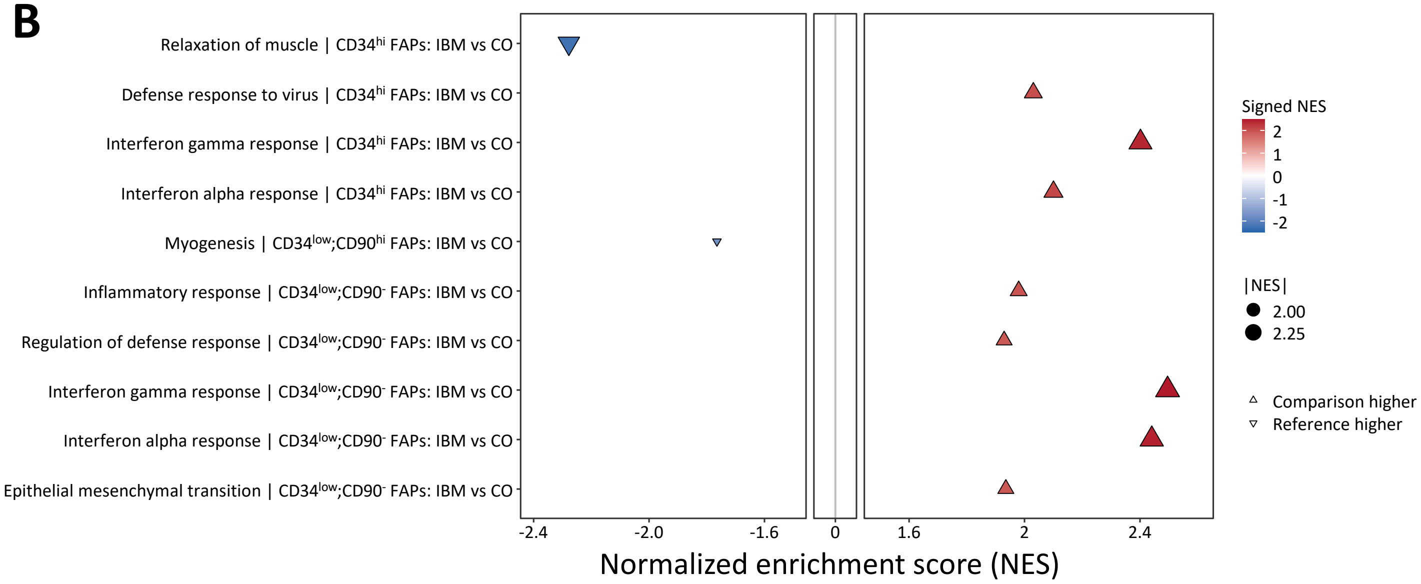

Relaxation of muscle | $CD34^{hi}$ FAPs: IBM vs CO
Defense response to virus | $CD34^{hi}$ FAPs: IBM vs CO
Interferon gamma response | $CD34^{hi}$ FAPs: IBM vs CO
Interferon alpha response | $CD34^{hi}$ FAPs: IBM vs CO
Myogenesis | $CD34^{low};CD90^{hi}$ FAPs: IBM vs CO
Inflammatory response | $CD34^{low};CD90^{-}$ FAPs: IBM vs CO
Regulation of defense response | $CD34^{low};CD90^{-}$ FAPs: IBM vs CO
Interferon gamma response | $CD34^{low};CD90^{-}$ FAPs: IBM vs CO
Interferon alpha response | $CD34^{low};CD90^{-}$ FAPs: IBM vs CO
Epithelial mesenchymal transition | $CD34^{low};CD90^{-}$ FAPs: IBM vs CO
-2.4
-2.0
-1.6
0
1.6
2
2.4
Normalized enrichment score (NES)
Signed NES
2
1
0
-1
-2
|NES|
2.00
2.25
Comparison higher
Reference higher


**C**

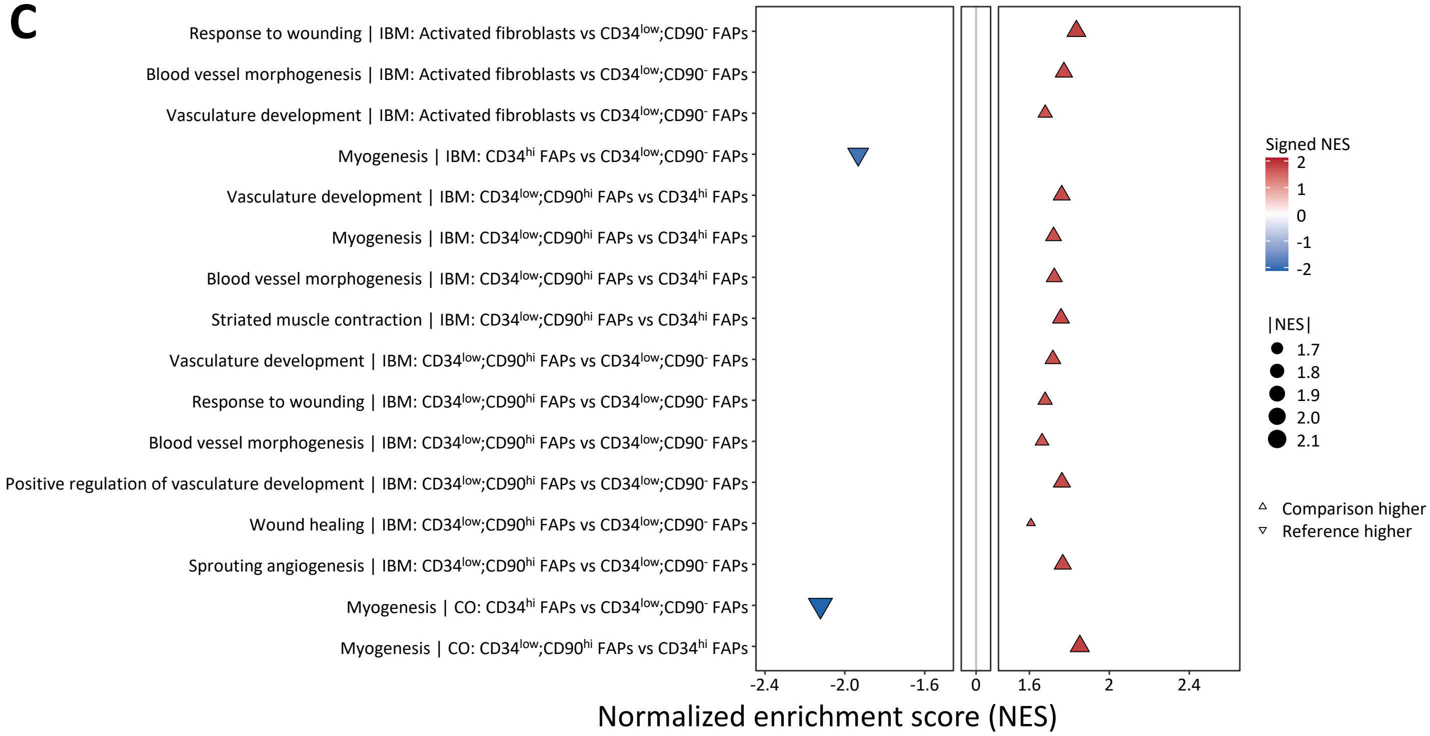

Response to wounding | IBM: Activated fibroblasts vs $CD34^{low};CD90^{-}$ FAPs
Blood vessel morphogenesis | IBM: Activated fibroblasts vs $CD34^{low};CD90^{-}$ FAPs
Vasculature development | IBM: Activated fibroblasts vs $CD34^{low};CD90^{-}$ FAPs
Myogenesis | IBM: $CD34^{hi}$ FAPs vs $CD34^{low};CD90^{-}$ FAPs
Vasculature development | IBM: $CD34^{low};CD90^{hi}$ FAPs vs $CD34^{hi}$ FAPs
Myogenesis | IBM: $CD34^{low};CD90^{hi}$ FAPs vs $CD34^{hi}$ FAPs
Blood vessel morphogenesis | IBM: $CD34^{low};CD90^{hi}$ FAPs vs $CD34^{hi}$ FAPs
Striated muscle contraction | IBM: $CD34^{low};CD90^{hi}$ FAPs vs $CD34^{hi}$ FAPs
Vasculature development | IBM: $CD34^{low};CD90^{hi}$ FAPs vs $CD34^{low};CD90^{-}$ FAPs
Response to wounding | IBM: $CD34^{low};CD90^{hi}$ FAPs vs $CD34^{low};CD90^{-}$ FAPs
Blood vessel morphogenesis | IBM: $CD34^{low};CD90^{hi}$ FAPs vs $CD34^{low};CD90^{-}$ FAPs
Positive regulation of vasculature development | IBM: $CD34^{low};CD90^{hi}$ FAPs vs $CD34^{low};CD90^{-}$ FAPs
Wound healing | IBM: $CD34^{low};CD90^{hi}$ FAPs vs $CD34^{low};CD90^{-}$ FAPs
Sprouting angiogenesis | IBM: $CD34^{low};CD90^{hi}$ FAPs vs $CD34^{low};CD90^{-}$ FAPs
Myogenesis | CO: $CD34^{hi}$ FAPs vs $CD34^{low};CD90^{-}$ FAPs
Myogenesis | CO: $CD34^{low};CD90^{hi}$ FAPs vs $CD34^{hi}$ FAPs
-2.4
-2.0
-1.6
0
1.6
2
2.4
Normalized enrichment score (NES)
Signed NES
2
1
0
-1
-2
|NES|
1.7
1.8
1.9
2.0
2.1
Comparison higher
Reference higher

**A**

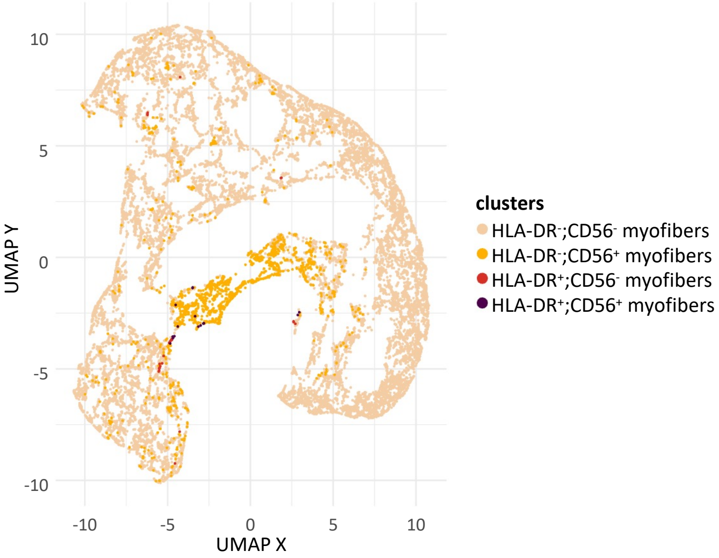

UMAP Y
10
5
0
-5
-10
-10
-5
0
5
10
UMAP X
clusters
HLA-DR$^-$;CD56$^-$ myofibers
HLA-DR$^-$;CD56$^+$ myofibers
HLA-DR$^+$;CD56$^-$ myofibers
HLA-DR$^+$;CD56$^+$ myofibers


**B**

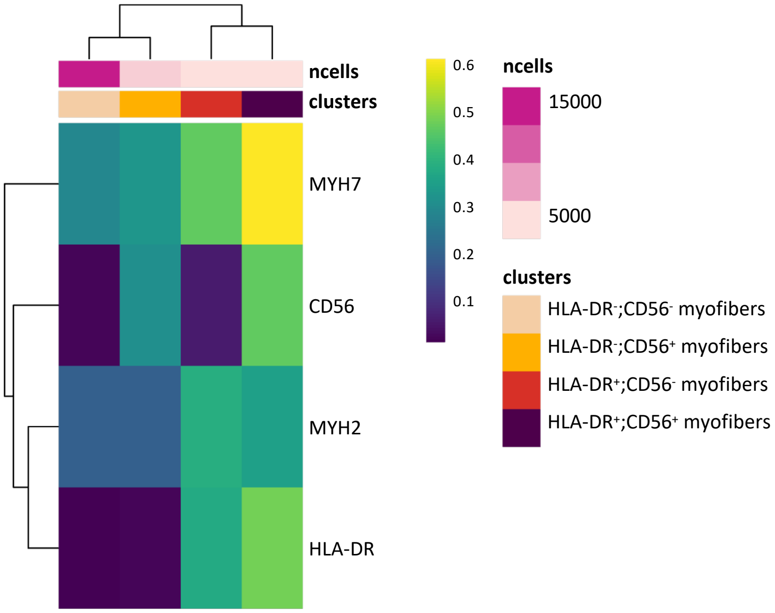

ncells
clusters
MYH7
CD56
MYH2
HLA-DR
0.6
0.5
0.4
0.3
0.2
0.1
ncells
15000
5000
clusters
HLA-DR$^-$;CD56$^-$ myofibers
HLA-DR$^-$;CD56$^+$ myofibers
HLA-DR$^+$;CD56$^-$ myofibers
HLA-DR$^+$;CD56$^+$ myofibers


**C**

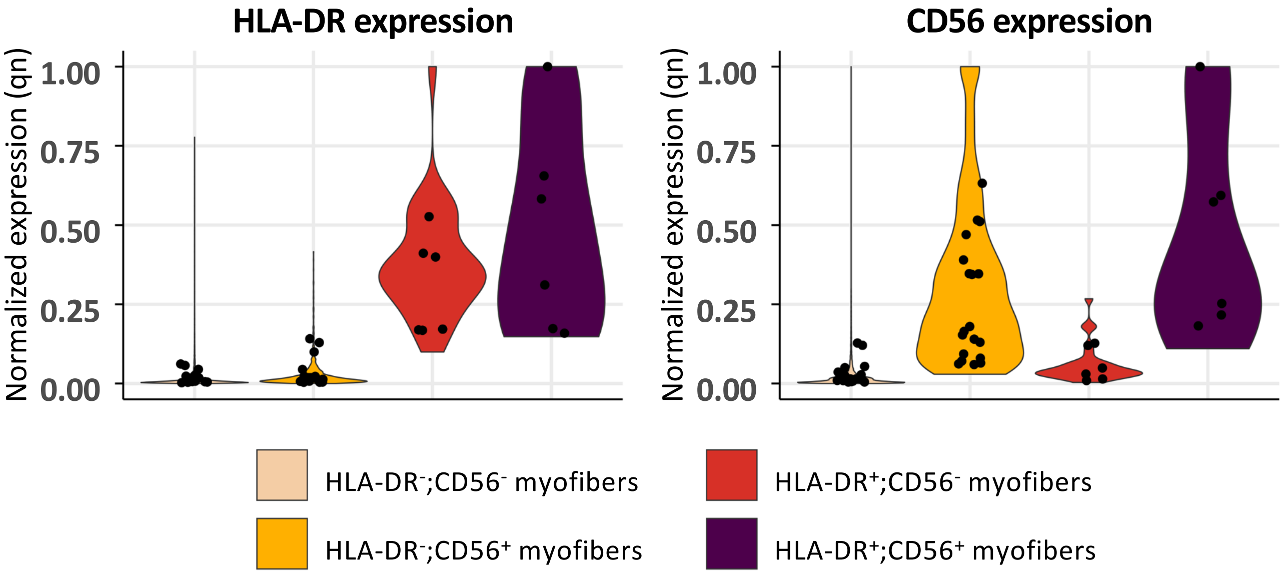

HLA-DR expression
Normalized expression (qn)
1.00
0.75
0.50
0.25
0.00
CD56 expression
Normalized expression (qn)
1.00
0.75
0.50
0.25
0.00
HLA-DR$^-$;CD56$^-$ myofibers
HLA-DR$^-$;CD56$^+$ myofibers
HLA-DR$^+$;CD56$^-$ myofibers
HLA-DR$^+$;CD56$^+$ myofibers

**A**

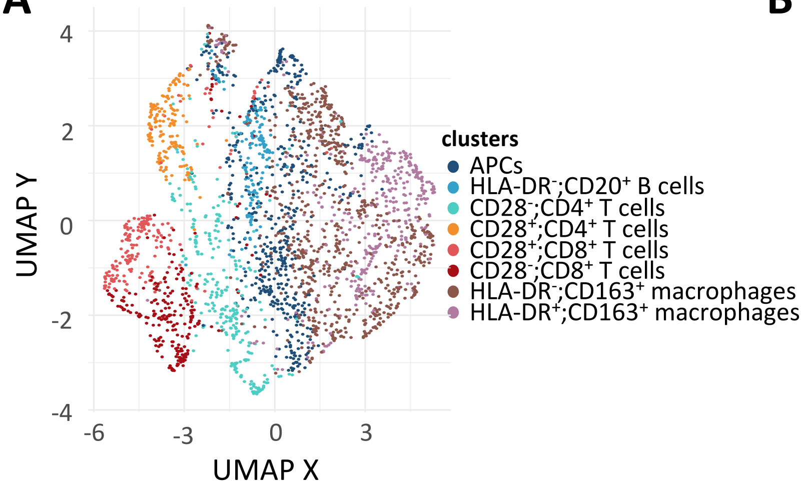

UMAP Y
4
2
0
-2
-4
-6
-3
0
3
UMAP X
clusters
APCs
HLA-DR$^-$;CD20$^+$ B cells
CD28$^-$;CD4$^+$ T cells
CD28$^+$;CD4$^+$ T cells
CD28$^+$;CD8$^+$ T cells
CD28$^-$;CD8$^+$ T cells
HLA-DR$^-$;CD163$^+$ macrophages
HLA-DR$^+$;CD163$^+$ macrophages


**B**

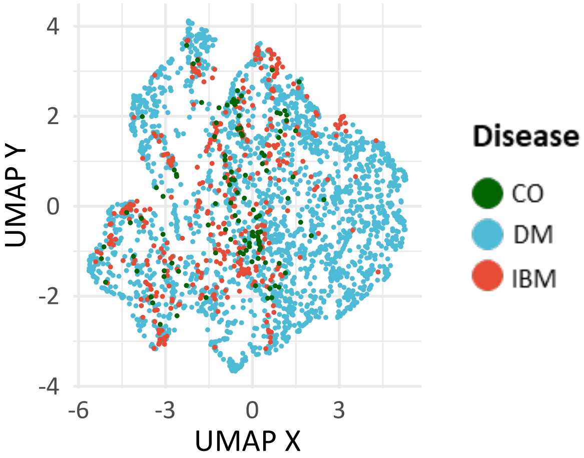

UMAP Y
4
2
0
-2
-4
-6
-3
0
3
UMAP X
Disease
CO
DM
IBM


**C**

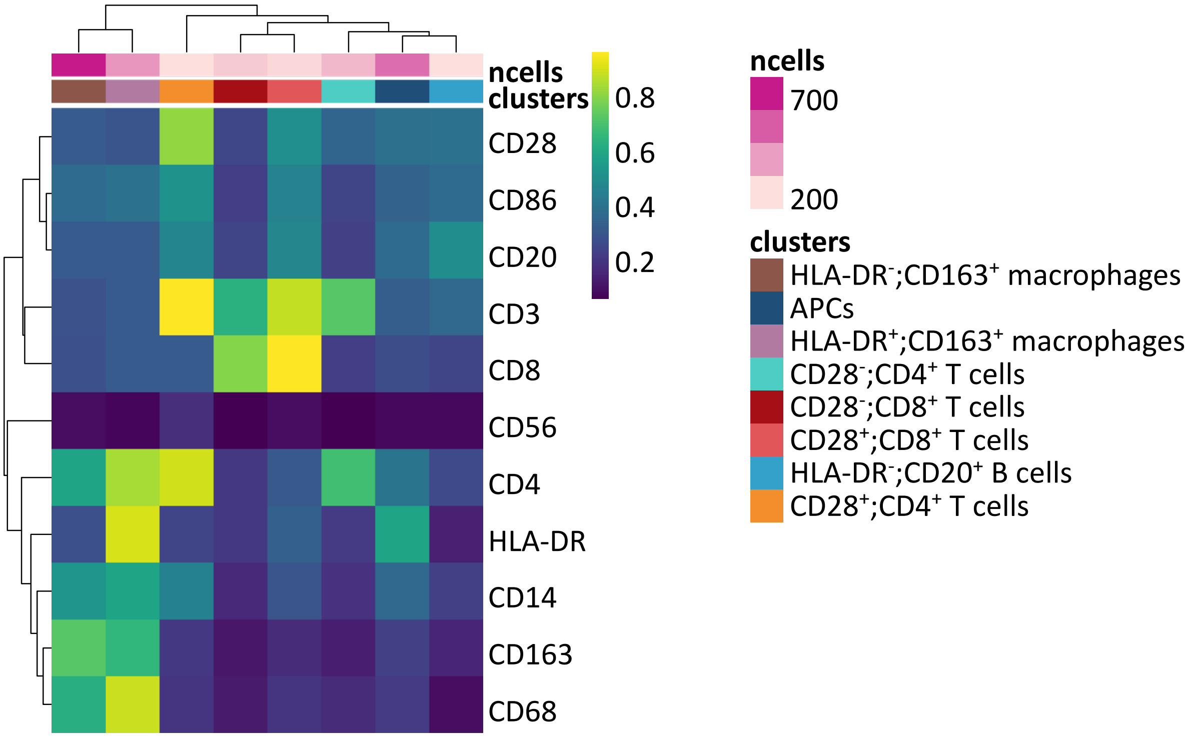

ncells
clusters
CD28
CD86
CD20
CD3
CD8
CD56
CD4
HLA-DR
CD14
CD163
CD68
0.8
0.6
0.4
0.2
ncells
700
200
clusters
HLA-DR$^-$;CD163$^+$ macrophages
APCs
HLA-DR$^+$;CD163$^+$ macrophages
CD28$^-$;CD4$^+$ T cells
CD28$^-$;CD8$^+$ T cells
CD28$^+$;CD8$^+$ T cells
HLA-DR$^-$;CD20$^+$ B cells
CD28$^+$;CD4$^+$ T cells


**D**

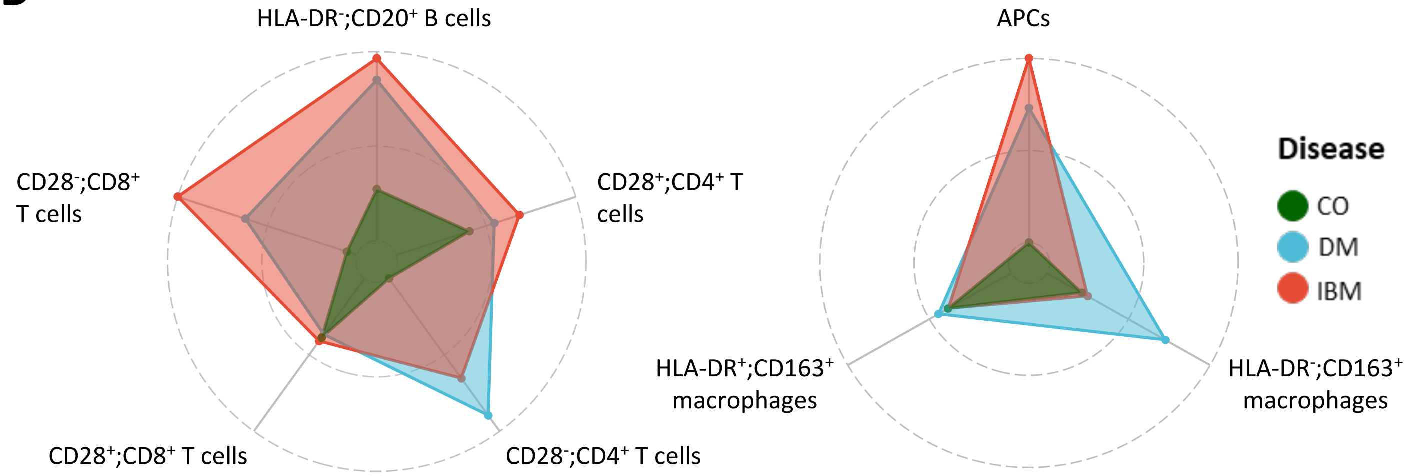

HLA-DR$^-$;CD20$^+$ B cells
CD28$^+$;CD4$^+$ T cells
CD28$^-$;CD4$^+$ T cells
CD28$^+$;CD8$^+$ T cells
CD28$^-$;CD8$^+$ T cells
APCs
HLA-DR$^-$;CD163$^+$ macrophages
HLA-DR$^+$;CD163$^+$ macrophages
Disease
CO
DM
IBM

**Supplementary Figure S6**

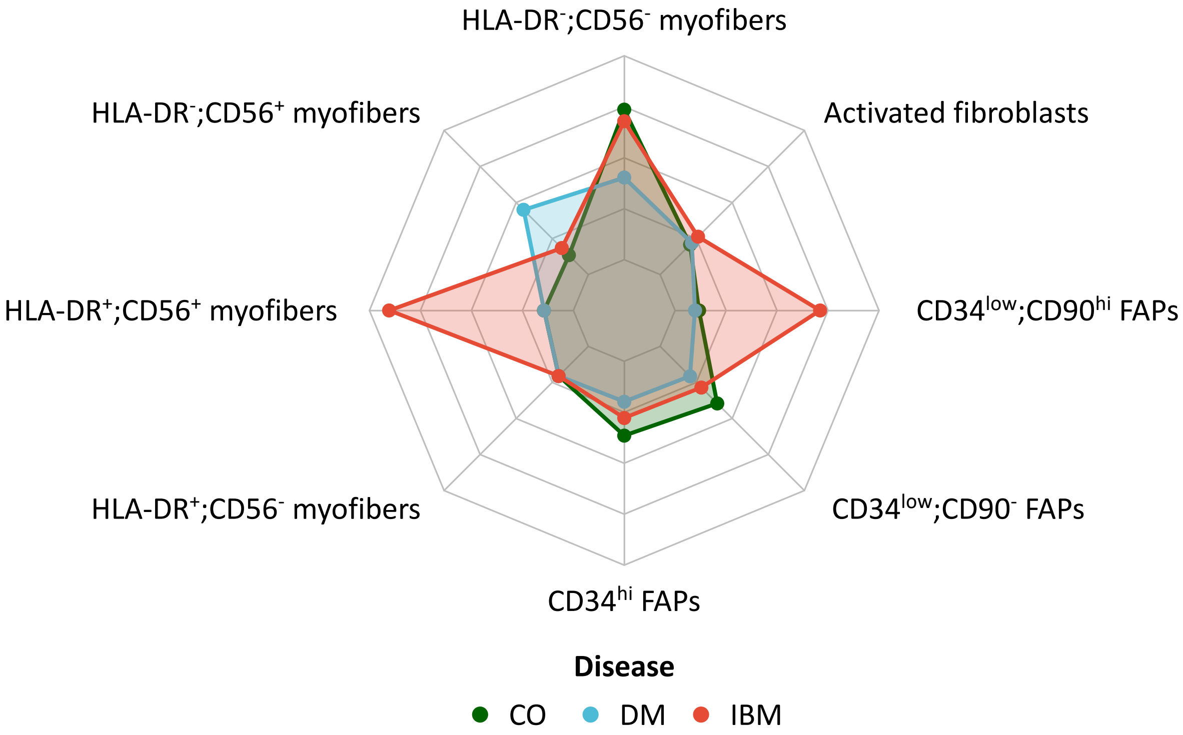

**A**

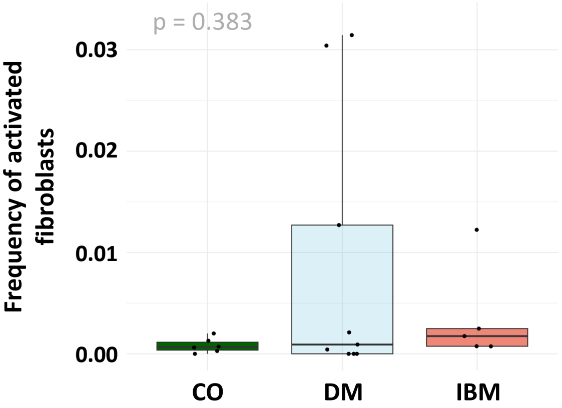

Frequency of activated fibroblasts
p = 0.383
0.03
0.02
0.01
0.00
CO
DM
IBM


**B**

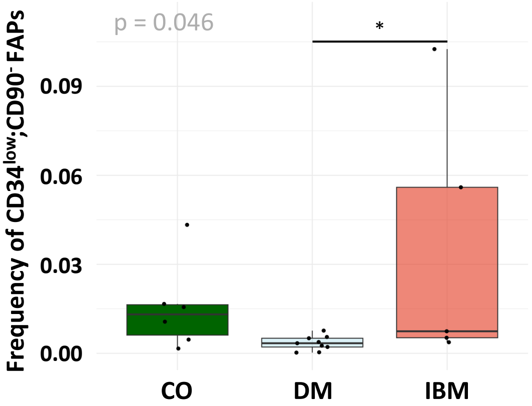

Frequency of $CD34^{low};CD90^{-}$ FAPs
p = 0.046
*
0.09
0.06
0.03
0.00
CO
DM
IBM


**C**

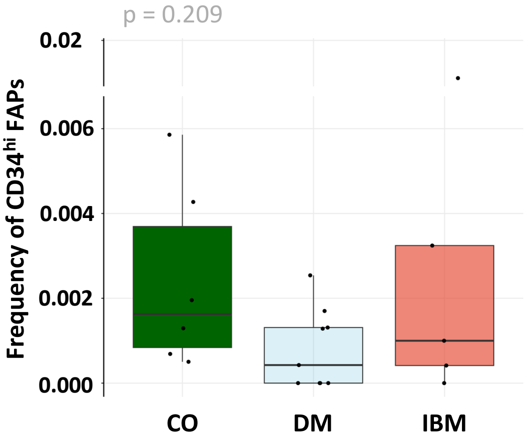

Frequency of $CD34^{hi}$ FAPs
p = 0.209
0.02
0.006
0.004
0.002
0.000
CO
DM
IBM


**D**

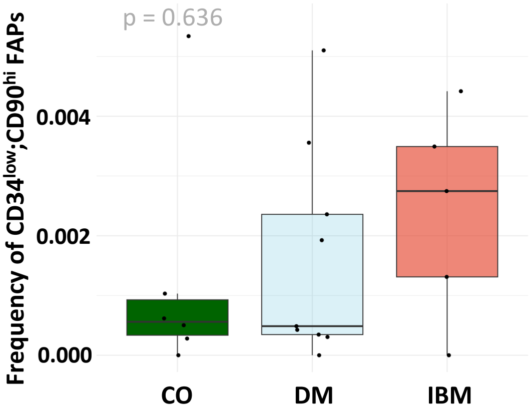

Frequency of $CD34^{low};CD90^{hi}$ FAPs
p = 0.636
0.004
0.002
0.000
CO
DM
IBM


**E**

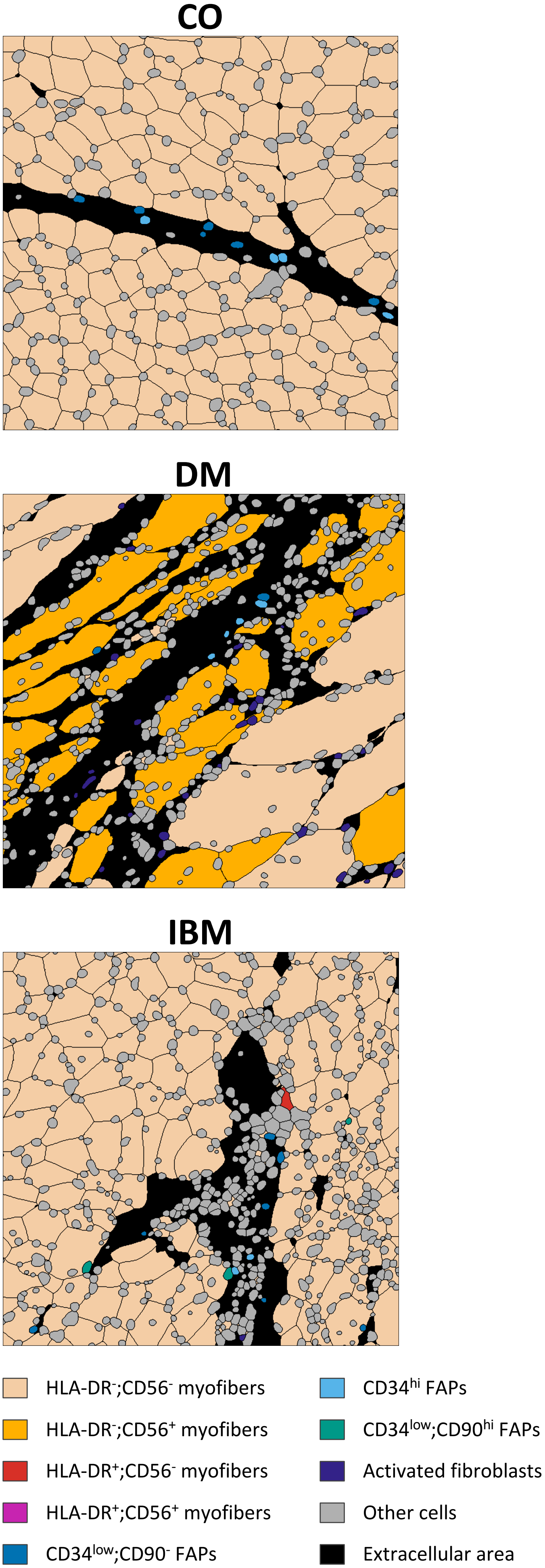

CO
DM
IBM
$HLA\text{-}DR^{-};CD56^{-}$ myofibers
$HLA\text{-}DR^{-};CD56^{+}$ myofibers
$HLA\text{-}DR^{+};CD56^{-}$ myofibers
$HLA\text{-}DR^{+};CD56^{+}$ myofibers
$CD34^{low};CD90^{-}$ FAPs
$CD34^{hi}$ FAPs
$CD34^{low};CD90^{hi}$ FAPs
Activated fibroblasts
Other cells
Extracellular area

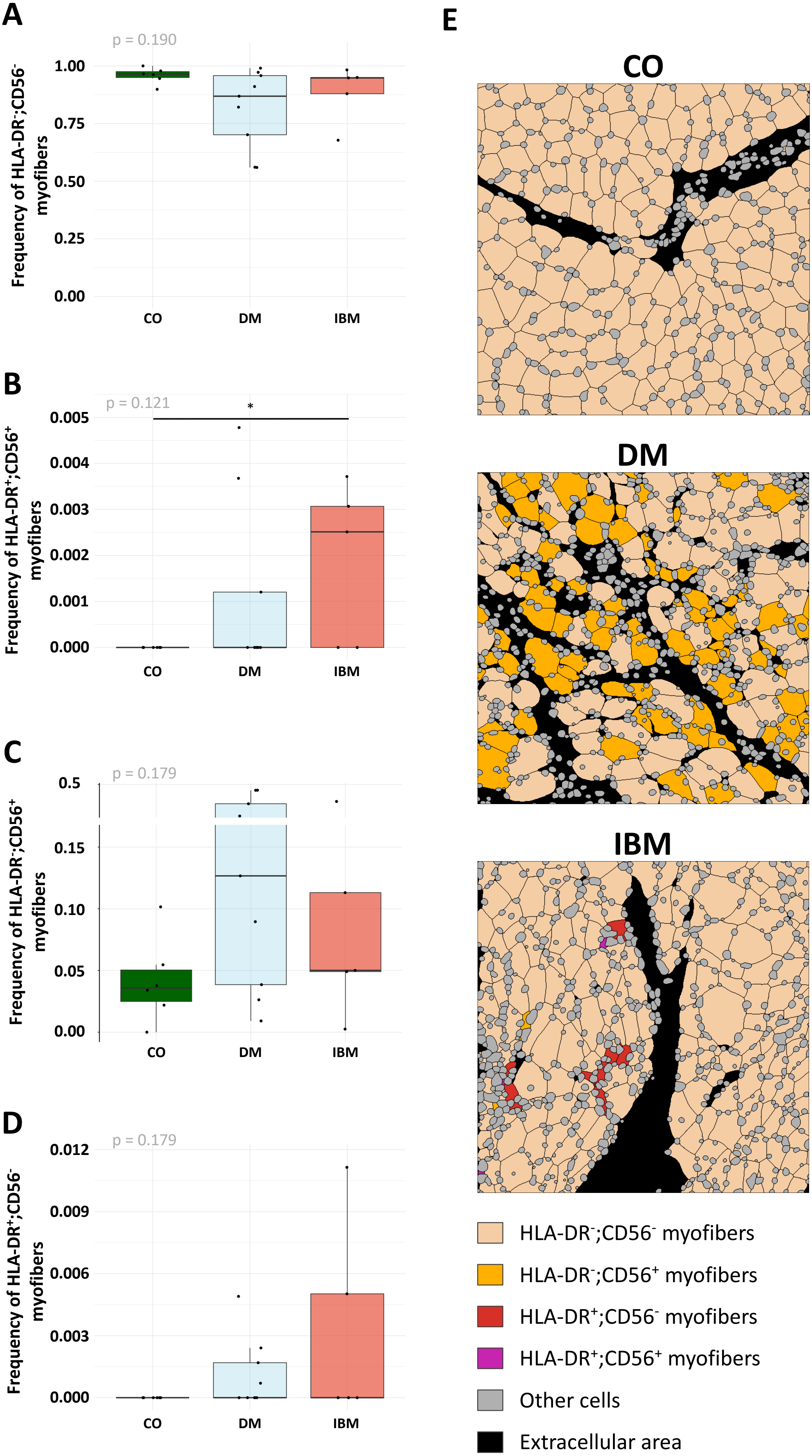

A
p = 0.190
Frequency of HLA-DR$^-$;CD56$^-$ myofibers
1.00
0.75
0.50
0.25
0.00
CO
DM
IBM
B
p = 0.121
*
Frequency of HLA-DR$^+$;CD56$^+$ myofibers
0.005
0.004
0.003
0.002
0.001
0.000
CO
DM
IBM
C
p = 0.179
Frequency of HLA-DR$^-$;CD56$^+$ myofibers
0.5
0.15
0.10
0.05
0.00
CO
DM
IBM
D
p = 0.179
Frequency of HLA-DR$^+$;CD56$^-$ myofibers
0.012
0.009
0.006
0.003
0.000
CO
DM
IBM
E
CO
DM
IBM
HLA-DR$^-$;CD56$^-$ myofibers
HLA-DR$^-$;CD56$^+$ myofibers
HLA-DR$^+$;CD56$^-$ myofibers
HLA-DR$^+$;CD56$^+$ myofibers
Other cells
Extracellular area

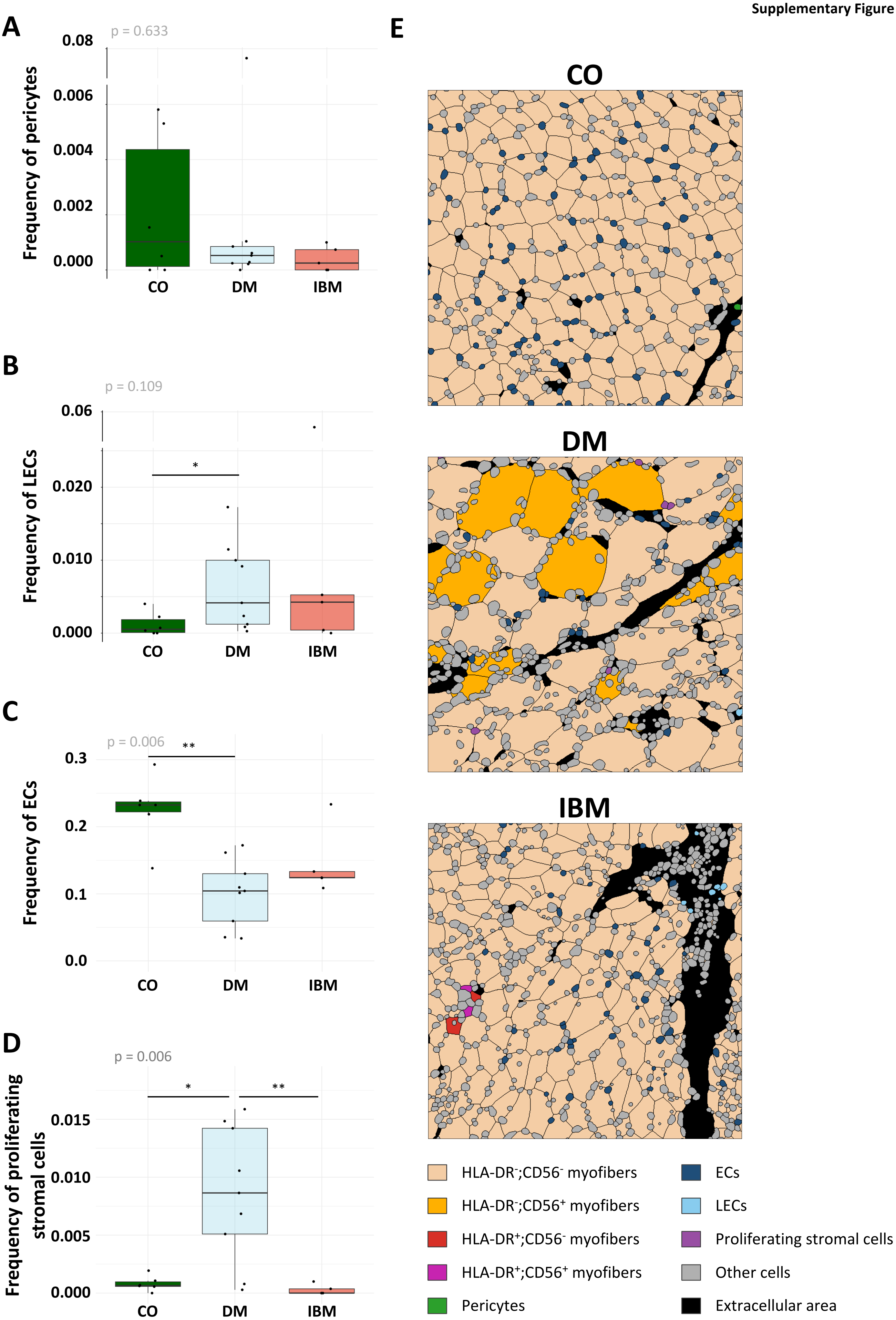

A
p = 0.633
Frequency of pericytes
0.08
0.006
0.004
0.002
0.000
CO
DM
IBM
B
p = 0.109
Frequency of LECs
0.06
0.020
0.010
0.000
*
CO
DM
IBM
C
p = 0.006
Frequency of ECs
0.3
0.2
0.1
0.0
**
CO
DM
IBM
D
p = 0.006
Frequency of proliferating stromal cells
0.015
0.010
0.005
0.000
*
**
CO
DM
IBM
E
CO
DM
IBM
$HLA-DR^{-};CD56^{-}$ myofibers
$HLA-DR^{-};CD56^{+}$ myofibers
$HLA-DR^{+};CD56^{-}$ myofibers
$HLA-DR^{+};CD56^{+}$ myofibers
Pericytes
ECs
LECs
Proliferating stromal cells
Other cells
Extracellular area

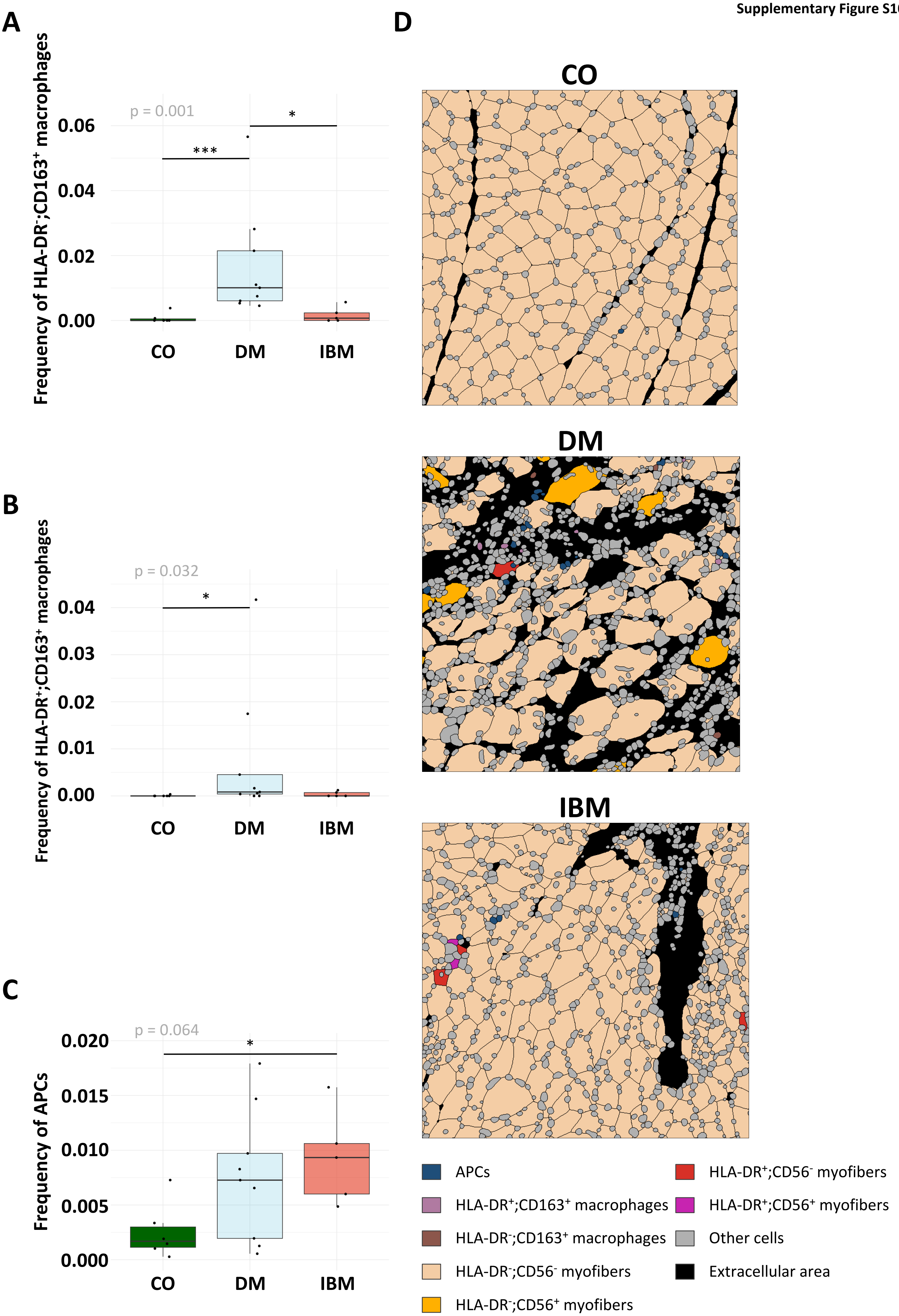


A
Frequency of HLA-DR$^-$;CD163$^+$ macrophages
p = 0.001
***
*
0.06
0.04
0.02
0.00
CO
DM
IBM
B
Frequency of HLA-DR$^+$;CD163$^+$ macrophages
p = 0.032
*
0.04
0.03
0.02
0.01
0.00
CO
DM
IBM
C
Frequency of APCs
p = 0.064
*
0.020
0.015
0.010
0.005
0.000
CO
DM
IBM
D
CO
DM
IBM
APCs
HLA-DR$^+$;CD163$^+$ macrophages
HLA-DR$^-$;CD163$^+$ macrophages
HLA-DR$^-$;CD56$^-$ myofibers
HLA-DR$^-$;CD56$^+$ myofibers
HLA-DR$^+$;CD56$^-$ myofibers
HLA-DR$^+$;CD56$^+$ myofibers
Other cells
Extracellular area

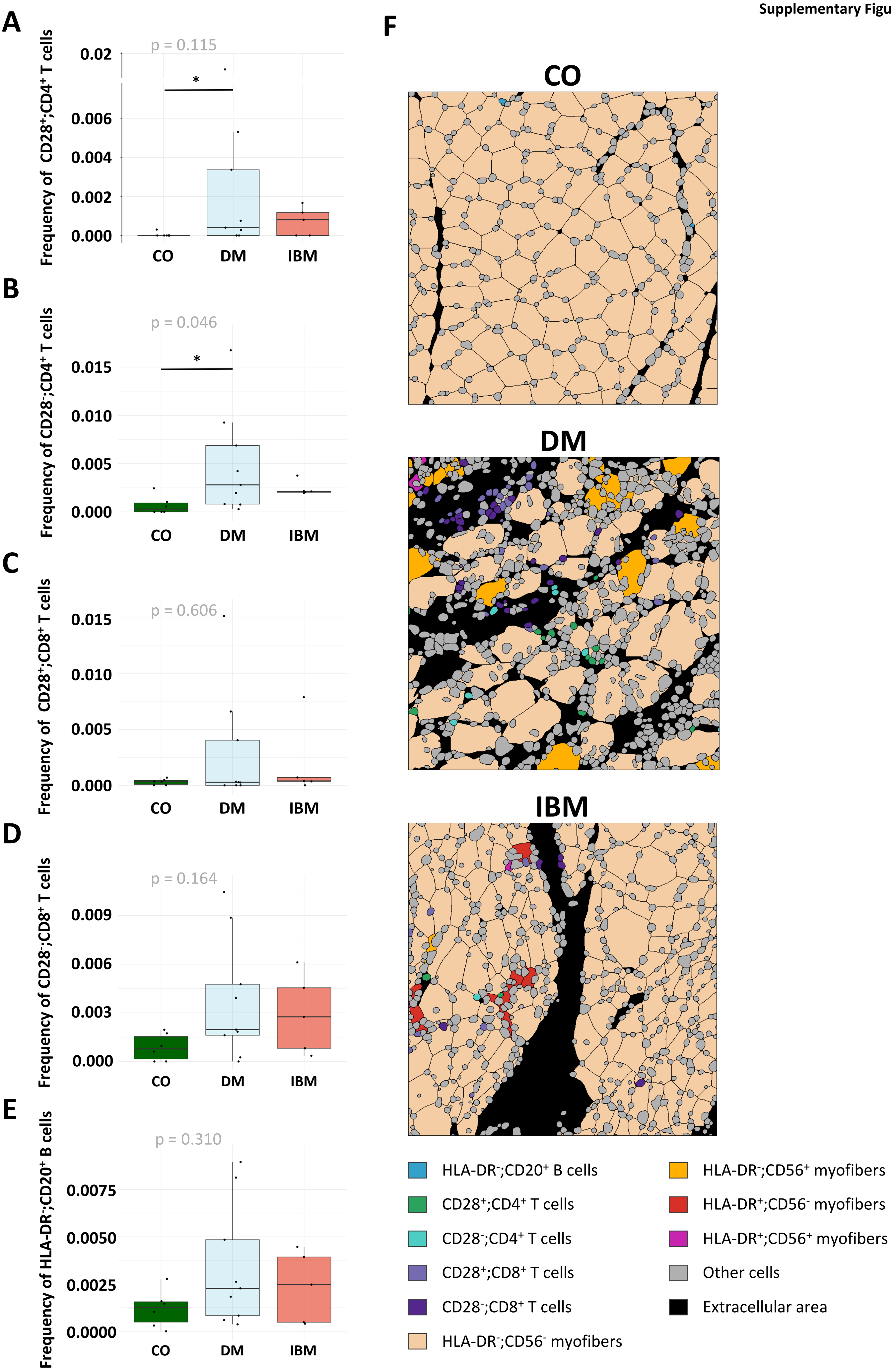

A
Frequency of $CD28^+;CD4^+$ T cells
p = 0.115
*
0.02
0.006
0.004
0.002
0.000
CO
DM
IBM
B
Frequency of $CD28^-;CD4^+$ T cells
p = 0.046
*
0.015
0.010
0.005
0.000
CO
DM
IBM
C
Frequency of $CD28^+;CD8^+$ T cells
p = 0.606
0.015
0.010
0.005
0.000
CO
DM
IBM
D
Frequency of $CD28^-;CD8^+$ T cells
p = 0.164
0.009
0.006
0.003
0.000
CO
DM
IBM
E
Frequency of $HLA-DR^-;CD20^+$ B cells
p = 0.310
0.0075
0.0050
0.0025
0.0000
CO
DM
IBM
F
CO
DM
IBM
$HLA-DR^-;CD20^+$ B cells
$CD28^+;CD4^+$ T cells
$CD28^-;CD4^+$ T cells
$CD28^+;CD8^+$ T cells
$CD28^-;CD8^+$ T cells
$HLA-DR^-;CD56^-$ myofibers
$HLA-DR^-;CD56^+$ myofibers
$HLA-DR^+;CD56^-$ myofibers
$HLA-DR^+;CD56^+$ myofibers
Other cells
Extracellular area

### Supplementary Figure S12

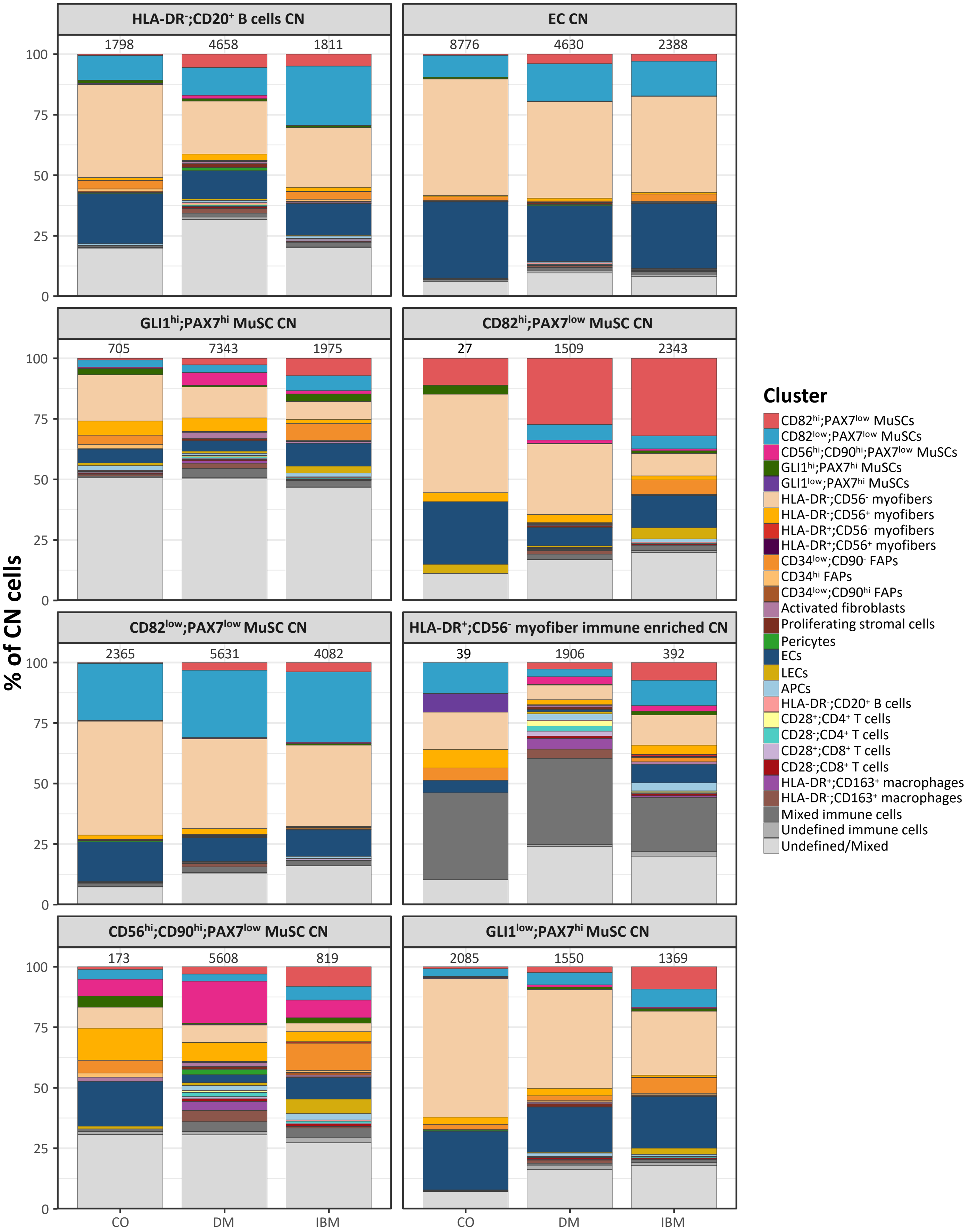

**A**

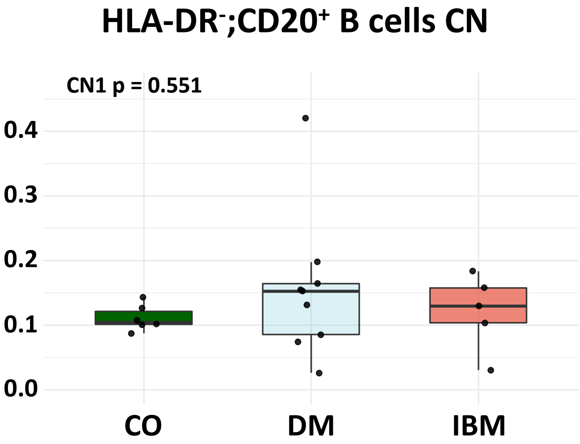

HLA-DR$^-$;CD20$^+$ B cells CN
CN1 p = 0.551
0.4
0.3
0.2
0.1
0.0
CO
DM
IBM


**B**

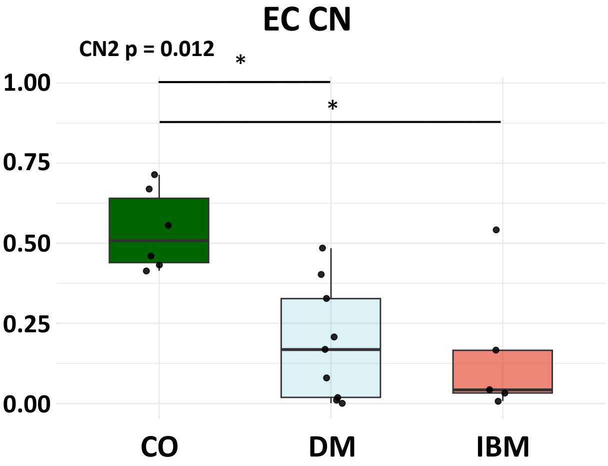

EC CN
CN2 p = 0.012
*
*
1.00
0.75
0.50
0.25
0.00
CO
DM
IBM


**C**

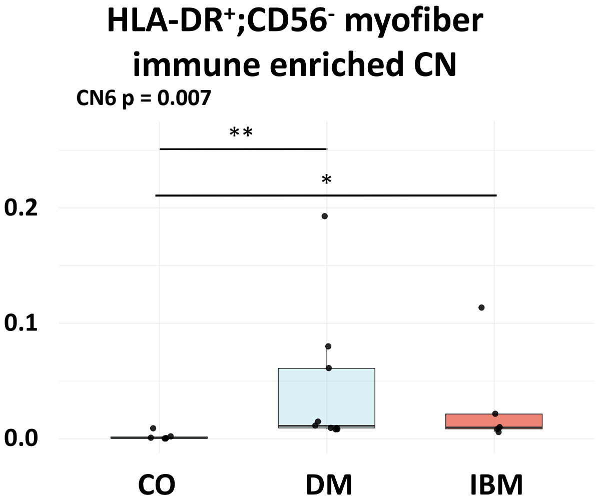

HLA-DR$^+$;CD56$^-$ myofiber immune enriched CN
CN6 p = 0.007
**
*
0.2
0.1
0.0
CO
DM
IBM


**D**

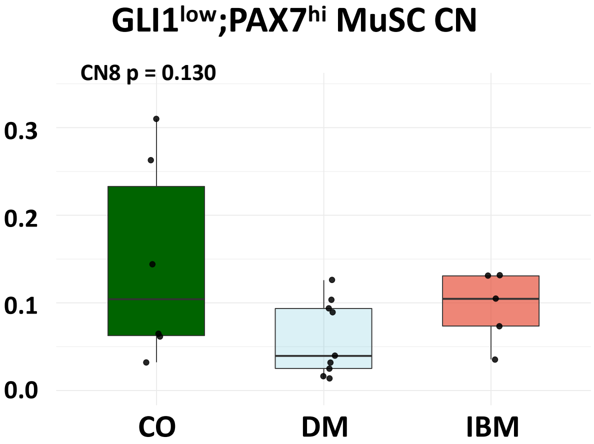

GLI1$^{low}$;PAX7$^{hi}$ MuSC CN
CN8 p = 0.130
0.3
0.2
0.1
0.0
CO
DM
IBM


**E**

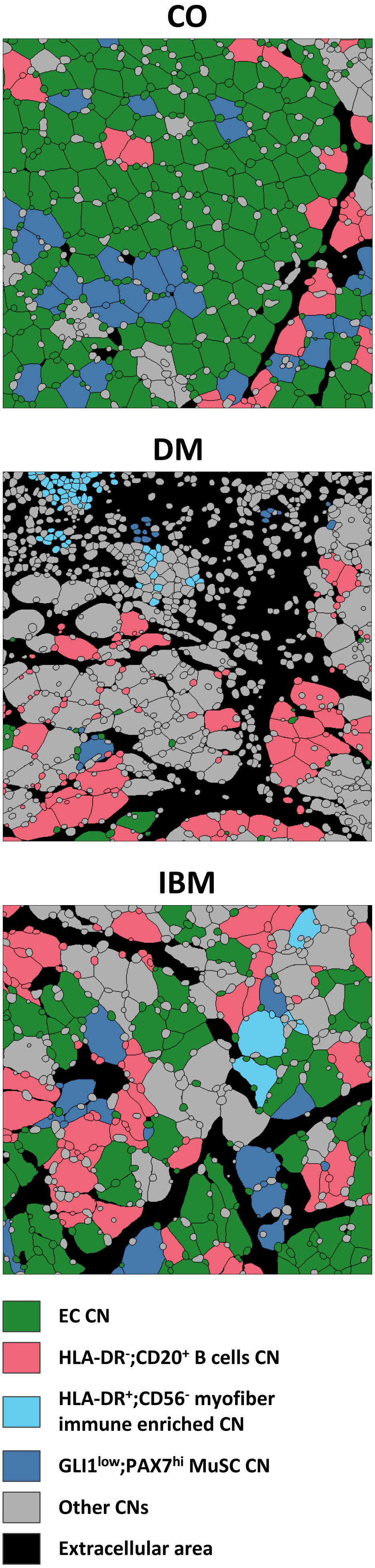

CO
DM
IBM
EC CN
HLA-DR$^-$;CD20$^+$ B cells CN
HLA-DR$^+$;CD56$^-$ myofiber immune enriched CN
GLI1$^{low}$;PAX7$^{hi}$ MuSC CN
Other CNs
Extracellular area

**A**

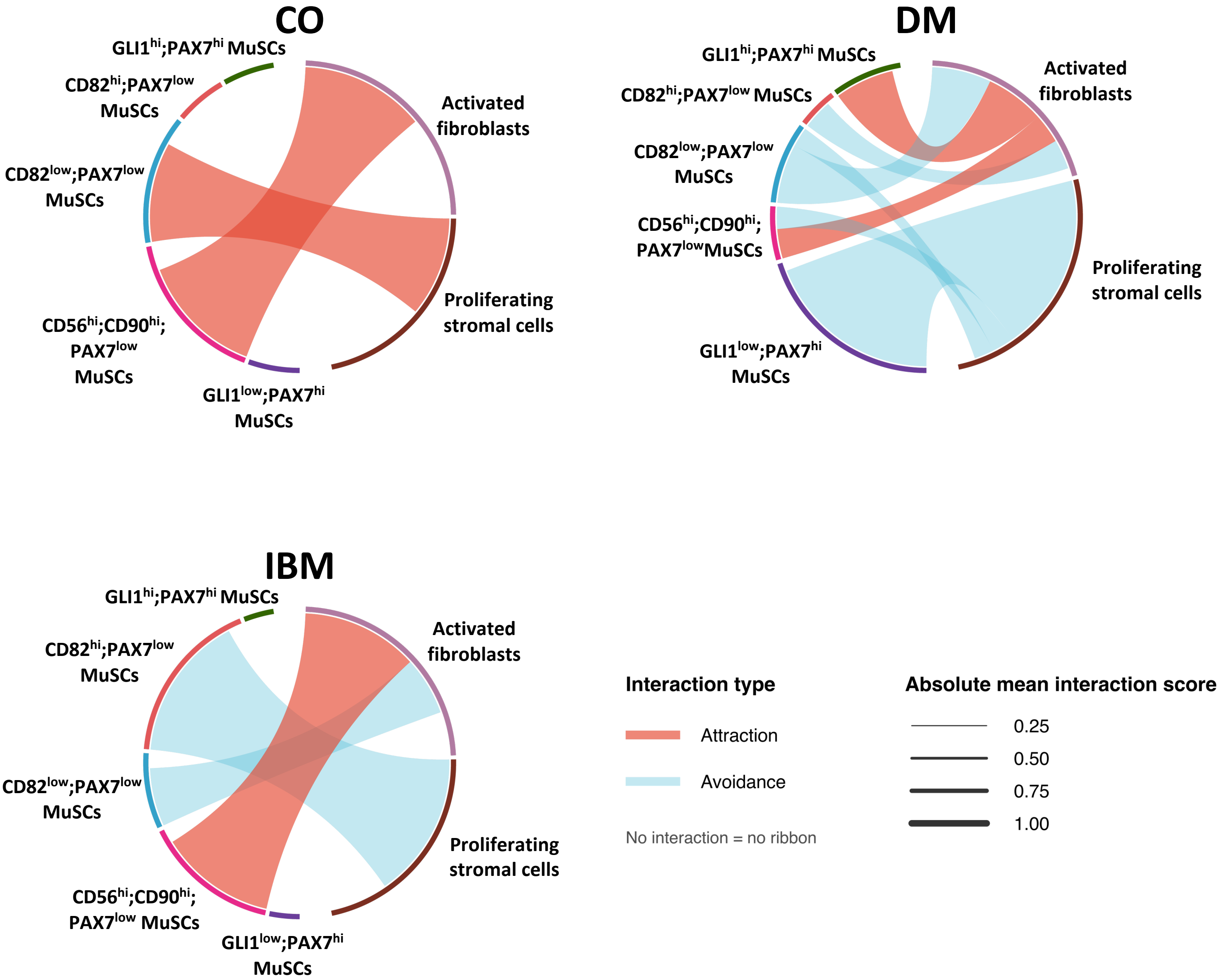


CO
$GLI1^{hi};PAX7^{hi}$ MuSCs
$CD82^{hi};PAX7^{low}$ MuSCs
$CD82^{low};PAX7^{low}$ MuSCs
$CD56^{hi};CD90^{hi};PAX7^{low}$ MuSCs
$GLI1^{low};PAX7^{hi}$ MuSCs
Activated fibroblasts
Proliferating stromal cells
DM
$GLI1^{hi};PAX7^{hi}$ MuSCs
$CD82^{hi};PAX7^{low}$ MuSCs
$CD82^{low};PAX7^{low}$ MuSCs
$CD56^{hi};CD90^{hi};PAX7^{low}$ MuSCs
$GLI1^{low};PAX7^{hi}$ MuSCs
Activated fibroblasts
Proliferating stromal cells
IBM
$GLI1^{hi};PAX7^{hi}$ MuSCs
$CD82^{hi};PAX7^{low}$ MuSCs
$CD82^{low};PAX7^{low}$ MuSCs
$CD56^{hi};CD90^{hi};PAX7^{low}$ MuSCs
$GLI1^{low};PAX7^{hi}$ MuSCs
Activated fibroblasts
Proliferating stromal cells
Interaction type
Attraction
Avoidance
No interaction = no ribbon
Absolute mean interaction score
0.25
0.50
0.75
1.00


**B**

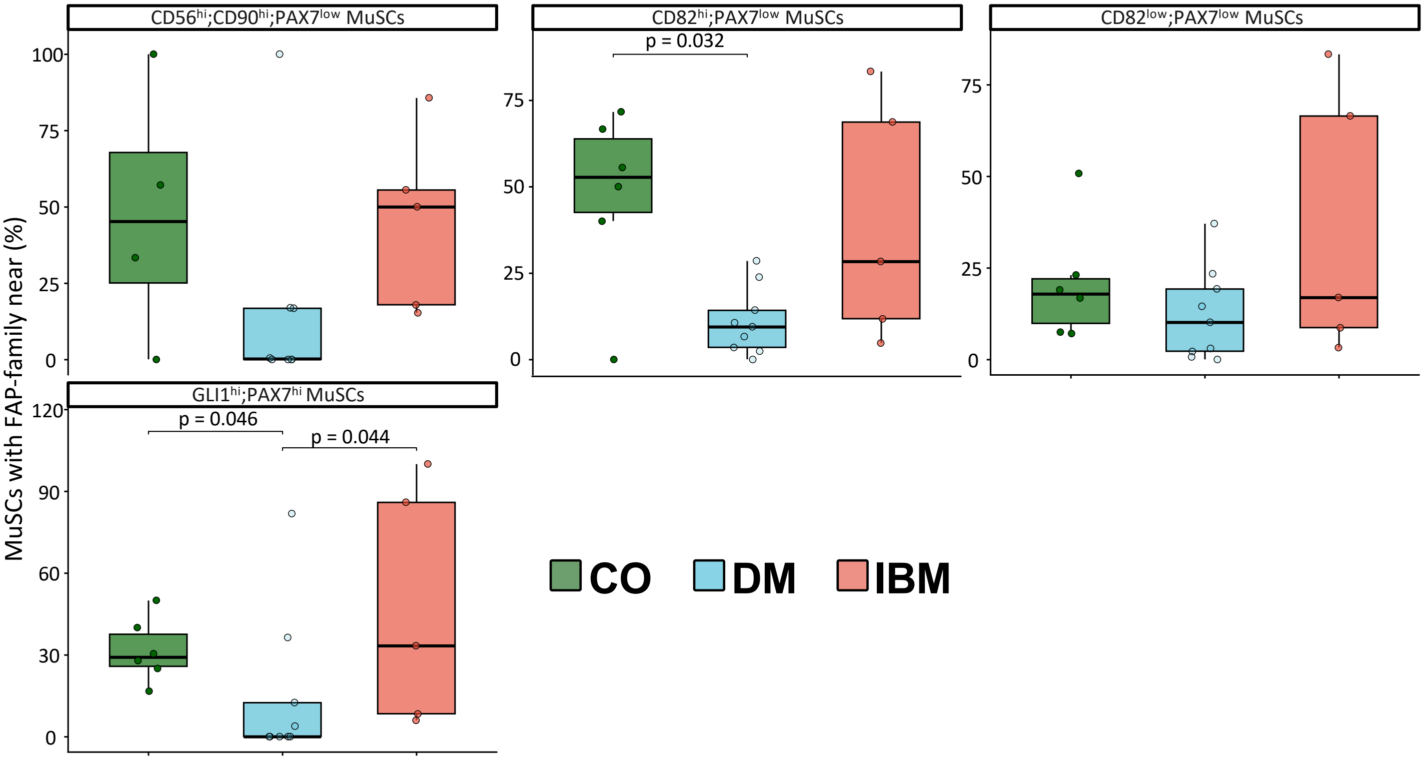


MuSCs with FAP-family near (%)
$CD56^{hi};CD90^{hi};PAX7^{low}$ MuSCs
100
75
50
25
0
$CD82^{hi};PAX7^{low}$ MuSCs
p = 0.032
75
50
25
0
$CD82^{low};PAX7^{low}$ MuSCs
75
50
25
0
$GLI1^{hi};PAX7^{hi}$ MuSCs
p = 0.046
p = 0.044
120
90
60
30
0
CO
DM
IBM

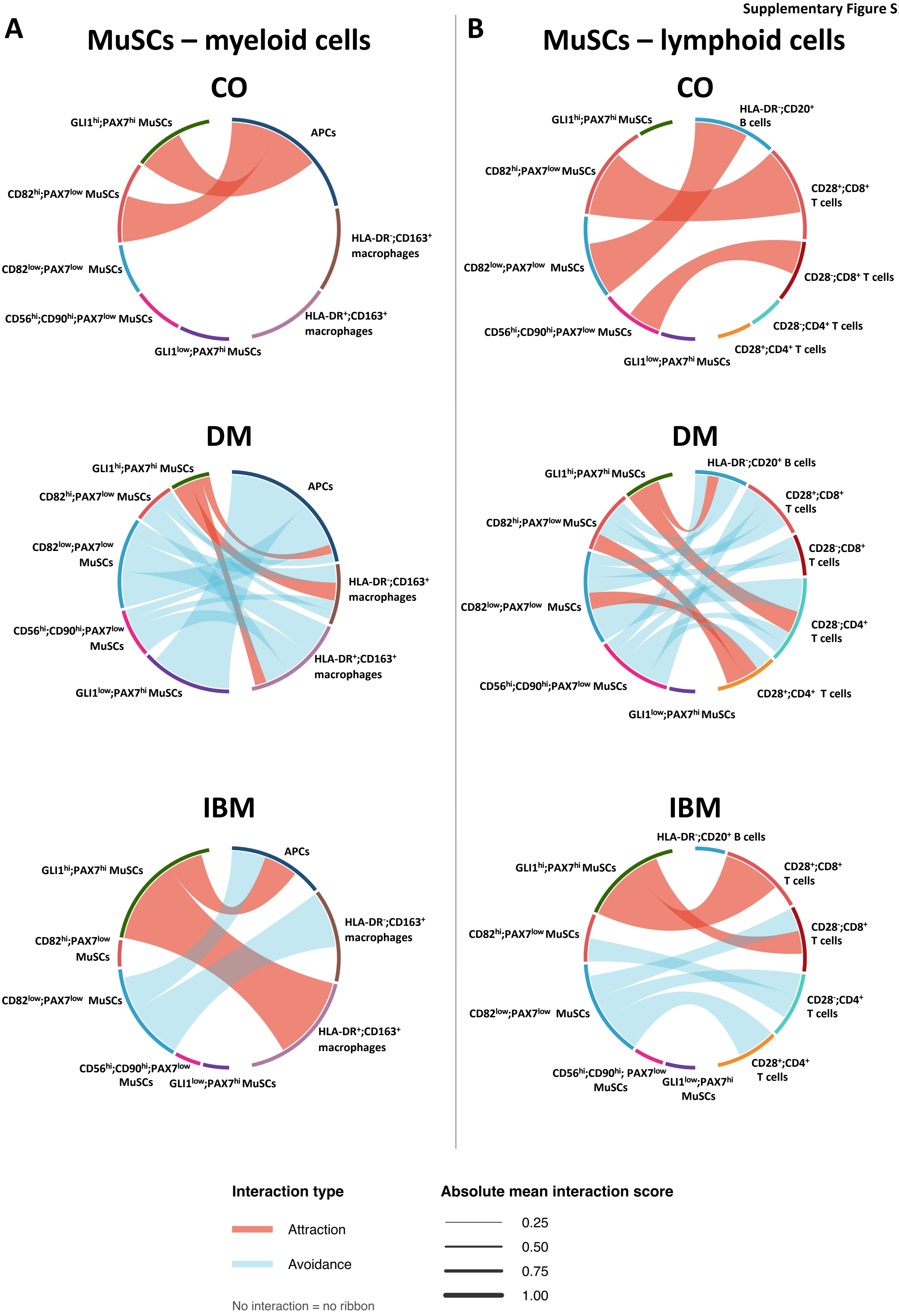


A
MuSCs – myeloid cells
CO
$GLI1^{hi};PAX7^{hi}$ MuSCs
$CD82^{hi};PAX7^{low}$ MuSCs
$CD82^{low};PAX7^{low}$ MuSCs
$CD56^{hi};CD90^{hi};PAX7^{low}$ MuSCs
$GLI1^{low};PAX7^{hi}$ MuSCs
APCs
HLA-$DR^{-};CD163^{+}$ macrophages
HLA-$DR^{+};CD163^{+}$ macrophages
DM
$GLI1^{hi};PAX7^{hi}$ MuSCs
$CD82^{hi};PAX7^{low}$ MuSCs
$CD82^{low};PAX7^{low}$ MuSCs
$CD56^{hi};CD90^{hi};PAX7^{low}$ MuSCs
$GLI1^{low};PAX7^{hi}$ MuSCs
APCs
HLA-$DR^{-};CD163^{+}$ macrophages
HLA-$DR^{+};CD163^{+}$ macrophages
IBM
$GLI1^{hi};PAX7^{hi}$ MuSCs
$CD82^{hi};PAX7^{low}$ MuSCs
$CD82^{low};PAX7^{low}$ MuSCs
$CD56^{hi};CD90^{hi};PAX7^{low}$ MuSCs
$GLI1^{low};PAX7^{hi}$ MuSCs
APCs
HLA-$DR^{-};CD163^{+}$ macrophages
HLA-$DR^{+};CD163^{+}$ macrophages
B
MuSCs – lymphoid cells
CO
$GLI1^{hi};PAX7^{hi}$ MuSCs
$CD82^{hi};PAX7^{low}$ MuSCs
$CD82^{low};PAX7^{low}$ MuSCs
$CD56^{hi};CD90^{hi};PAX7^{low}$ MuSCs
$GLI1^{low};PAX7^{hi}$ MuSCs
HLA-$DR^{-};CD20^{+}$ B cells
$CD28^{+};CD8^{+}$ T cells
$CD28^{-};CD8^{+}$ T cells
$CD28^{-};CD4^{+}$ T cells
$CD28^{+};CD4^{+}$ T cells
DM
$GLI1^{hi};PAX7^{hi}$ MuSCs
$CD82^{hi};PAX7^{low}$ MuSCs
$CD82^{low};PAX7^{low}$ MuSCs
$CD56^{hi};CD90^{hi};PAX7^{low}$ MuSCs
$GLI1^{low};PAX7^{hi}$ MuSCs
HLA-$DR^{-};CD20^{+}$ B cells
$CD28^{+};CD8^{+}$ T cells
$CD28^{-};CD8^{+}$ T cells
$CD28^{-};CD4^{+}$ T cells
$CD28^{+};CD4^{+}$ T cells
IBM
$GLI1^{hi};PAX7^{hi}$ MuSCs
$CD82^{hi};PAX7^{low}$ MuSCs
$CD82^{low};PAX7^{low}$ MuSCs
$CD56^{hi};CD90^{hi}; PAX7^{low}$ MuSCs
$GLI1^{low};PAX7^{hi}$ MuSCs
HLA-$DR^{-};CD20^{+}$ B cells
$CD28^{+};CD8^{+}$ T cells
$CD28^{-};CD8^{+}$ T cells
$CD28^{-};CD4^{+}$ T cells
$CD28^{+};CD4^{+}$ T cells
Interaction type
Attraction
Avoidance
No interaction = no ribbon
Absolute mean interaction score
0.25
0.50
0.75
1.00

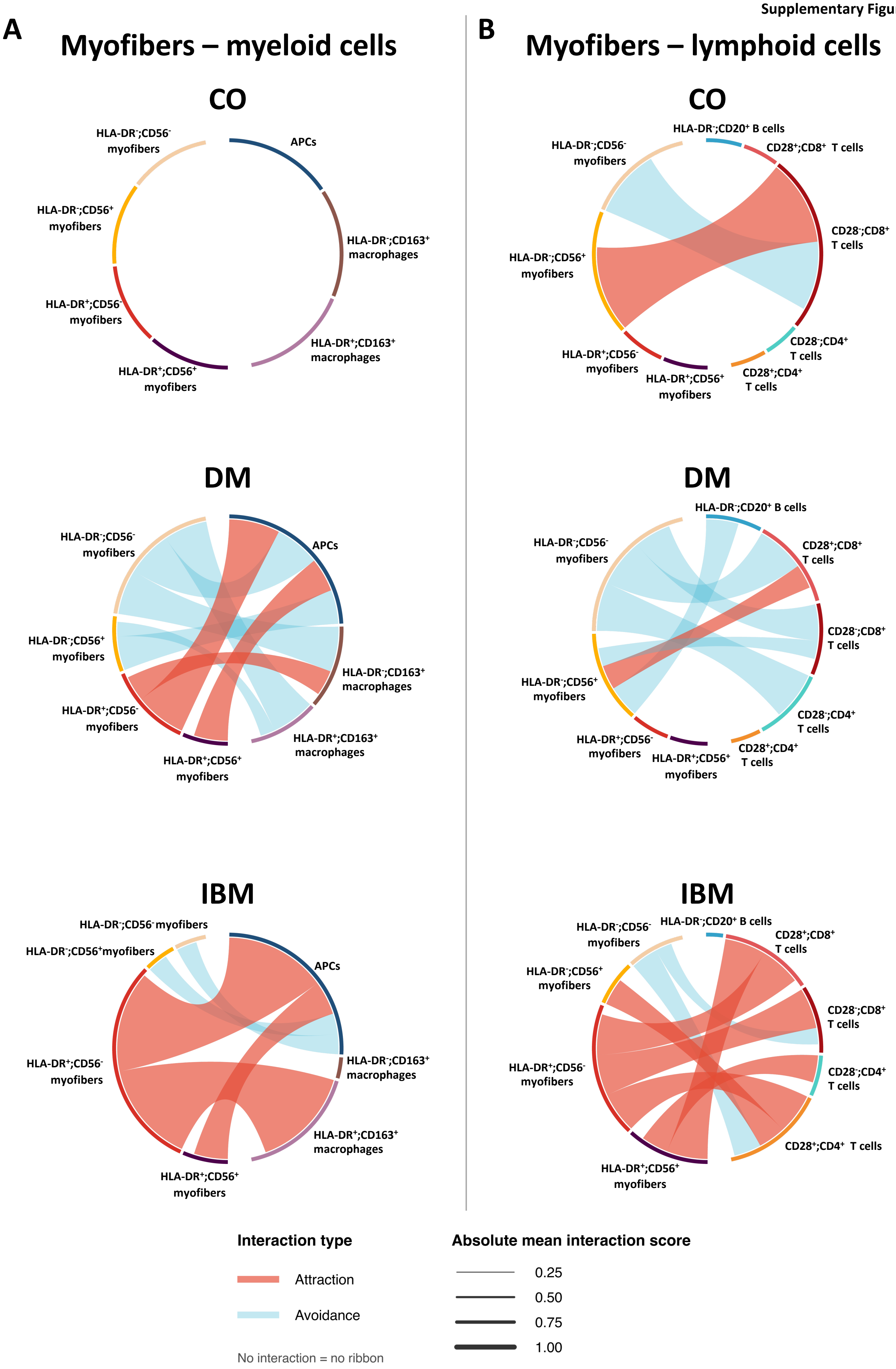

A
Myofibers – myeloid cells
CO
$HLA\text{-}DR^{-};CD56^{-}$ myofibers
$HLA\text{-}DR^{-};CD56^{+}$ myofibers
$HLA\text{-}DR^{+};CD56^{-}$ myofibers
$HLA\text{-}DR^{+};CD56^{+}$ myofibers
APCs
$HLA\text{-}DR^{-};CD163^{+}$ macrophages
$HLA\text{-}DR^{+};CD163^{+}$ macrophages
DM
$HLA\text{-}DR^{-};CD56^{-}$ myofibers
$HLA\text{-}DR^{-};CD56^{+}$ myofibers
$HLA\text{-}DR^{+};CD56^{-}$ myofibers
$HLA\text{-}DR^{+};CD56^{+}$ myofibers
APCs
$HLA\text{-}DR^{-};CD163^{+}$ macrophages
$HLA\text{-}DR^{+};CD163^{+}$ macrophages
IBM
$HLA\text{-}DR^{-};CD56^{-}$ myofibers
$HLA\text{-}DR^{-};CD56^{+}$ myofibers
$HLA\text{-}DR^{+};CD56^{-}$ myofibers
$HLA\text{-}DR^{+};CD56^{+}$ myofibers
APCs
$HLA\text{-}DR^{-};CD163^{+}$ macrophages
$HLA\text{-}DR^{+};CD163^{+}$ macrophages
B
Myofibers – lymphoid cells
CO
$HLA\text{-}DR^{-};CD56^{-}$ myofibers
$HLA\text{-}DR^{-};CD56^{+}$ myofibers
$HLA\text{-}DR^{+};CD56^{-}$ myofibers
$HLA\text{-}DR^{+};CD56^{+}$ myofibers
$HLA\text{-}DR^{-};CD20^{+}$ B cells
$CD28^{+};CD8^{+}$ T cells
$CD28^{-};CD8^{+}$ T cells
$CD28^{-};CD4^{+}$ T cells
$CD28^{+};CD4^{+}$ T cells
DM
$HLA\text{-}DR^{-};CD56^{-}$ myofibers
$HLA\text{-}DR^{-};CD56^{+}$ myofibers
$HLA\text{-}DR^{+};CD56^{-}$ myofibers
$HLA\text{-}DR^{+};CD56^{+}$ myofibers
$HLA\text{-}DR^{-};CD20^{+}$ B cells
$CD28^{+};CD8^{+}$ T cells
$CD28^{-};CD8^{+}$ T cells
$CD28^{-};CD4^{+}$ T cells
$CD28^{+};CD4^{+}$ T cells
IBM
$HLA\text{-}DR^{-};CD56^{-}$ myofibers
$HLA\text{-}DR^{-};CD56^{+}$ myofibers
$HLA\text{-}DR^{+};CD56^{-}$ myofibers
$HLA\text{-}DR^{+};CD56^{+}$ myofibers
$HLA\text{-}DR^{-};CD20^{+}$ B cells
$CD28^{+};CD8^{+}$ T cells
$CD28^{-};CD8^{+}$ T cells
$CD28^{-};CD4^{+}$ T cells
$CD28^{+};CD4^{+}$ T cells
Interaction type
Attraction
Avoidance
No interaction = no ribbon
Absolute mean interaction score
0.25
0.50
0.75
1.00

**A**

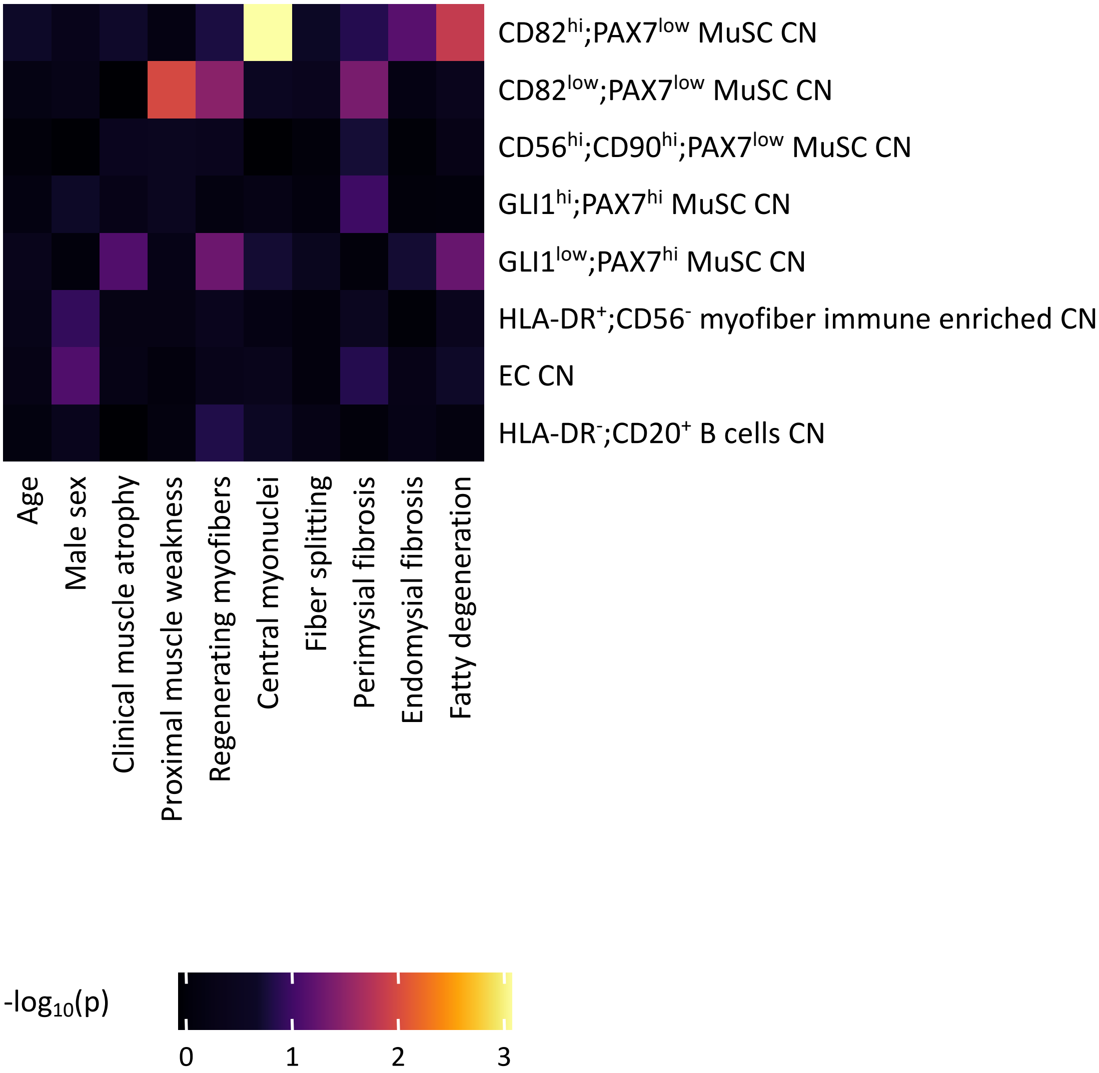


$CD82^{hi};PAX7^{low}$ MuSC CN
$CD82^{low};PAX7^{low}$ MuSC CN
$CD56^{hi};CD90^{hi};PAX7^{low}$ MuSC CN
$GLI1^{hi};PAX7^{hi}$ MuSC CN
$GLI1^{low};PAX7^{hi}$ MuSC CN
HLA-$DR^{+}$;$CD56^{-}$ myofiber immune enriched CN
EC CN
HLA-$DR^{-}$;$CD20^{+}$ B cells CN
Age
Male sex
Clinical muscle atrophy
Proximal muscle weakness
Regenerating myofibers
Central myonuclei
Fiber splitting
Perimysial fibrosis
Endomysial fibrosis
Fatty degeneration
$-\log_{10}(p)$
0 1 2 3


**B**

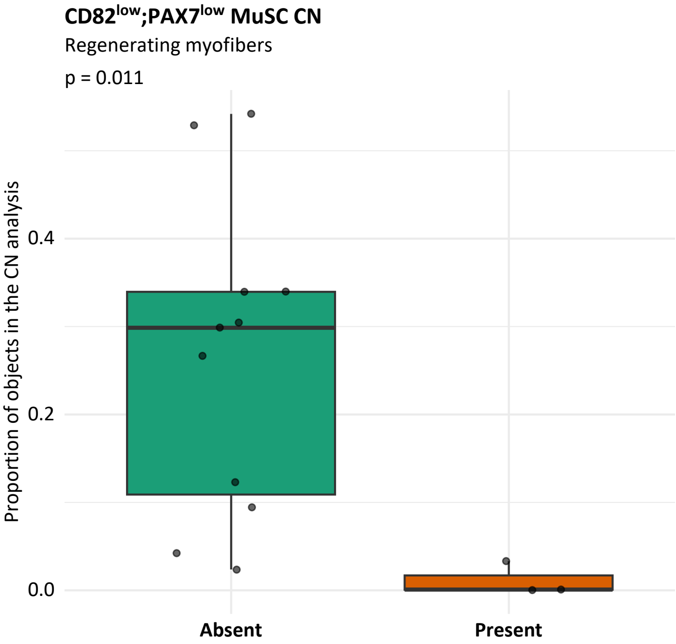


$CD82^{low};PAX7^{low}$ MuSC CN
Regenerating myofibers
$p = 0.011$
Proportion of objects in the CN analysis
0.4
0.2
0.0
Absent
Present


**C**

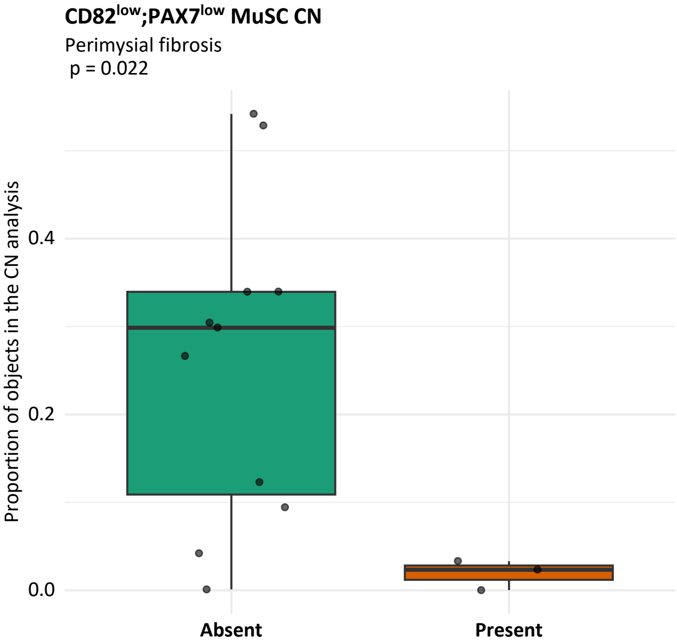


$CD82^{low};PAX7^{low}$ MuSC CN
Perimysial fibrosis
$p = 0.022$
Proportion of objects in the CN analysis
0.4
0.2
0.0
Absent
Present

**A**

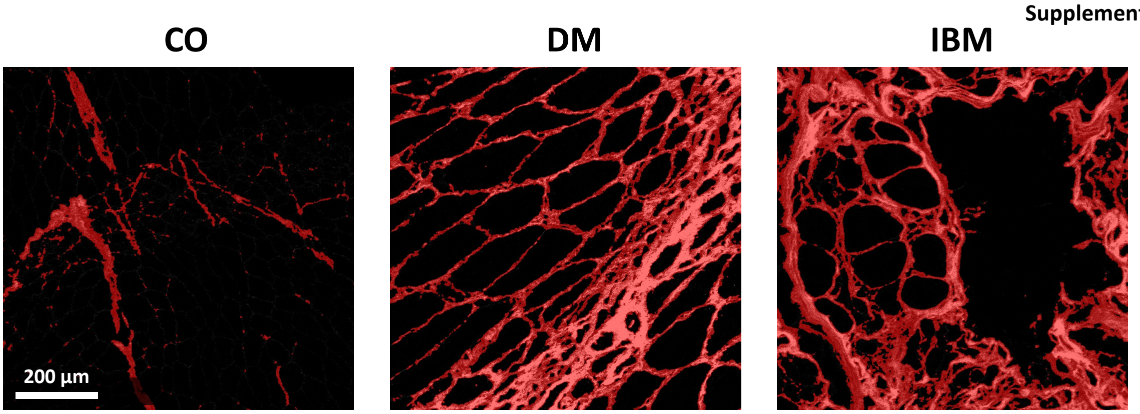

CO
DM
IBM
200 μm


**B**

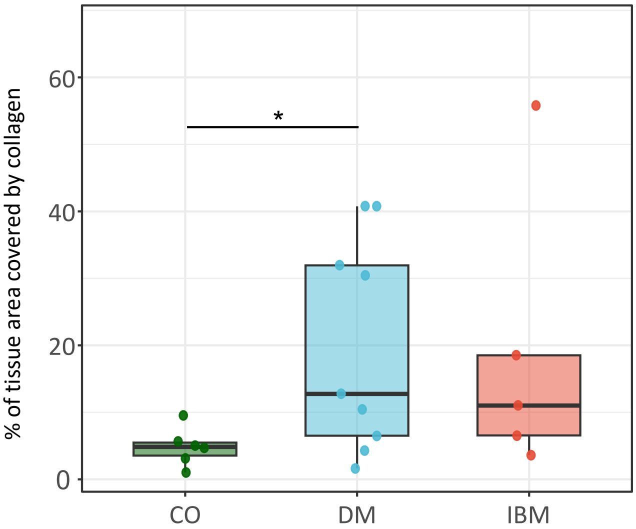

% of tissue area covered by collagen
60
40
20
0
*
CO
DM
IBM


**C**

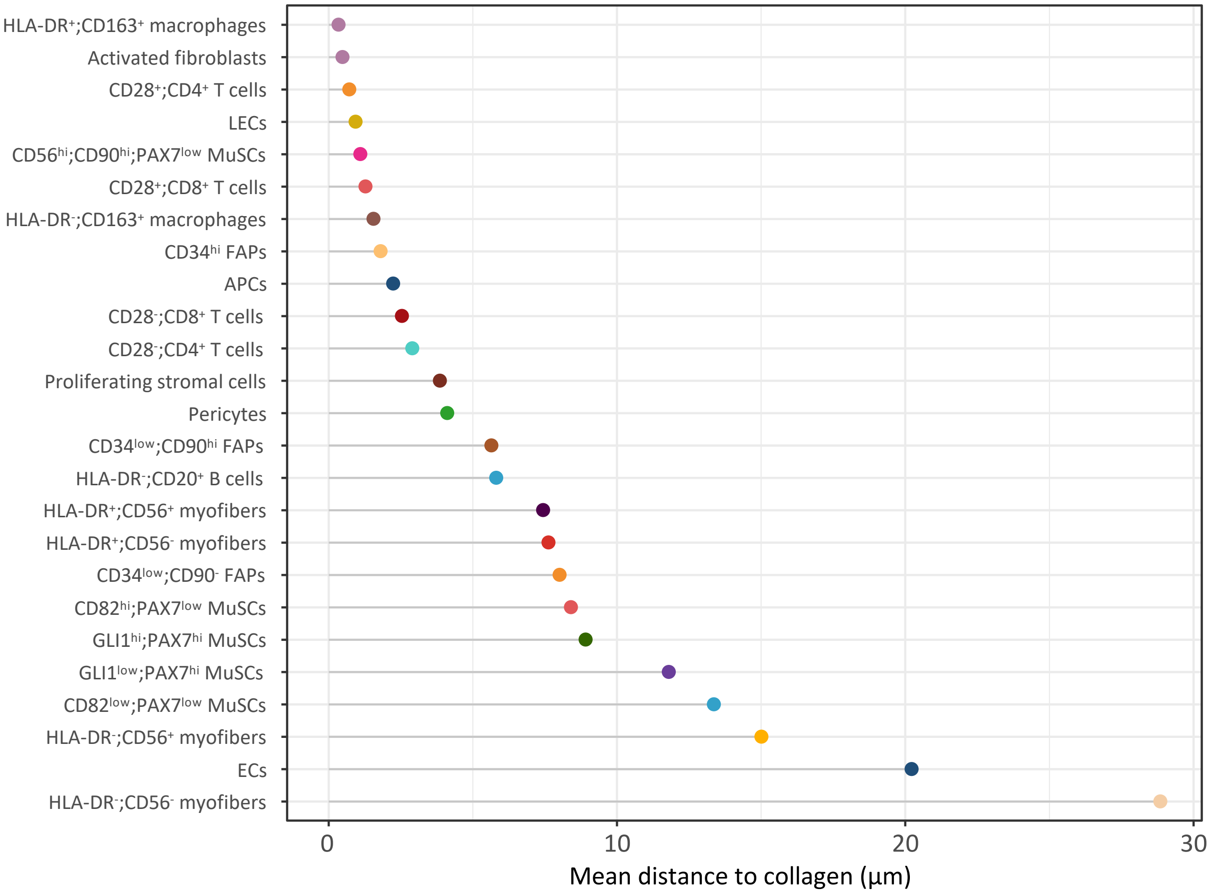

$HLA-DR^{+};CD163^{+}$ macrophages
Activated fibroblasts
$CD28^{+};CD4^{+}$ T cells
LECs
$CD56^{hi};CD90^{hi};PAX7^{low}$ MuSCs
$CD28^{+};CD8^{+}$ T cells
$HLA-DR^{-};CD163^{+}$ macrophages
$CD34^{hi}$ FAPs
APCs
$CD28^{-};CD8^{+}$ T cells
$CD28^{-};CD4^{+}$ T cells
Proliferating stromal cells
Pericytes
$CD34^{low};CD90^{hi}$ FAPs
$HLA-DR^{-};CD20^{+}$ B cells
$HLA-DR^{+};CD56^{+}$ myofibers
$HLA-DR^{+};CD56^{-}$ myofibers
$CD34^{low};CD90^{-}$ FAPs
$CD82^{hi};PAX7^{low}$ MuSCs
$GLI1^{hi};PAX7^{hi}$ MuSCs
$GLI1^{low};PAX7^{hi}$ MuSCs
$CD82^{low};PAX7^{low}$ MuSCs
$HLA-DR^{-};CD56^{+}$ myofibers
ECs
$HLA-DR^{-};CD56^{-}$ myofibers
0
10
20
30
Mean distance to collagen (μm)

**A**

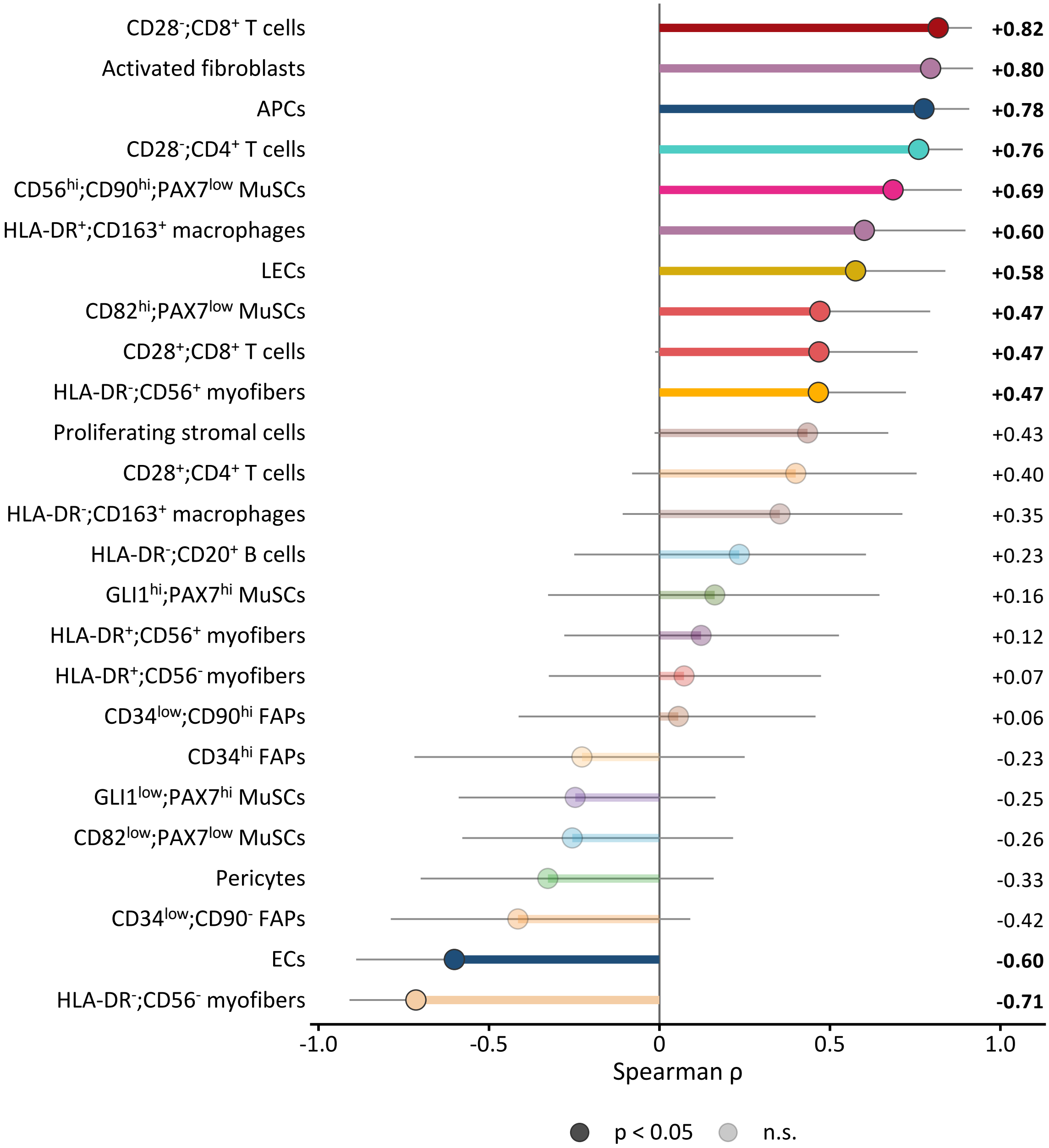

$CD28^{-};CD8^{+}$ T cells +0.82
Activated fibroblasts +0.80
APCs +0.78
$CD28^{-};CD4^{+}$ T cells +0.76
$CD56^{hi};CD90^{hi};PAX7^{low}$ MuSCs +0.69
$HLA-DR^{+};CD163^{+}$ macrophages +0.60
LECs +0.58
$CD82^{hi};PAX7^{low}$ MuSCs +0.47
$CD28^{+};CD8^{+}$ T cells +0.47
$HLA-DR^{-};CD56^{+}$ myofibers +0.47
Proliferating stromal cells +0.43
$CD28^{+};CD4^{+}$ T cells +0.40
$HLA-DR^{-};CD163^{+}$ macrophages +0.35
$HLA-DR^{-};CD20^{+}$ B cells +0.23
$GLI1^{hi};PAX7^{hi}$ MuSCs +0.16
$HLA-DR^{+};CD56^{+}$ myofibers +0.12
$HLA-DR^{+};CD56^{-}$ myofibers +0.07
$CD34^{low};CD90^{hi}$ FAPs +0.06
$CD34^{hi}$ FAPs -0.23
$GLI1^{low};PAX7^{hi}$ MuSCs -0.25
$CD82^{low};PAX7^{low}$ MuSCs -0.26
Pericytes -0.33
$CD34^{low};CD90^{-}$ FAPs -0.42
ECs -0.60
$HLA-DR^{-};CD56^{-}$ myofibers -0.71
-1.0 -0.5 0 0.5 1.0
Spearman ρ
$p < 0.05$
n.s.


**B**

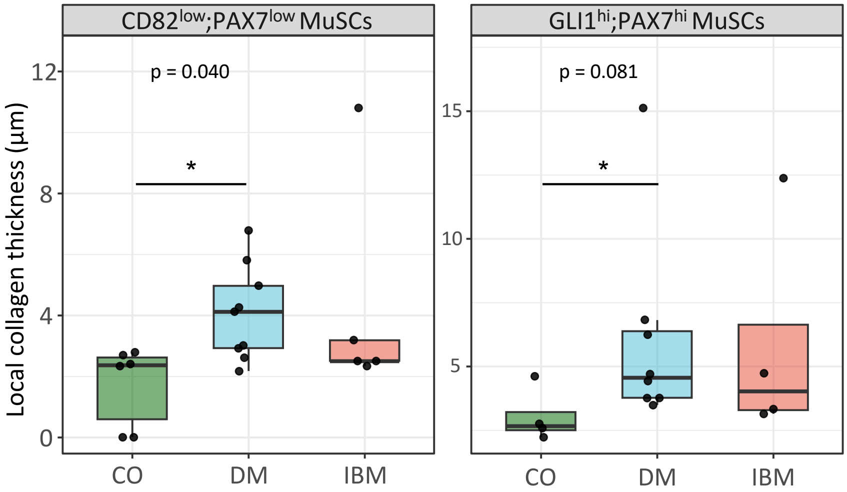

Local collagen thickness (µm)
$CD82^{low};PAX7^{low}$ MuSCs
$p = 0.040$
*
12
8
4
0
CO DM IBM
$GLI1^{hi};PAX7^{hi}$ MuSCs
$p = 0.081$
*
15
10
5
CO DM IBM
